# Functional redundancy of spatially segregated plant V-ATPase isoforms is enabled by trafficking between the TGN/EE and tonoplast

**DOI:** 10.64898/2026.11.28.769861

**Authors:** Upendo Lupanga, Rachel Röhrich, Katinka Bünger, Takehiko Kanazawa, Jana Askani, Marlene Handl, Laurin Oberthür, Fabian Fink, Daniel W. McKay, Sandra Richter, Stefan Hillmer, Melanie Krebs, Takashi Ueda, Karin Schumacher

**Affiliations:** Department of Cell Biology, Centre for Organismal Studies, Heidelberg University, Im Neuenheimer Feld 230, 69120 Heidelberg, Germany; Division of Cellular Dynamics, National Institute for Basic Biology, Okazaki, Aichi 444-8585, Japan; Basic Biology Program, Graduate Institute for Advanced Studies, SOKENDAI, Okazaki, Aichi 444-8585, Japan; Cluster of Excellence GreenRobust, Eberhard Karls University, Tübingen 72076, Germany; Electron Microscopy Core Facility, Heidelberg University, Im Neuenheimer Feld 345, 69120 Heidelberg, Germany; Cluster of Excellence GreenRobust, Heidelberg University, Heidelberg 69047, Germany

**Keywords:** V-ATPase, tonoplast, TGN/EE, targeting, functional redundancy, Arabidopsis, Marchantia, CRISPR

## Abstract

The V-ATPase generates the pH gradients in the endomembrane system that drive cargo sorting, membrane trafficking and ion homeostasis, with subunit a determining its localisation: Arabidopsis VHA-a1 targets it to the trans-Golgi network/early endosome (TGN/EE), whereas VHA-a2 and VHA-a3 target it to the tonoplast. The dedicated TGN/EE isoform arose in seed plants from an ancestral, dual-localized V-ATPase, raising the question of whether it acquired a new biochemical activity or specialized targeting information. Previous genetic evidence showed that tonoplast isoforms compensate for loss of VHA-a1 during vegetative growth, but not in pollen, where *vha-a1* mutants show defective pollen wall formation and pollen tube growth. Here, we reveal a minor VHA-a3 pool at the TGN/EE, providing a spatial explanation for this redundancy. We identify a conserved proline/leucine-rich (PLL) motif that favors tonoplast localisation; disrupting it redistributes a substantial fraction of VHA-a3 to the TGN/EE and enables full rescue of the *vha-a1* phenotype. Disruption of the PLL motif in the single VHA-a isoform of *Marchantia polymorpha*, a lineage without pollen, also fully rescues the reproductive defects. Therefore, the essential role of VHA-a1 in pollen reflects subfunctionalization through differential targeting rather than the acquisition of a new V-ATPase activity, with minor TGN/EE pools of tonoplast isoforms enabling compensation during vegetative growth but not during reproduction.

## Introduction

The gradual acidification of the secretory and endomembrane systems is a conserved feature of eukaryotic cells. Luminal pH decreases progressively from the endoplasmic reticulum (ER) through the Golgi and *trans*-Golgi network/early endosome (TGN/EE) to the vacuole or lysosome, supporting cargo sorting, membrane trafficking, enzymatic activity and ion homeostasis. These gradients are generated by the vacuolar-type H^+^-ATPase (V-ATPase) (Casey *et al*., 2010; Collins and Forgac, 2020). The V-ATPase comprises a cytosolic V_1_ sector (subunits A-H) that hydrolyzes ATP and a membrane-integral V_O_ sector built from subunits a, d and e and a ring of proteolipid c subunits (Sze *et al*., 2002; Khamina *et al*., 2026). ATP hydrolysis in V_1_ drives rotation of the c-ring, and the membrane-embedded C-terminal domain of the approximately 100-kDa subunit a forms two aqueous hemichannels that, with the rotating ring, provide the pathway for proton translocation (Toei *et al*., 2011; Roh *et al*., 2018). Assembly of V_O_ takes place in the ER (Graham *et al*., 1998; Neubert *et al*., 2008) and it is subunit a that determines the final destination of the V-ATPase in the cell (Kawasaki-Nishi *et al*., 2001a; Dettmer *et al*., 2006).

Accordingly, most eukaryotes encode several subunit a isoforms. In yeast, Vph1p-containing complexes localize to the vacuolar membrane and Stv1p-containing complexes to the Golgi/endosomal system (Manolson *et al*., 1994; Kawasaki-Nishi *et al*., 2001c). Stv1p cycles continuously between the Golgi and endosomes, is retrieved by retromer (Finnigan *et al*., 2011) and depends for its localization on a W^83^KY motif that binds the Golgi-enriched phosphoinositide PI(4)P (Banerjee and Kane, 2017). The four mammalian isoforms (a1-a4) occupy distinct endolysosomal compartments and, in specialized cells, the plasma membrane, and their N-terminal domains show isoform-specific phosphoinositide binding (Merkulova *et al*., 2010; Toei *et al*., 2010; Banerjee *et al*., 2020). Diversification can also alter function: Vph1p- and Stv1p-containing complexes differ in ATPase activity, lipid sensitivity and structure near the proton channels (Vasanthakumar *et al*., 2019).

Subunit a isoforms arose independently in different lineages, so their targeting determinants are unrelated: the Vph1p/Stv1p duplication is restricted to budding yeasts, the mammalian isoforms arose within animals, and VHA-a1 emerged in seed plants (Smith *et al*., 2001; Finnigan *et al*., 2011; Lupanga *et al*., 2020). The reconstructed common ancestor of Vph1p and Stv1p replaces both extant isoforms in *S. cerevisiae* (Finnigan *et al*., 2011), suggesting that specialization arose from a multifunctional precursor by subfunctionalization. Within the plant lineage, the liverwort *Marchantia polymorpha* encodes a single VHA-a isoform that is predominantly tonoplast localized but also detectable at the TGN/EE (Lupanga *et al*., 2020). Assuming this dual localization is ancestral, Marchantia VHA-a allows us to test whether the evolution of a dedicated TGN/EE isoform involved neofunctionalization.

The TGN/EE is a highly dynamic organelle that sorts proteins from the endocytic, recycling and secretory pathways(Dettmer *et al*., 2006; Viotti *et al*., 2010). Its acidic pH is maintained by the V-ATPase together with NHX-type cation/H⁺ exchangers, cation-chloride cotransporter (CCC1) and ClC chloride/nitrate-H⁺ antiporters (Fecht-Bartenbach *et al*., 2007; Bassil *et al*., 2011a, 2011b; Luo *et al*., 2015; Scholl *et al*., 2021; McKay *et al*., 2022), and inhibiting the V-ATPase disrupts endocytic and secretory trafficking and impairs cell division and expansion (Dettmer *et al*., 2005, 2006; Strompen *et al*., 2005; Brüx *et al*., 2008). Yet loss of VHA-a1 causes no overt vegetative defects, although *vha-a1* mutants fail to produce viable pollen. Progressively reducing wild type *VHA-a2* and *VHA-a3* alleles in *vha-a1* causes severe growth defects, showing that these predominantly tonoplast localized isoforms compensate during vegetative growth but not during male gametophyte development (Lupanga *et al*., 2020). Because multiple perturbations of Golgi-dependent trafficking failed to prevent delivery of VHA-a3 to the tonoplast, we proposed that its bulk takes a Golgi-independent route (Viotti *et al*., 2013; Lupanga *et al*., 2020). This raised the question of how VHA-a3 compensates for VHA-a1 during vegetative growth despite largely bypassing the TGN/EE.

One possibility is that a small fraction passes through the TGN/EE on its way to the tonoplast and contribute to acidification in transit. Alternatively, VHA-a3 might return to the TGN/EE after reaching the tonoplast, a possibility supported by the recent demonstration of bidirectional trafficking between these compartments (Feng et al., 2025).

Steady-state localization within the endomembrane system is set by the balance between anterograde delivery and retrograde retrieval. Anterograde trafficking to the tonoplast requires adaptor protein (AP) complexes: AP-1 and AP-4 act at the TGN/EE, whereas AP-3 acts at the Golgi stack (Wolfenstetter et al., 2012; Park et al., 2013; Wang et al., 2014, 2017; Fuji et al., 2016; Müdsam et al., 2018). AP-5 is uncharacterized in plants, although mammalian AP-5 has been implicated in retrograde transport from late endosomes (Hirst *et al*., 2018; Wang *et al*., 2023). Retrograde trafficking involves the retromer complex, which recognizes cargo, and sorting nexins, which contribute to carrier formation and allow retrieval from the prevacuolar compartment to the TGN/EE (Heucken and Ivanov, 2018). Both can also act independently, including during retrograde trafficking from the tonoplast (Pourcher *et al*., 2010; Zelazny *et al*., 2013; Feng *et al*., 2025), which offers a plausible route by which VHA-a3 could reach the TGN/EE. Among the known sorting signals, dileucine-containing motifs have been implicated in AP-dependent tonoplast targeting of several *Arabidopsis* membrane proteins (Gasber *et al*., 2011; Larisch *et al*., 2012; Pedrazzini *et al*., 2013; Wang *et al*., 2014; Li *et al*., 2016).

In addition to cargo sorting and retrieval, trafficking along the endosomal-vacuolar pathway requires membrane tethering and fusion. These processes involve the Class C Core Vacuole/Endosome Tethering (CORVET) and Homotypic Fusion and Protein Sorting (HOPS) complexes, which are associated with Rab5- and Rab7-dependent trafficking, respectively (Takemoto *et al*., 2018).

Here, we identify a conserved proline/leucine-rich (PLL) motif that promotes tonoplast localization of Marchantia VHA-a and Arabidopsis VHA-a3. Disrupting it increases the TGN/EE pool of both proteins and enables them to rescue the male gametophyte defect of *vha-a1*. While unmutated VHA-a3 is unaffected by loss of AP-complexes, the TGN/EE localization of the PLL-deficient VHA-a3 variants depends on AP-4 whereas SNX1 promotes their delivery to the tonoplast. The essential role of VHA-a1 in pollen development therefore reflects its specialized targeting rather than a unique biochemical activity, so that the emergence of a dedicated TGN/EE isoform represents subfunctionalization without neofunctionalization. We propose that cycling between tonoplast and TGN/EE allows the predominantly tonoplast localized isoforms to compensate for VHA-a1 during vegetative growth.

## Results

### Low levels of tonoplast V-ATPases maintain TGN/EE acidification during vegetative growth in *vha-a1*

We previously reported that *vha-a1* lacks an obvious vegetative phenotype, but male sterility precluded a detailed analysis because the mutant could only be maintained as a heterozygote carrying the Cas9 transgene (Lupanga *et al*., 2020). As reported for other male sterile mutants, shifting *vha-a1* plants to 17 °C partially restored fertility (Zhu *et al*., 2020). This yielded limited amounts of viable pollen (Supplemental Figure 1A-H) and subsequently resulted in siliques with reduced seed set (Supplemental Figure 1J-R), providing enough seeds for quantitative analysis of vegetative growth.

Three-week-old *vha-a1* rosettes showed a modest reduction in leaf area, whereas maximum diameter and cell sap pH, a proxy for vacuolar pH, were comparable to wild type (Figure 1A-D). In dose-response assays, *vha-a1* hypocotyls (Figure 1E) and roots (Supplemental Figure 2A) showed approximately three- and sixfold lower EC_50_ values, respectively, for the V-ATPase inhibitor Concanamycin A (ConcA) than wild type, whereas the *VHA-a1-GFP vha-a1* complementation line showed wild type-like sensitivity. Because reduced TGN/EE V-ATPase activity restricts hypocotyl cell expansion more strongly than loss of tonoplast activity does, this hypersensitivity is consistent with a limited capacity for TGN/EE acidification in *vha-a1*. Nevertheless, steady-state TGN/EE luminal pH, measured with SYP61-pHusion (Luo et al., 2015), was only mildly elevated relative to wild type (5.87 ± 0.03 vs. 5.78 ± 0.03; Figure 1F). ConcA treatment increased TGN/EE pH in both genotypes, providing functional evidence that V-ATPase-dependent TGN/EE acidification persists in the absence of VHA-a1. Quantitative RT-PCR detected no increase in *VHA-a2* or *VHA-a3* transcript abundance in *vha-a1* relative to wild type, providing no evidence for compensatory transcriptional upregulation under the conditions tested (Supplemental Figure 2C, D).

**Figure 1.**
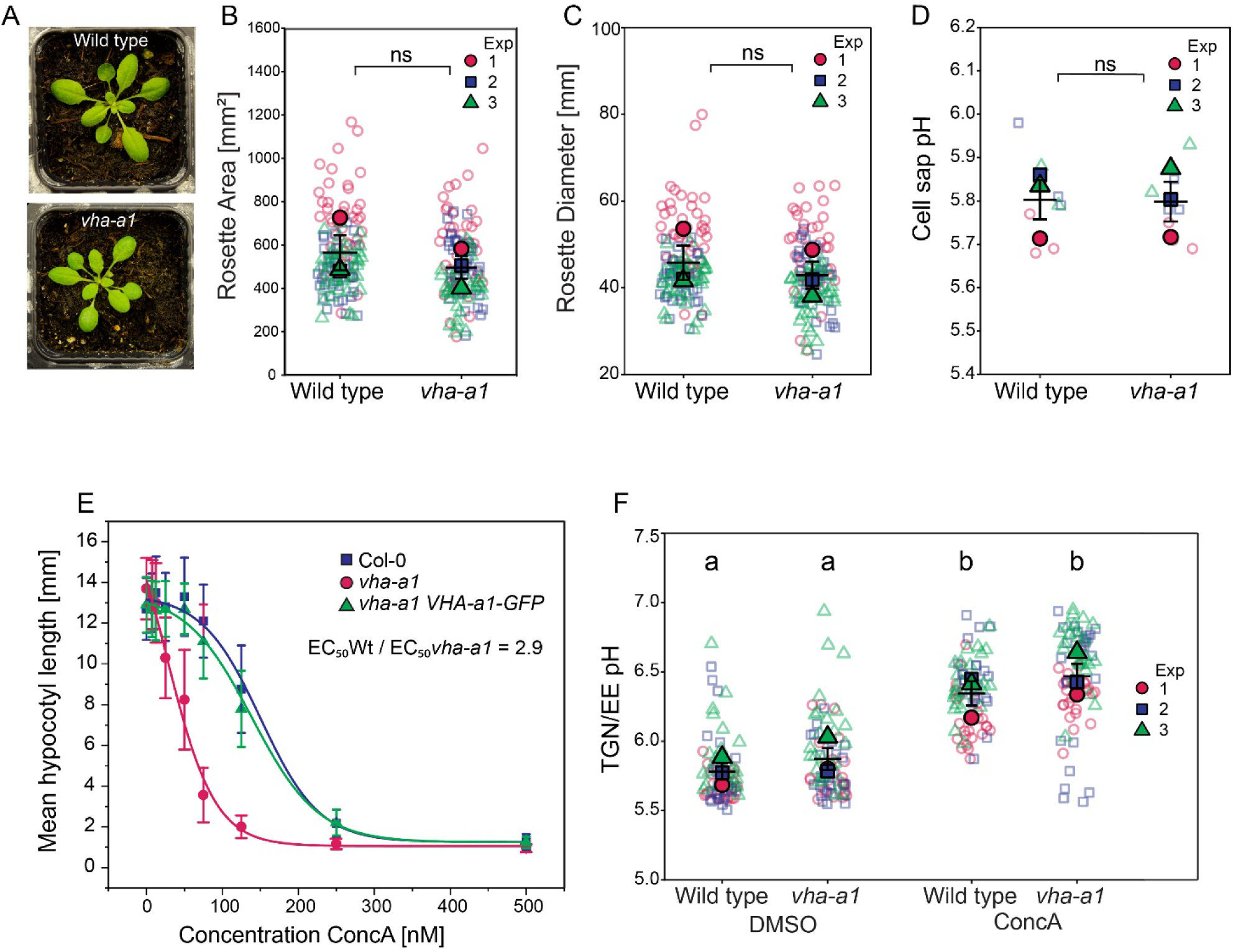
Functional redundancy amongst VHA-a isoforms preserves TGN/EE acidification and vegetative growth in *vha-a1*. **(A-C)** Rosette area and diameter of 3-week-old wild type and *vha-a1* plants grown under long-day conditions. **(D)** Cell sap pH of rosette leaves. **(E)** Dose-dependent inhibition of hypocotyl growth by ConcA in etiolated seedlings of wild type (EC_50_=142.9 nM), *vha-a1* (EC_50_=49.1 nM) and *vha-a1 VHA-a1-GFP* (EC_50_ =135.2 nM). One of three independent experiments with n≥16 is shown. Data show means ± SD and Boltzmann sigmoidal curves were fitted in R using *dr4pl* and *drc*. **(F)** TGN/EE pH in wild type and *vha-a1* root cells expressing SYP61-pHusion following treatment with DMSO or 1 µM ConcA for 2 h. **(B-C, F)** Open symbols indicate individual plants/cells, with colors and shapes denoting independent experiments. Filled symbols indicate experiment means. Black lines show the mean ± SEM of three independent experiments (n=3). **(B-C)** Experiment means were compared by paired two-tailed *t*-tests (n=3); ns, not significant (area, *P* = 0.31; diameter, *P* = 0.18). **(F)** Data were analyzed by two-factor ANOVA, followed by Tukey-adjusted post-hoc tests (n=3). Different letters indicate significant differences (*P* < 0.05).

We previously found no detectable colocalization of VHA-a1 and VHA-a3 at the TGN/EE at steady state (Viotti *et al*., 2013). Consistently, VHA-a3-GFP did not colocalize with FM4-64-labeled TGN/EE structures in wild type or *vha-a1* (Figure 2A). A minor pool of fluorescently labeled VHA-a3 could nevertheless remain below the detection limit of confocal microscopy. We therefore treated roots expressing VHA-a1-mNeonGreen (mNG) or VHA-a3-mNG with Brefeldin A (BFA), which inhibits a subset of ARF guanine-nucleotide exchange factors and aggregates TGN/EE membranes and their cargo in BFA compartments (Nebenführ *et al*., 2002; Geldner *et al*., 2003; Dettmer *et al*., 2006). Whereas no aggregates were observed in DMSO-treated controls (Figure 2B), BFA treatment caused strong accumulation of VHA-a1-mNG in BFA compartments and a weaker but reproducible accumulation of VHA-a3-mNG, with fluorescence significantly above the background measured in the nucleus and vacuolar lumen (Figure 2B, C; Supplemental Figure 3). These observations indicate that, despite its predominant tonoplast localization, the accumulation of VHA-a3 in BFA compartments suggests that a small fraction is also present at the TGN/EE, potentially below the detection limit under normal conditions. This minor pool may contribute to functional compensation during vegetative growth.

**Figure 2.**
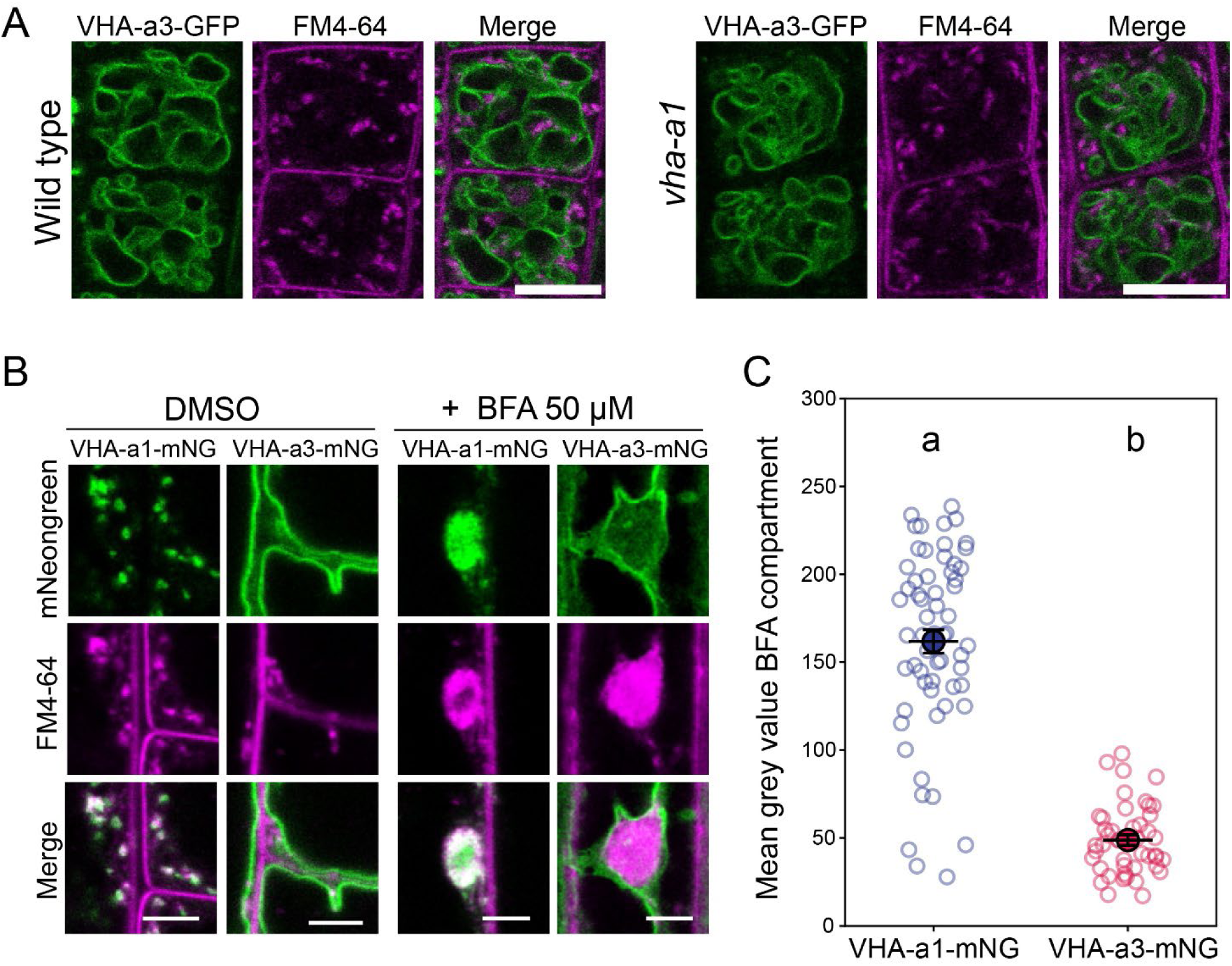
VHA-a3 accumulates in BFA compartments. **(A)** CLSM images of root cells expressing VHA-a3-GFP in wild type and *vha-a1*. FM4-64 was used to co-label TGN/EE structures. Scale bars, 10 µm. **(B)** CLSM images of differentiated root cells expressing VHA-a1-mNeonGreen (VHA-a1-mNG) or VHA-a3-mNeonGreen (VHA-a3-mNG) following treatment with DMSO or 50 µM BFA for 3 h and subsequent staining with 1 µM FM4-64 for 15-20 min. **(C)** Quantification of the mean fluorescence intensity of VHA-a1-mNG and VHA-a3-mNG within BFA compartments in differentiated root cells. Each point represents an individual BFA compartment, and horizontal lines indicate medians. Statistical significance was assessed using a two-sided Mann-Whitney U test (*P* < 0.001). Data were obtained from n ≥ 46 BFA compartments from n ≥ 28 roots. One representative of three independent experiments is shown.

### Loss of VHA-a1 disrupts pollen wall formation at the late tetrad stage

Although a small TGN/EE pool of VHA-a3 appears to compensate for loss of VHA-a1 during vegetative growth, compensation fails during pollen development. In cleared, DAPI-stained anthers, wild type and *vha-a1* were indistinguishable during meiosis and up to the early tetrad stage (Figure 3A-C, G-J). By the late tetrad stage, however, the distinct peripheral autofluorescence of the forming pollen wall, surrounding wild type microspores was largely absent in *vha-a1*, suggesting altered deposition of pollen wall material at the microspore surface (Figure 3D, K). Mutant microspores subsequently degenerated, leaving no intact pollen by the tricellular stage (Figure 3E, F, L, M). Transmission electron microscopy showed apparently normal tapetal cell organization in both genotypes (Figure 3N, Q), but revealed marked differences in the distribution of electron-dense material, likely resembling sporopollenin (Paxson-Sowders *et al*., 2001; Ariizumi and Toriyama, 2007; Quilichini *et al*., 2014b). In wild type, this material formed a regular pattern closely associated with the microspore surface, consistent with the developing exine (Figure 3O, P). In *vha-a1*, by contrast, it accumulated at the tapetum-middle layer interface and as enlarged, irregular deposits within the locule around the microspores (Figure 3Q-S). In addition, the intine appeared markedly reduced or absent in *vha-a1* microspores compared with wild type. These findings support a requirement for VHA-a1 in pollen-wall formation.

**Figure 3.**
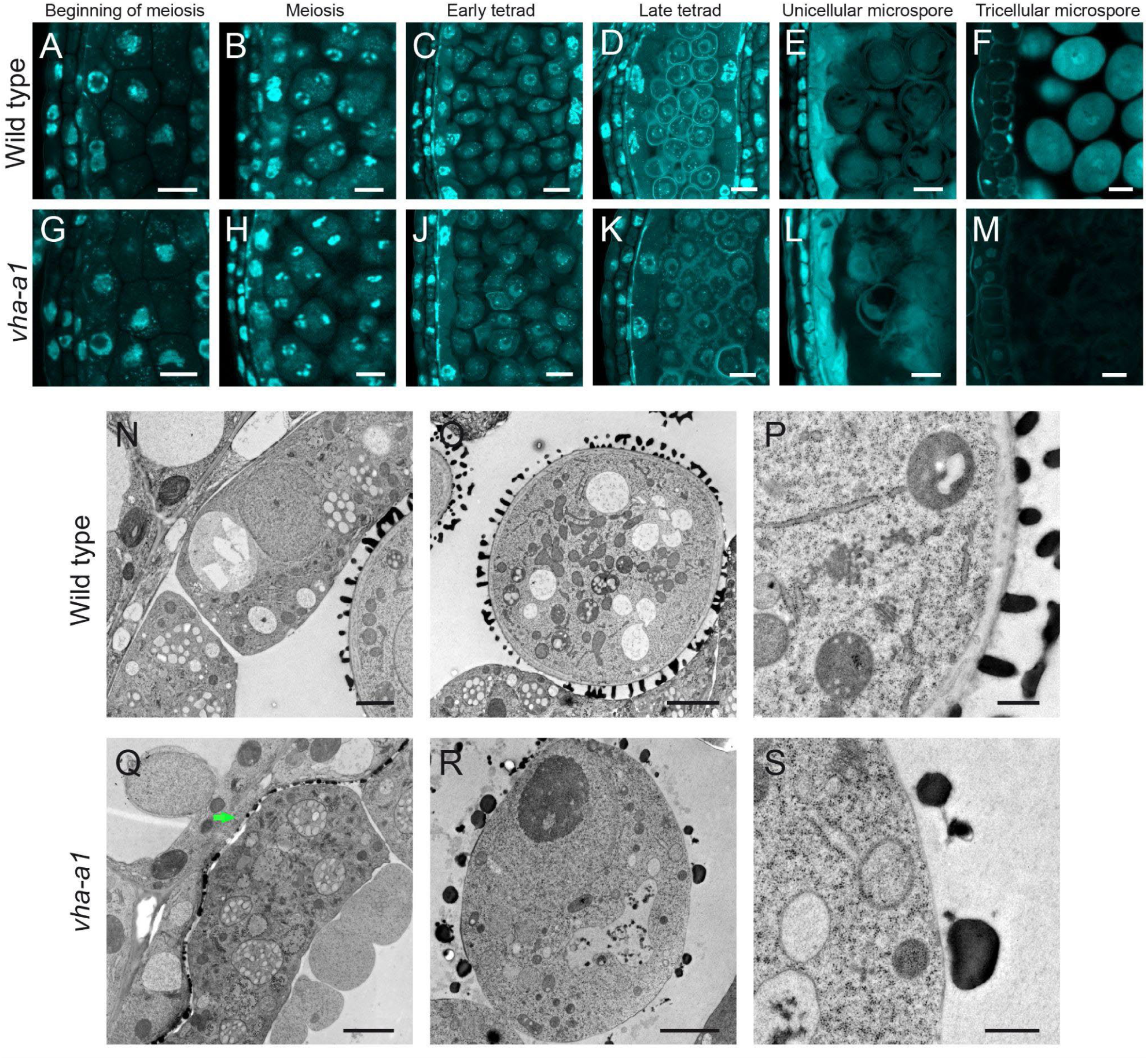
Pollen development and pollen-wall ultrastructure in wild type and *vha-a1*. **(A-M)** CLSM images of cleared, DAPI-stained anthers from wild type **(A-F)** and *vha-a1* **(G-M)** at indicated developmental stages. **(D, K)** At the late tetrad stage, the peripheral fluorescence surrounding wild type microspores was largely undetected in *vha-a1*. **(E, L)** Abnormal microspores were observed in *vha-a1* at the unicellular stage, and no intact pollen was detected at the tricellular stage **(F, M)**. Scale bars, 10 µm. **(N-S)** TEM images of developing anthers. **(N, Q)** Tapetal cell, adjacent anther-wall layers and developing microspores in wild type **(N)** and *vha-a1* **(Q)**. The green arrow in **Q** indicates electron-dense material at the tapetum-middle layer interface. Unicellular microspores in wild type **(O, P)** and *vha-a1* **(R, S)**. Regularly arranged electron-dense structures surround the wild type microspores, whereas enlarged, irregular electron-dense deposits are present within the locule and around the *vha-a1* microspores. **(P, S)** Higher-magnification views of the microspore surfaces shown in O and R. Scale bars, 2 µm **(N, O, Q, R)** and 0.5 µm **(P, S)**.

### VHA-a1 is required for efficient pollen-tube growth through the style

Although tapetal cells in homozygous *vha-a1* anthers appeared morphologically normal (Figure 3N, Q), several observations suggested that impaired tapetal support could contribute to the pollen-development defect. VHA-a1-GFP is prominently expressed in the tapetum (Supplemental Figures 4 and 11), which supplies developing microspores with pollen-wall material (Quilichini *et al*., 2014a, 2014b). Moreover, *vha-a1/+* anthers contained no visibly aborted microspores and produced pollen with normal exine patterning (Figure 4A, B; Supplemental Figure 5), suggesting that heterozygous sporophytic tissues may support mutant microspores. We first examined callose deposition, which can be disrupted by impaired tapetal support during meiosis(Tidy *et al*., 2022). Aniline blue staining revealed no obvious differences in callose-wall appearance or distribution between wild type and homozygous *vha-a1* anthers from meiosis through the early tetrad stage (Supplemental Figure 6). To test more directly whether tapetal expression of VHA-a1 was sufficient to rescue pollen development, we expressed *VHA-a1-pmScarlet-I* under the tapetum-specific *A9* promoter (Paul *et al*., 1992) in homozygous *vha-a1.* Despite confirmed tapetal expression, pollen development was not restored (Supplemental Figure 7B, C), arguing against loss of tapetal VHA-a1 as the cause of the defect.

**Figure 4.**
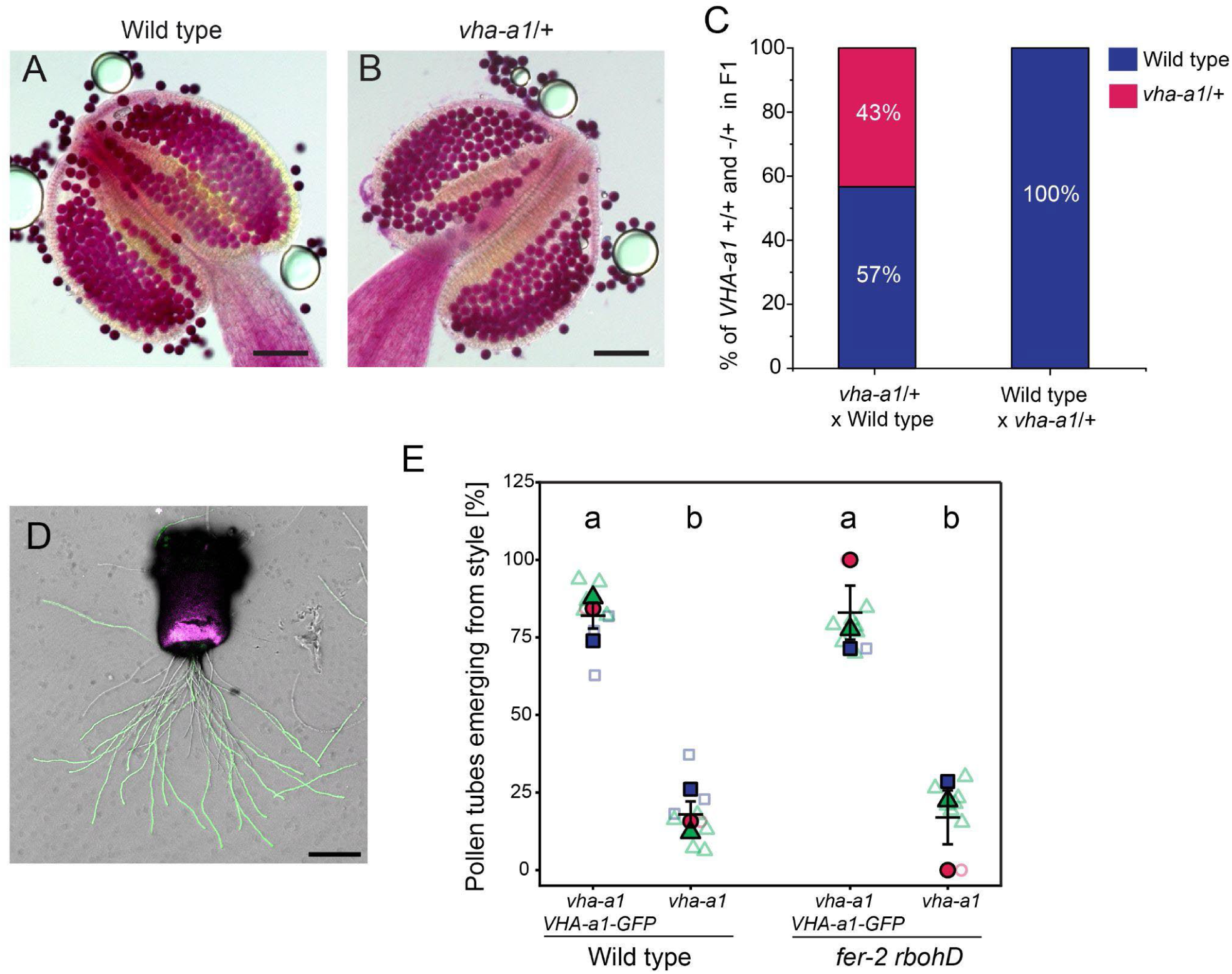
VHA-a1 is required for male transmission and efficient pollen-tube passage through the style. **(A, B)** Alexander-stained anthers from wild type **(A)** and heterozygous *vha-a1/+* plants **(B)**. No visibly aborted pollen grains were observed in *vha-a1/+* anthers. Scale bars, 100 μm. **(C)** Genotype frequencies among F_1_ progeny from reciprocal crosses between wild type and *vha-a1/+* plants. The female parent is listed first. The *vha-a1* allele was transmitted through the female but not the male gametophyte. Percentages indicate the proportion of each progeny genotype. **(D)** Representative image of pollen tubes emerging from an excised wild type style in a semi-*in vivo* assay. Pistils were pollinated with pollen from homozygous *vha-a1* plants segregating for the complementing *VHA-a1:VHA-a1-GFP* transgene. GFP-positive tubes derive from complemented pollen, whereas GFP-negative tubes derive from non-complemented *vha-a1* pollen. Green indicates GFP fluorescence, and magenta indicates autofluorescence. Scale bar, 100 μm. **(E)** Relative proportions of complemented and non-complemented pollen tubes emerging from wild type or *fer-2 rbohD* styles 6 h after pollination. For each sample, the number of tubes in each class was expressed as a percentage of the total number of emerging tubes. Small, open symbols represent individual samples (nine per pistil genotype), and large, filled symbols represent the means of three independent experiments. Colors and shapes distinguish experiments. Black horizontal lines indicate the overall mean, and error bars represent ± SEM calculated from experiment means (*n* = 3). The proportion of non-complemented *vha-a1* tubes did not differ significantly between wild type and *fer-2 rbohD* pistils (two-tailed unpaired Welch’s *t*-test, *P* = 0.9259).

An alternative explanation for the normal appearance of *vha-a1/+* pollen plants is that VHA-a1 produced before meiosis persists in mutant microspores. To assess this possibility, we examined the distribution of VHA-a1-GFP in wild type plants segregating for *VHA-a1: VHA-a1-GFP*. VHA-a1-GFP was detected in all microspores at the late tetrad stage but only in a subset of pollen grains at the tricellular stage (Supplemental Figure 8A, B). This pattern is consistent with carryover of VHA-a1-GFP produced before meiotic segregation and suggests that inherited VHA-a1 could temporarily mask the early pollen-wall defect in *vha-a1* microspores from heterozygous plants. Nevertheless, reciprocal crosses with wild type revealed no detectable transmission of the *vha-a1* allele through the male gametophyte, whereas female transmission was unaffected (Figure 4C). Pollen carrying *vha-a1* is thus functionally impaired despite completing early development. Consistently, *vha-a1/+* plants formed morphologically normal siliques but produced significantly fewer seeds per silique (Supplemental Figure 8C, D). These findings revealed an additional requirement for VHA-a1 during male gametophyte function.

To identify the stage at which mutant pollen function was impaired, we used homozygous *vha-a1* plants segregating for the complementing *VHA-a1: VHA-a1-GFP* transgene. These plants produced GFP-positive, complemented pollen and GFP-negative, non-complemented *vha-a1* pollen, allowing the two populations to be compared within the same genetic background (Supplemental Figure 9A). *In vitro*, no significant differences in germination rate or pollen-tube length were detected among wild type, complemented, and non-complemented pollen (Supplemental Figure 9B-E). In the semi-*in vivo* assay, however, non-complemented *vha-a1* pollen was underrepresented among the tubes emerging from the cut styles, and the emerged tubes were shorter than complemented tubes (Figure 4D, E; Supplemental Figure 9F, G). To test whether reduced tube emergence reflected defective pollen-pistil interactions, we examined pollen adhesion and hydration. Mutant pollen adhered more efficiently than complemented pollen, and no significant difference in hydration was detected between the two populations (Supplemental Figure 10A-D). The reduced recovery of *vha-a1* tubes was therefore not explained by impaired adhesion or hydration under the conditions tested. We next investigated whether altered signaling at the pollen-stigma interface contributed to the defect. On wild type stigmas, pollen coat protein B-class (PCP-B) peptides compete with stigma-derived RALF23 and RALF33 for binding to the ANJEA–FERONIA receptor complex. This competition reduces RBOHD-dependent reactive oxygen species (ROS) production in stigmatic papilla cells, facilitating compatible pollen hydration and germination (Liu *et al*., 2021). To test whether the reduced recovery of *vha-a1* tubes depended on this signaling pathway, we repeated the semi-*in vivo* assay using *fer-2 rbohD* pistils, in which FERONIA-RBOHD-dependent ROS signaling is disrupted. The proportion of non-complemented *vha-a1* tubes emerging from these styles was not increased relative to that observed in wild type pistils (Figure 4D, E). Thus, disrupting this stigma-side pathway did not alleviate the relative disadvantage of *vha-a1* pollen, providing no support for impaired PCP-B-mediated suppression of stigmatic ROS as the explanation for reduced tube recovery.

These observations establish two temporally distinct roles for VHA-a1 during male reproduction: an early requirement during microspore development, when its loss disrupts pollen-wall formation and causes arrest at the late tetrad stage, and a post-pollination requirement for efficient tube growth through the style. Neither defect is fully compensated for by endogenous VHA-a3.

Together, these findings show that completing pollen development does not overcome the requirement for VHA-a1, as mutant pollen germinates and grows normally *in vitro* but remains impaired after pollination. These results support a requirement for VHA-a1 in efficient pollen-tube passage through the style, in addition to its role in pollen-wall formation, and show that endogenous VHA-a3 does not compensate at either stage.

### VHA-a3 is present at the late tetrad stage and predominantly localizes to the vacuolar network in mature pollen

The failure of endogenous VHA-a3 to compensate for VHA-a1 loss during pollen development could reflect its absence when the *vha-a1* phenotype first appears. We therefore examined cleared anthers from plants coexpressing *VHA-a1-GFP* and *VHA-a3-mRFP* under their native promoters, together with the ER marker *UBQ10:SRβ-mTurquoise*. Both isoforms were detected throughout the developmental stages examined, including the late tetrad stage (Supplemental Figure 11). We next examined their subcellular distribution in mature pollen. Whereas VHA-a1-GFP showed the characteristic punctate TGN/EE pattern, VHA-a3-mRFP predominantly labeled a tubular network distinct from the ER (Figure 5A). VHA-a3-pmScarlet-I colocalized with the vacuolar membrane marker VHP1-GFP (Figure 5B), and immunogold TEM using an anti-AVP1/VHP1 antibody identified VHP1 on the membranes of tubular vacuoles (Figure 5C). Thus, VHA-a3 is present when the early *vha-a1* defect arises but occupies a predominantly vacuolar compartment in mature pollen. Its failure to compensate therefore cannot be attributed simply to an absence of expression.

**Figure 5.**
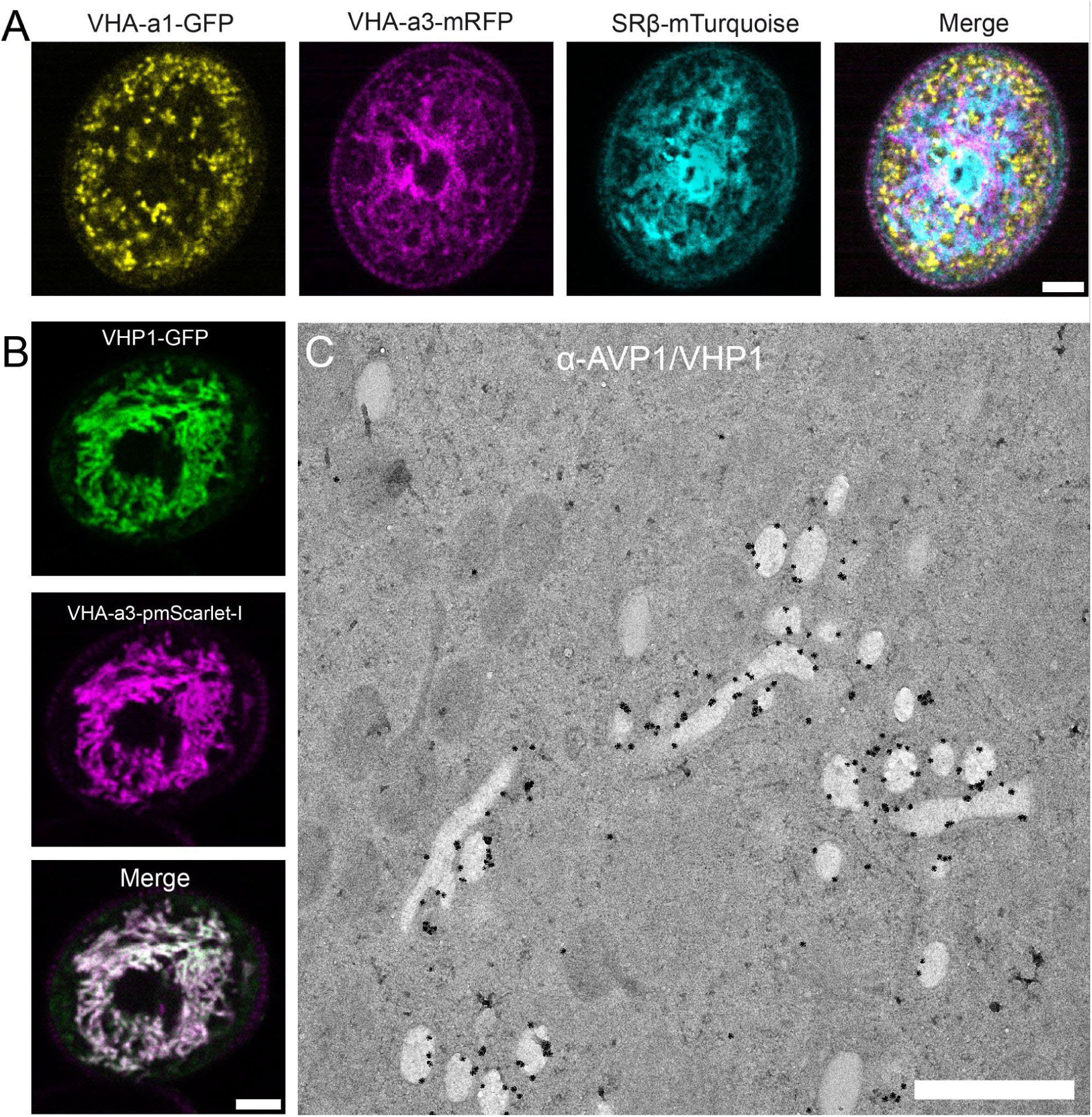
VHA-a3 localizes to the tubular vacuolar network in mature pollen. **(A)** Confocal live imaging of mature pollen expressing *VHA-a1:VHA-a1-GFP*, *VHA-a3:VHA-a3-RFP*, and *UBQ10:SRβ-mTurquoise*. VHA-a1-GFP displays a punctate distribution, whereas VHA-a3-mRFP labels a tubular network that is distinct from the ER. Scale bar, 5 μm. **(B)** In mature pollen, VHA-a3-pmScarlet-I colocalizes with the tonoplast marker VHP1-GFP in a dense tubular vacuolar network. Scale bar, 5 μm. **(C)** Immunogold TEM of mature wild type pollen labeled with anti-AVP1/VHP1 antibodies. Gold particles are associated with the membranes of tubular vacuoles. Scale bar, 1 μm.

### Can re-routing of VHA-a3 to the TGN/EE rescue the *vha-a1* pollen phenotype?

An essential function during male gametophyte development would explain why VHA-a1 genes are present in all seed plants. Given the evolutionary distance involved, VHA-a1 could have acquired a novel function as well as a distinct localization; if so, re-routing a tonoplast isoform to the TGN/EE would not restore it. Aligning VHA-a1 and VHA-a3 sequences from seed plants with VHA-a sequences from non-seed plants revealed a conserved proline/leucine-rich (“PLL”) motif and an upstream double phenylalanine (“FF”) motif, both conserved in the VHA-a3 clade and in non-seed plants but absent from VHA-a1 (Supplemental Figure 12). Using the single Marchantia isoform as a representative of the ancestral state, we found that deletion or substitution of the conserved proline (P166Δ or P166A) caused a pronounced, though incomplete, redistribution of MpVHA-a from the tonoplast to the TGN/EE, where it colocalized with VHA-a1-GFP (Figure 6; Supplemental Figure 13A). Progressive disruption of the PLL motif in VHA-a3 gave a similar but distinct pattern: ALL had no detectable effect, whereas AAL and AAA caused substantial but incomplete redistribution (Figure 6D; Supplemental Figure 14A-D). Coexpression of VHA-a3-AAA also altered the distribution of VHA-a1 itself, producing ring-like structures absent when VHA-a1 was expressed alone (Supplemental Figure 15). Disrupting the FF motif (F148L), alone or with AAA, did not eliminate the remaining tonoplast signal (Supplemental Figure 14E, F).

**Figure 6.**
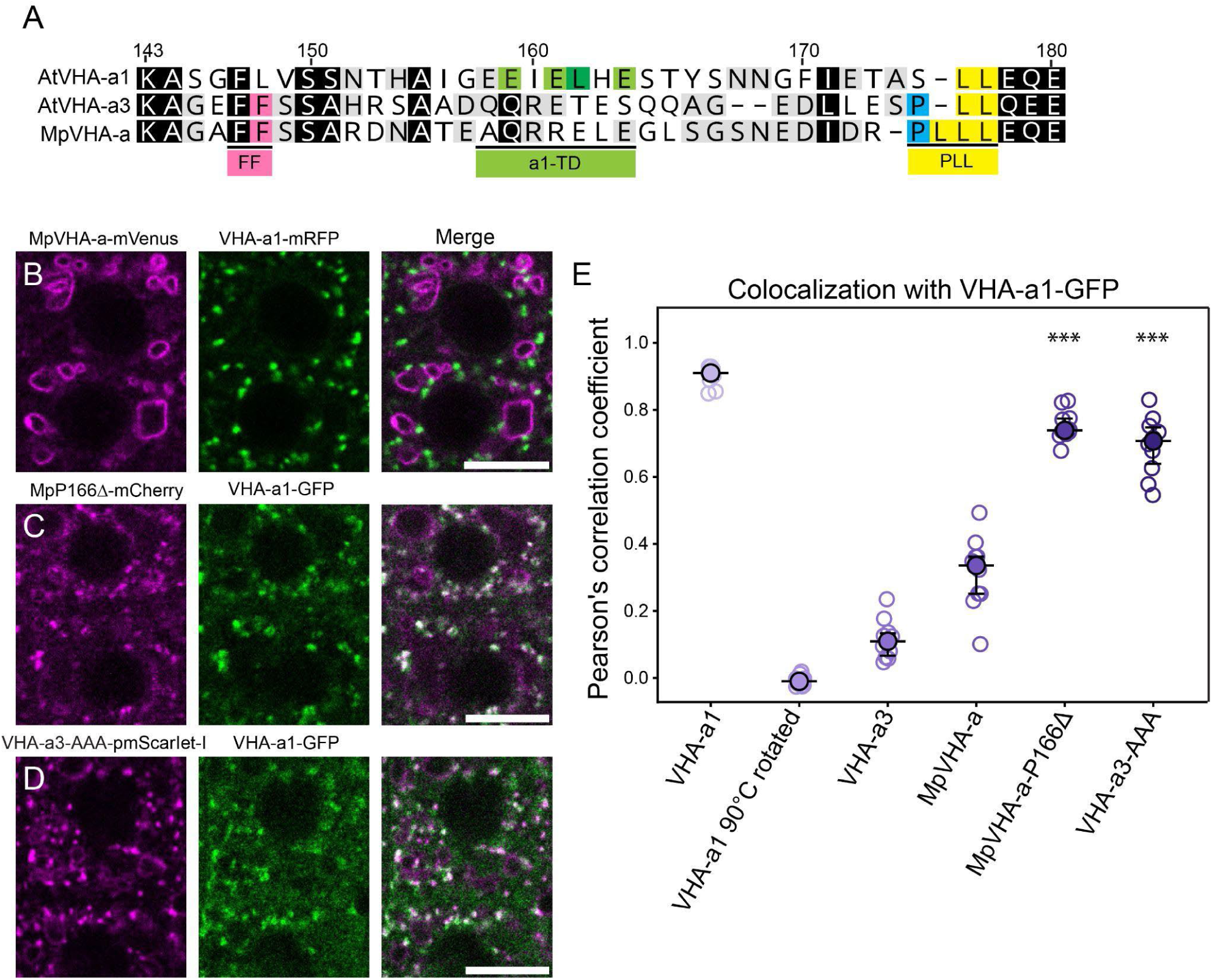
Mutation of the PLL motif reroutes VHA-a3 and MpVHA-a to the TGN/EE. **(A)** An alignment of VHA-a1, VHA-a3 and MpVHA-a. The PLL motif is present in VHA-a3 and MpVHA-a sequences. MpVHA-a has an extra Leucine. Site-directed mutagenesis was used to exchange or introduce codons. Conserved residues of the a1-TD are highlighted in green, the PLL motif is marked in blue and yellow and the FF motif in pink. Multiple sequence alignment was carried out using Clustal Omega (Madeira *et al*., 2022).The sequence numbers are in reference to the VHA-a3 sequence. **(B and C)** Root tips of 6 days old A. thaliana wild type seedlings were analyzed by CLSM. Mutation of a single proline residue leads to partial colocalization of MpVHA-a P166Δ-mCherry with VHA-a1-GFP at the TGN/EE. **(D)** Unlike in Marchantia, the proline in combination with the leucines in VHA-a3 need to be mutated to cause a partial redistribution to the TGN/EE. Scale bars = 15 µm. **(E)** Colocalization analysis with VHA-a1-GFP was performed. Colocalization was quantified using Pearson’s correlation coefficients. Individual measurements are shown as hollow symbols, with filled symbols and horizontal black lines indicating the median. Statistical significance was determined using two-sided Mann–Whitney U tests with Holm correction for two predefined pairwise comparisons: VHA-a3-mRFP versus VHA-a3-AAA-pmScarlet-I and MpVHA-a-mVenus versus MpVHA-a P166Δ-mCherry. Asterisks above the mutant constructs indicate significant differences relative to their respective wild type constructs. *n* = 10 images per construct; ***p < 0.001.

Disruption of the PLL motif therefore promotes TGN/EE accumulation without abolishing tonoplast localization, indicating that VHA-a1 carries additional determinants of its exclusive TGN/EE localisation. Consistently, introducing the conserved proline into VHA-a1 (S174P) left the protein exclusively at the TGN/EE (Supplemental Figure 14G-K). The angiosperm TGN/EE isoform thus appears to have evolved through mutations weakening ancestral PLL-dependent tonoplast targeting, together with determinants that promote TGN/EE localization.

We next asked whether the PLL motif acts similarly during pollen development, using the same lines. In contrast to root cells, MpVHA-a already colocalized substantially with VHA-a1 in pollen, and disrupting the conserved proline did not increase this further (Figure 7A, B; Supplemental Figure 16), suggesting that the contribution of the conserved proline to MpVHA-a localization differs between vegetative tissues and pollen. Mutation of the PLL motif in VHA-a3, by contrast, caused the same redistribution towards the TGN/EE as in roots (Figure 7C, D; Supplemental Figure 16).

**Figure 7.**
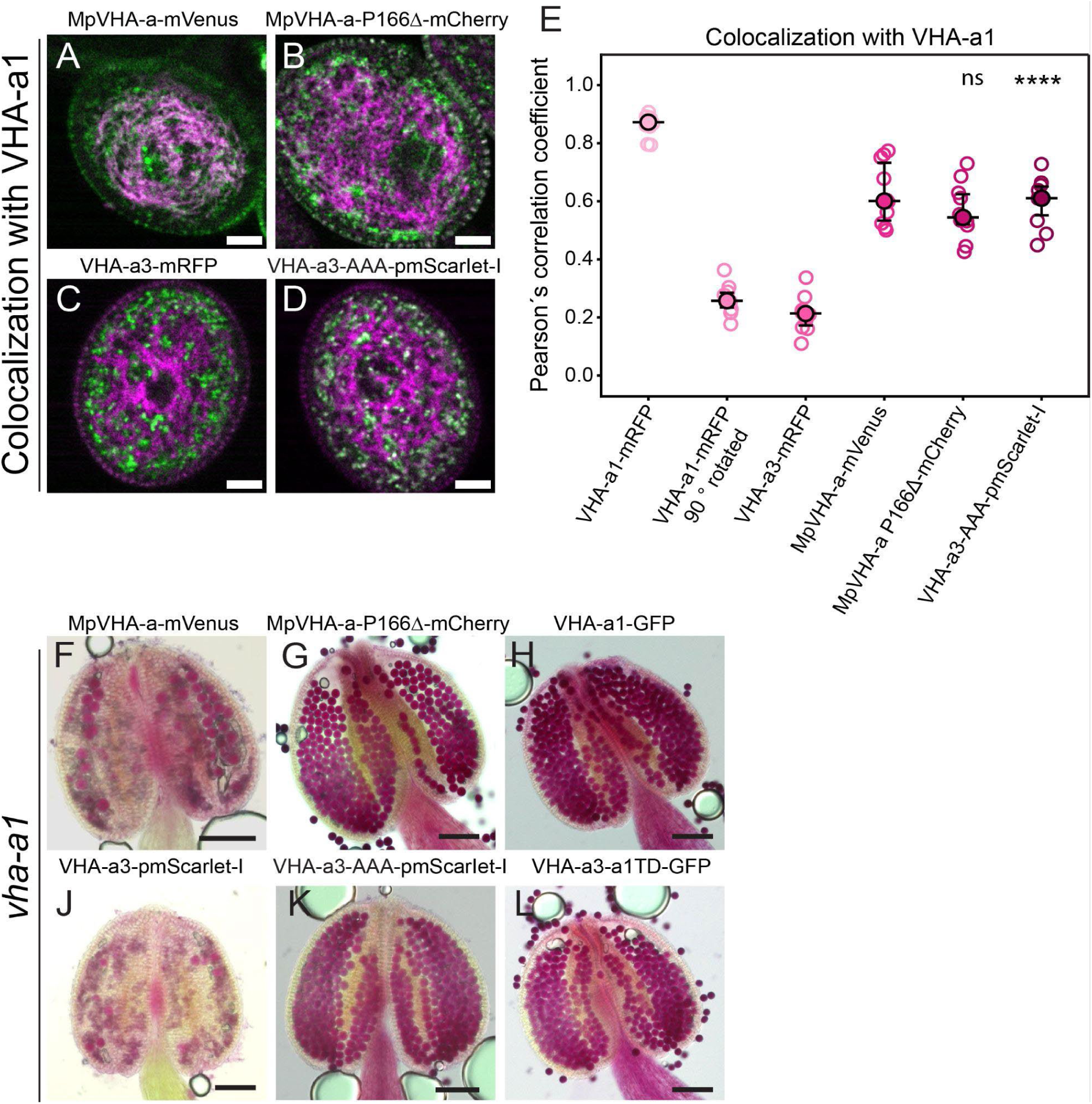
Partial redirection of MpVHA-a and VHA-a3 to the TGN/EE fully rescues the early *vha-a1* defect. Pollen grains from stage13-14 (Smyth et al 1990) flowers were harvested and analyzed by CLSM. **(A and B)** MpVHA-a-mVenus has a higher degree of colocalization with VHA-a1-mRFP. Mutation of the proline in PLL, MpVHA-a P166Δ-mCherry does not enhance colocalization with VHA-a1-GFP at the TGN/EE. **(C and D)** VHA-a3-mRFP has a low degree of colocalization with VHA-a1-GFP. Mutation of the proline and leucines in VHA-a3 causes a partial mislocalization to the TGN/EE and increased colocalization with VHA-a1-GFP. Scale bars = 15 µm. **(E)** Colocalization was quantified using Pearson’s correlation coefficients. Individual measurements are shown as hollow circles, filled circles and horizontal black lines indicate the median, and vertical whiskers represent the interquartile range (25th–75th percentiles). Statistical significance was assessed using two-sided Mann–Whitney U tests with Holm correction for the two predefined comparisons: MpVHA-a-mVenus versus MpVHA-a-P166Δ-mCherry and VHA-a3-mRFP versus VHA-a3-AAA-pmScarlet-I. n = 10 ratios calculated from 10 images. ****p < 0.0001, ns (not significant). Anthers from stage 12 flowers were harvested and stained with Alexander stain. (**F)** Most of the microspores in *vha-a1 MpVHA-a-mVenus* are not viable **(G**) MpVHA-a P166Δ-mCherry restores pollen viability to wild type levels. (**H**) vha-a1 VHA-a-GFP anthers have viable microspores. **(J**) *vha-a1 VHA-a3-pmscarlet-I* anthers have very few viable microspores. **(K, L**) VHA-a3-AAA-pmscarlet and VHA-a3-a1-TD-GFP fully rescue male gametophyte development of *vha-a1*. Scale bars = 100 µm.

To address neofunctionalization, we tested whether PLL-deficient variants rescue the *vha-a1* pollen phenotype, crossing *vha-a1* with lines expressing PLL-deficient MpVHA-a variants, VHA-a3-a1TD-GFP, which is partially redirected to the TGN/EE by the a1-TD (Lupanga *et al*., 2020), or VHA-a3-AAL and VHA-a3-AAA. All completely rescued the early pollen defect, restoring viable pollen to wild type levels (Figure 7G, K, L), whereas wild type MpVHA-a, VHA-a3 and VHA-a3-ALL rescued only partially (Figure 7F, J; Supplemental Figure 17A-C). Silique development showed the same pattern: the rescuing variants restored silique length to near wild type levels, whereas wild type MpVHA-a, VHA-a3-ALL and VHA-a3 did not (Supplemental Figure 17D).

Deleting the conserved proline (ΔP166) also redistributed MpVHA-a to the TGN/EE in Marchantia thallus cells (Figure 8A, B; Supplemental Figure 18). To test whether this affects its function, we attempted CRISPR/Cas9 knockouts of *MpVHA-a*: none could be recovered without a complementing construct, whereas the endogenous gene could be disrupted in lines expressing wild type MpVHA-a or MpVHA-a-P166Δ (Figure 8C), indicating that MpVHA-a is essential. Collectively, these findings demonstrate that partial redirection of MpVHA-a or VHA-a3 to the TGN/EE, whether by PLL disruption or a1-TD introduction, is sufficient to rescue *vha-a1*, and MpVHA-a-P166Δ still complements loss of endogenous MpVHA-a. The evolution of a dedicated TGN/EE isoform has therefore not produced a novel function required during male gametophyte development.

**Figure 8.**
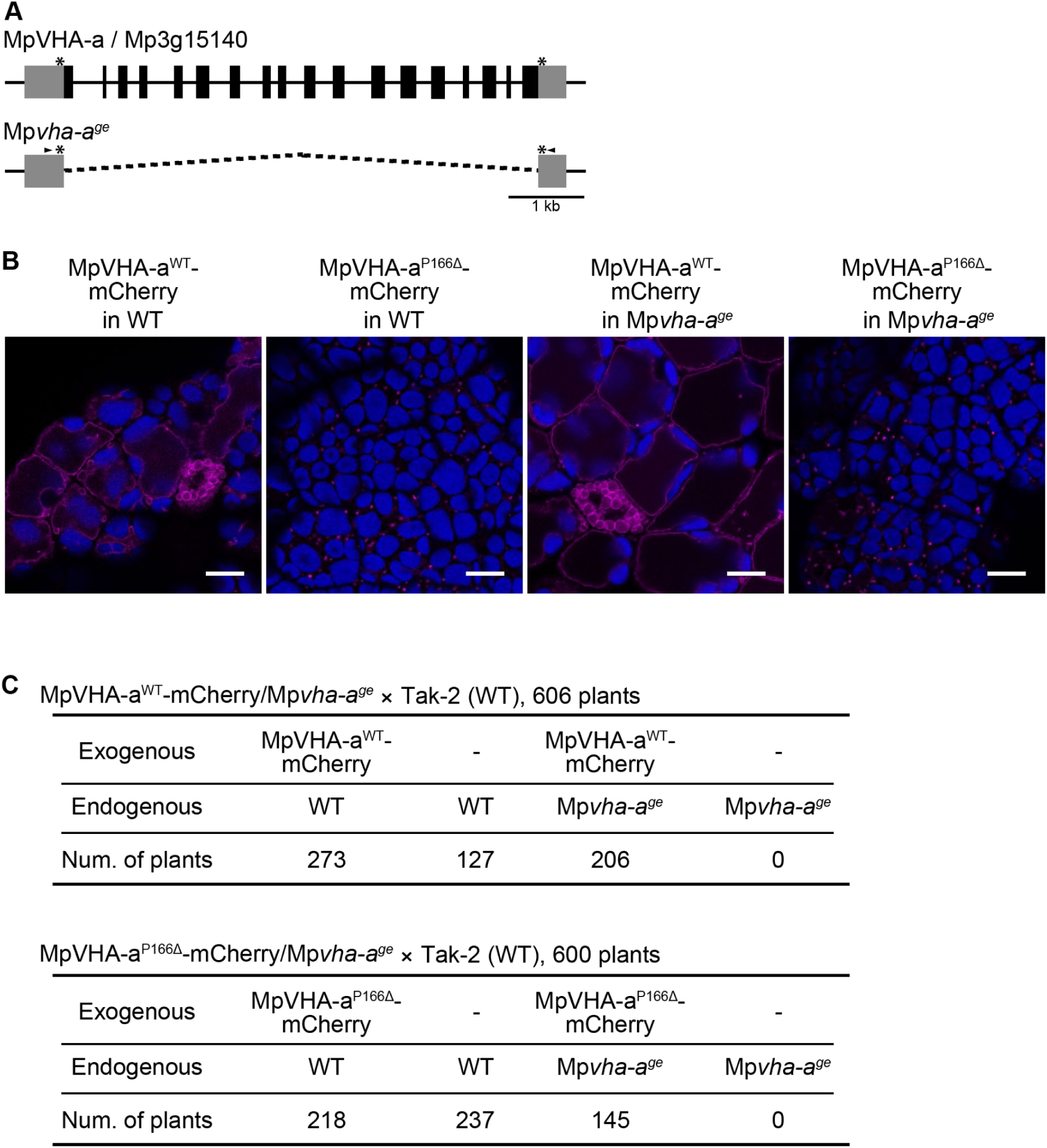
MpVHA-a is essential in Marchantia. (**A**) Schematic representation of the Mp*VHA-a* gene structure and mutations generated in this study. Boxes and asterisks indicate the UTRs (gray), coding sequences (black), and gRNA sites. Note that CRISPR/Cas9 cassette were introduced to plants expressing exogenous MpVHA-a-mCherry. (**B**) Single confocal images of *M*. *polymorpha* thalli of MpVHA-a^WT^-mCherry and MpVHA-a^P166Δ^-mCherry in wild type (WT) and MpVHA-a*^ge^*. Magenta and blue pseudo-colors indicate fluorescence from mCherry and chlorophyll, respectively. Scale bars = 10 μm. (**C**) Segregation in the F1 progeny obtained by crossing wild type and mutant plants.

### Catalytically inactive VHA-a isoforms are retained in the ER by their wild type counterparts

We previously proposed that VHA-a1 and VHA-a3 compete for COPII-mediated ER export (Lupanga *et al*., 2020). To test this, we replaced the arginine essential for proton translocation (Kawasaki-Nishi *et al*., 2001b) in VHA-a1 (R730) and VHA-a3 (R729) with asparagine; if the isoforms competed, each mutant should stay in the ER as long as the other wild type isoform is present. Both were retained in wild type plants (Lupanga *et al*., 2020); Figure 9D). Contrary to the prediction, VHA-a1-R730N left the ER in *vha-a1* (Figure 9E) and VHA-a3-R729N left the ER in *vha-a2 vha-a3* (Lupanga *et al*., 2020), even though the other wild type isoform was present in each case. ER retention therefore depends on each mutant’s own wild type isoform, arguing against competition for a shared export route and indicating that ER exit is executed separately. Notably, while VHA-a3-R729N reached its normal destination, VHA-a1-R730N was found at the tonoplast rather than the TGN/EE (Figure 9E), suggesting that retrieval to the TGN/EE requires V-ATPase activity.

**Figure 9.**
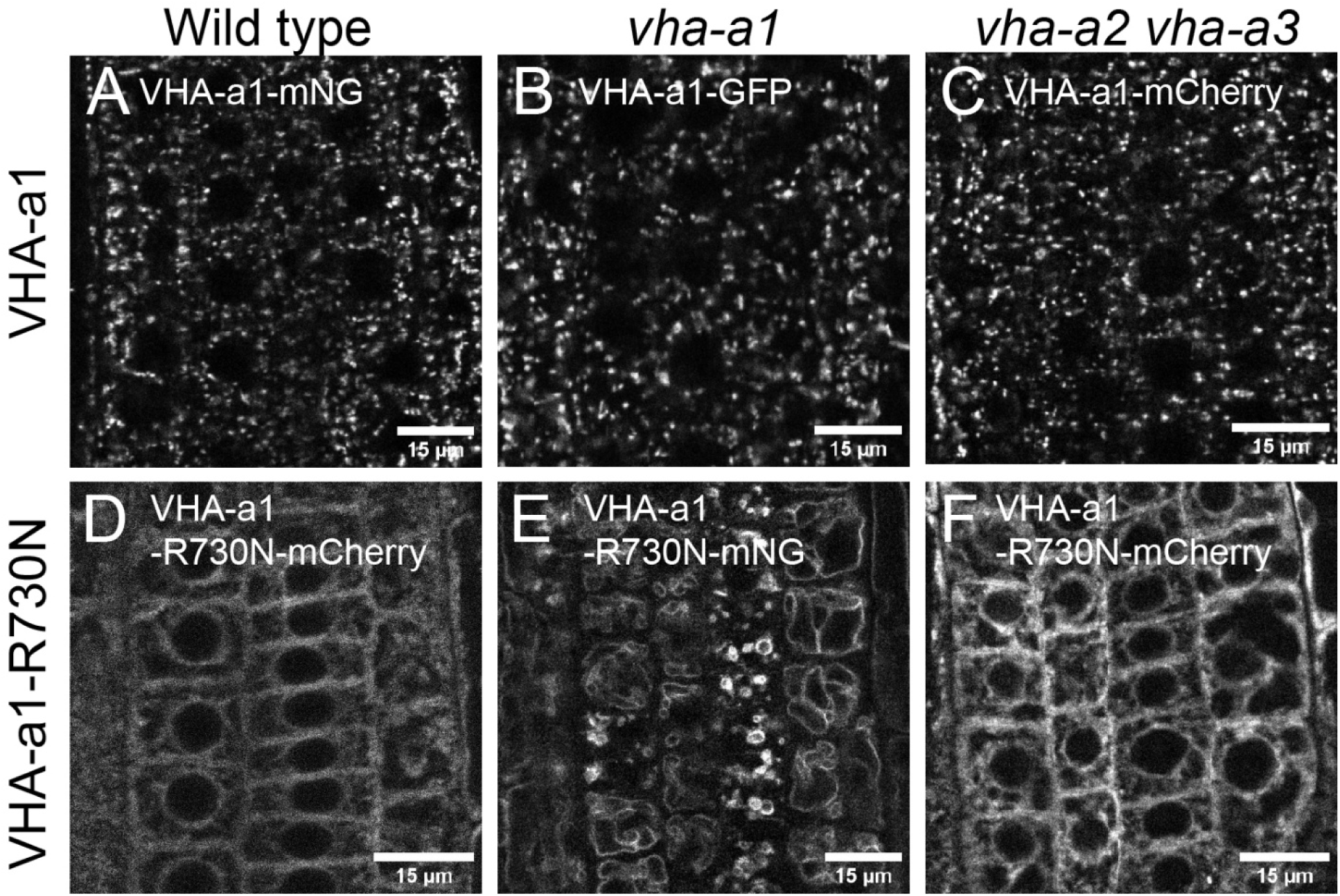
ER retention of VHA-a1-R730N depends on the presence of wild type VHA-a1. VHA-a1-XFP and VHA-a1-R730N-XFP were expressed in wild type, *vha-a1* and *vha-a2 vha-a3*. (**A-C**) VHA-a1 localizes to the TGN/EE in all three genotypes. (**D, F**) VHA-a1-R730N-mcherry is retained at the ER in wild type and in *vha-a2 vha-a3*. (**E**) VHA-a1-R730N-mNG exits the ER and localizes at the tonoplast in *vha-a1*.

### VHA-a3-AAA and VHA-a3 have distinct trafficking requirements

Mutation of the PLL motif causes substantial accumulation of VHA-a3-AAA at the TGN/EE. This raises the question of whether the accumulation results from impaired anterograde trafficking, increased retrograde delivery, or altered retention at the TGN/EE.

It has been shown previously that expression of dominant-negative ARA7 (ARA7-DN; (Sohn *et al*., 2003) causes VHA-a3 to accumulate at the TGN/EE (Feng *et al*., 2017); Supplemental Figure 19). We therefore tested whether the tethering complexes HOPS and CORVET (Takemoto *et al*., 2018) are involved in trafficking of VHA-a3 to the tonoplast. While VHA-a3 localization remained unaffected upon inducible knockdown of the HOPS subunit VPS39, inducible knockdown of the CORVET subunit VPS8 caused accumulation of VHA-a3 in the TGN/EE (Figure 10A).

**Figure 10.**
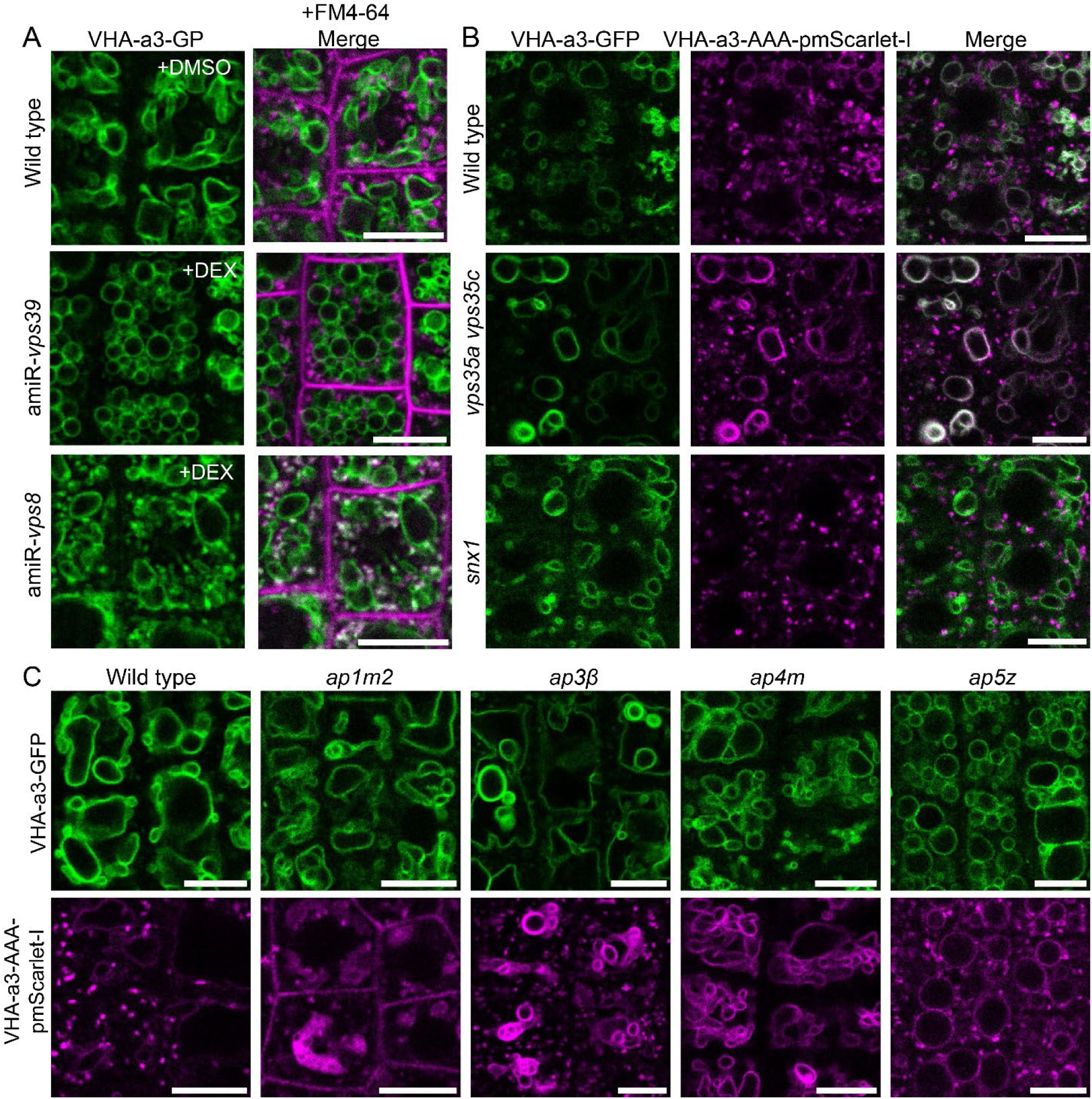
VHA-a3 and VHA-a3-AAA exhibit distinct trafficking requirements. **(A)** VHA-a3-GFP localizes to the TGN/EE and the tonoplast in the Dex-induced CORVET-specific knockdown but not in the HOPS specific knockdown. Seedlings were treated with 30 μM Dex for 72 hr and stained prior to imaging with FM4-64 to label the TGN/EE. **(B)** VHA-a3-GFP and VHA-a3-AAA-pmScarlet-I were co-expressed in Arabidopsis wild type, *vps35a vps35c and snx1* roots. VHA-a3-GFP localization is unaffected in *vps35a vps35c* and *snx1.* VHA-a3-AAA-pmScarlet-I localization at the tonoplast is diminished in *snx-1*. (**C)** VHA-a3-GFP and VHA-a3-AAA-pmScarlet-I expressed in Arabidopsis wild type, *ap1m2, ap3ß, ap4m and ap5z* roots. VHA-a3-GFP is not mislocalized in any of the AP mutants. VHA-a3-AAA-pmScarlet-I is recognized by AP-1 and AP-4 complexes and is mislocalized to the plasma membrane in ap1m2 mutant and localized to the tonoplast only in ap4m. Scale bars = 10µm.

**Figure 11.**
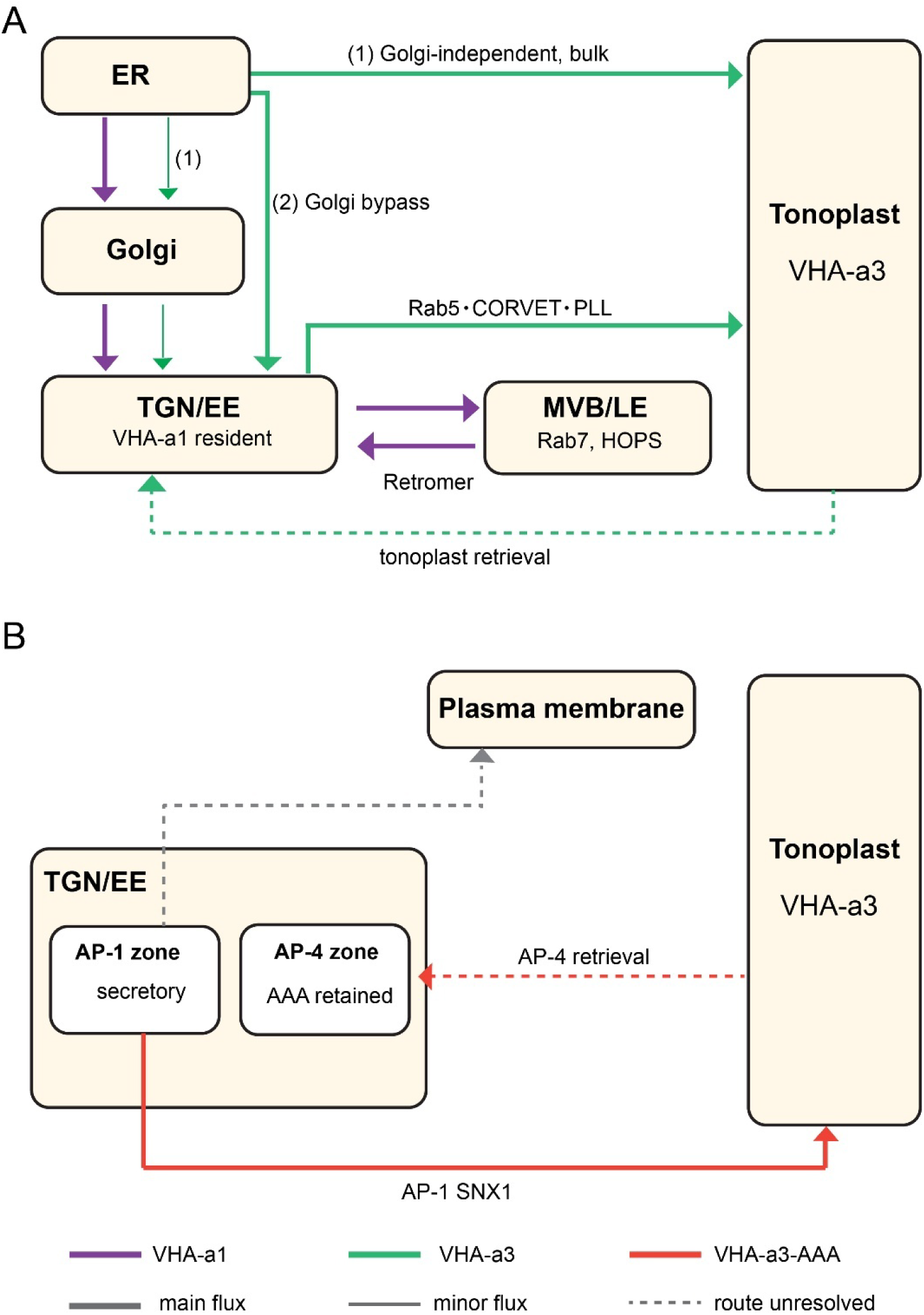
Proposed models of VHA-a isoform trafficking. **(A)** VHA-a1 reaches the TGN/EE via the Golgi and is retrieved from late endosomes by retromer. Two routes could bring VHA-a3 to the TGN/EE. In the dual-route model (1), most VHA-a3 travels from the ER directly to the tonoplast and a minor fraction reaches the TGN/EE via the Golgi. In the Golgi-bypass model (2), all VHA-a3 enters the TGN/EE without passing through the Golgi stacks. In both models, VHA-a3 leaves the TGN/EE in a Rab5-, CORVET- and PLL-dependent manner that bypasses MVBs and HOPS. Retrieval from the tonoplast (Feng et al., 2025) may contribute to the TGN/EE pool. **(B)** VHA-a3-AAA is retained in an AP-4-dependent pool in the vacuolar subdomain of the TGN/EE and is delivered to the tonoplast with the help of AP-1 and SNX1. Without AP-1 it is partially missorted to the plasma membrane. Whether AP-4 retains VHA-a3-AAA at the TGN/EE or retrieves it from the tonoplast is unresolved. Dashed arrows indicate unresolved routes.

These findings support a role for Rab5/CORVET-associated endosomal trafficking in VHA-a3 delivery to the tonoplast. Since CORVET mediates membrane tethering and fusion rather than cargo selection, we next investigated whether endosomal cargo-sorting machinery contributes to the trafficking of VHA-a3 and VHA-a3-AAA.

We first assessed the retromer core complex and sorting nexins (SNXs). We used available T-DNA lines and CRISPR/iCas9-generated knockout lines in which iCas9 was expressed under the control of the RPS5A promoter (Grützner et al., 2021; Supplemental Table 3; Supplemental Figure 20) in plants expressing VHA-a3-GFP, VHA-a3-AAA-pmScarlet-I or VHA-a1-pmScarlet-I. In *vps35a vps35c*, VHA-a1 was mislocalized to the tonoplast, consistent with (Feng *et al*., 2025), whereas the localization of both VHA-a3 and VHA-a3-AAA was unaffected. In contrast, the tonoplast localization of VHA-a3-AAA was reduced in *snx1* and *snx2a snx2b*, while wild type VHA-a3 was unaffected (Figure 10B; Supplemental Figures 21 and 22).

We next tested whether the PLL motif mediates sorting through AP complexes, which recognize cargo-sorting signals and promote vesicle formation. We analyzed mutants lacking AP-1 (Park et al., 2013), AP-3 (Feraru et al., 2010), AP-4 (Fuji et al., 2016), or AP-5 (Wang et al., 2023). If the PLL motif promoted anterograde trafficking through an AP complex, loss of the corresponding complex should cause wild type VHA-a3 to accumulate at the TGN/EE and phenocopy the AAA mutation. However, VHA-a3 localization was unchanged in all AP mutants (Figure 10C; Supplemental Figures 23 and 24). In contrast, VHA-a3-AAA localized exclusively to the tonoplast in *ap4m* and was partially mislocalized to the plasma membrane in *ap1m2* (Figure 10C).

Thus, our results do not support a simple model in which the PLL motif directs VHA-a3 trafficking through the tested retromer, SNX, or AP machinery. Instead, mutation of the PLL motif alters VHA-a3 trafficking and reveals dependencies on SNX1/SNX2, AP-4 and AP-1 that are not apparent for wild-type VHA-a3.

## Discussion

This study explains how V-ATPase isoforms that are strictly segregated at steady state can still substitute for each other and identifies the trafficking basis of their specialization. Three findings are new. First, VHA-a1 is largely dispensable for vegetative growth and TGN/EE acidification but is required at two distinct steps of male reproduction. Second, we identify, to our knowledge, the first sequence determinant that biases a plant V-ATPase towards the tonoplast; weakening this PLL motif in VHA-a3 or deleting a single proline in the sole isoform of Marchantia restores the reproductive functions of *vha-a1*. Third, export of wild type VHA-a3 from the TGN/EE towards the tonoplast requires the Rab5 effector CORVET but not HOPS. In contrast, the TGN/EE pool of VHA-a3-AAA depends on AP-4, whereas AP-1 and SNX1 favor its delivery to the tonoplast. These trafficking requirements differ from those underlying the retromer-dependent retrieval of VHA-a1. The seed-plant TGN/EE isoform is therefore specialized in its targeting, not in its biochemical activity.

### How does a tonoplast isoform compensate at the TGN/EE?

VHA-a1 and VHA-a3 appear strictly segregated at steady state, yet the tonoplast isoforms sustain TGN/EE acidification in *vha-a1* and compensation strictly requires them (Lupanga *et al*., 2020). Because the antiporters that shape TGN/EE ion composition cannot generate a proton gradient on their own, VHA-a2/VHA-a3-containing complexes must act at the TGN/EE itself. Two models can explain how they get there.

In a retrograde cycling model, VHA-a3 reaches the tonoplast by its Golgi-independent route and a small fraction returns to the TGN/EE, as supported by the demonstration of tonoplast-to-TGN/EE transport (Feng *et al*., 2025). The behavior of VHA-a1 is not evidence for cycling: it accumulates at the tonoplast when retromer is impaired, showing that its TGN/EE residence depends on retromer-mediated retrieval during maturation or from late endosomes, not that it returns from the tonoplast. Whether AP-4 participates in this route is unknown.

Retrograde transport from the tonoplast need not serve recycling alone, and how tonoplast proteins are turned over in plants is largely unknown (Ivanov and Robinson, 2018). In yeast, vacuolar membrane proteins can be internalized by ESCRTs acting directly on the vacuolar membrane (Zhu *et al*., 2017), but can also leave it by retrograde transport to endosomes (Suzuki and Emr, 2018) and thereby reach multivesicular bodies for degradation. The minor TGN/EE pool of VHA-a3 could therefore be a turnover intermediate that still acidifies the compartment in transit. This predicts that VHA-a3 passing through the TGN/EE is delivered to the vacuolar lumen rather than back to the tonoplast, and that the PLL motif governs the stability of VHA-a3 at the tonoplast rather than its delivery.

In a biosynthetic transit model, a minor fraction of newly synthesised VHA-a3 leaves the ER by a conventional, Golgi-dependent route and passes through the TGN/EE on its way to the vacuole. Several observations do not discriminate between the models: BFA traps TGN/EE membranes whether proteins arrive from the ER or the tonoplast, and PLL disruption could slow anterograde exit rather than enhance retrieval. Their predictions differ, however: transit predicts that the TGN/EE pool depends on ongoing protein synthesis, whereas cycling predicts that it is fed by protein that has already reached the tonoplast. ConcA acts on all compartments and cannot locate the residual pumps, but TGN/EE pH in *vha-a1* still responds to it, and redirecting VHA-a3 to the TGN/EE suffices for rescue.

We therefore favor a model in which a small VHA-a3 pool reaches the TGN/EE, without establishing how it arrives. Notably, loss of VHA-a1 increased neither this pool nor *VHA-a2* and *VHA-a3* transcripts, so compensation relies on a pre-existing pool rather than on feedback sensing TGN/EE dysfunction.

### Which route does VHA-a3 take to the tonoplast?

Depletion of the CORVET-specific subunit VPS8, but not of the HOPS-specific subunit VPS39, caused VHA-a3 to accumulate at the TGN/EE (Figure 10A), as does expression of ARA7-DN ((Feng et al., 2017; Supplemental Figure 19). In Arabidopsis, CORVET acts with canonical Rab5 and the R-SNARE VAMP727 in a vacuolar trafficking route that operates in parallel to, rather than upstream of, the Rab7- and HOPS-dependent route (Ebine *et al*., 2014; Takemoto *et al*., 2018). VHA-a3 is therefore a cargo of this Rab5- and CORVET-dependent but Rab7-independent route (Feng *et al*., 2017). Trafficking of wild type VHA-a3 thus depends on CORVET but appears independent of the adaptor, retromer and SNX components tested here. Because disruption of the PLL motif leads to accumulation in the same compartment, the simplest interpretation is that Rab5, CORVET and the PLL motif act at the same step: the export of VHA-a3 from the TGN/EE towards the tonoplast. Two models, which differ in how much VHA-a3 passes through the TGN/EE, can accommodate this.

In a dual-route model, most newly synthesized VHA-a3 travels from the ER directly to the tonoplast by the Golgi-independent route (Viotti *et al*., 2013), whose machinery is unknown, and only a small fraction leaves the ER by the conventional route and reaches the TGN/EE via the Golgi. From there, it is exported to the tonoplast in a Rab5-, CORVET- and PLL-dependent manner. This model extends the biosynthetic transit model discussed above and explains why the TGN/EE pool of wild type VHA-a3 is small at steady state. It predicts that inhibition of Rab5 or CORVET retains only a fraction of newly synthesized VHA-a3 at the TGN/EE, while the remainder still reaches the tonoplast directly. It does not readily explain, however, why disrupting the PLL motif shifts a substantial part of VHA-a3 to the TGN/EE: this would require the motif to act also on route choice at ER exit, or the minor pool to expand considerably when its export is slowed.

In a Golgi-bypass model, all newly synthesized VHA-a3 leaves the ER by a route that bypasses the Golgi stacks but delivers it to the TGN/EE, from where it is exported to the tonoplast in a Rab5-, CORVET- and PLL-dependent manner. The Golgi independence of VHA-a3 delivery (Viotti *et al*., 2013) and its passage through the TGN/EE are then not in conflict, and the small steady-state pool of VHA-a3 at the TGN/EE reflects rapid export rather than low flux. This model explains with a single route why VHA-a3 accumulates at the TGN/EE upon inhibition of Rab5 or CORVET and upon disruption of the PLL motif, and it is consistent with the accumulation of VHA-a3 in BFA compartments (Figure 2). Because every VHA-a3-containing complex would then acidify the TGN/EE in transit, it would also provide a simple basis for compensation in *vha-a1*. It predicts that inhibition of Rab5 or CORVET retains essentially all newly synthesized VHA-a3 at the TGN/EE, and that VHA-a3 released from the ER appears at the TGN/EE without first labelling Golgi stacks.

The two models can be distinguished by following newly synthesized VHA-a3 in the CORVET knockdown, for example after inducible expression or photoconversion: partial retention at the TGN/EE would favor the dual-route model, whereas complete retention would favor the Golgi-bypass model. In both models the PLL motif is required for efficient export, but the machinery that reads it remains unknown, as wild type VHA-a3 was unaffected in all adaptor mutants tested. Both models are also compatible with an additional contribution of retrograde transport from the tonoplast (Feng *et al*., 2025) to the TGN/EE pool, and with the AP-4-dependent accumulation of VHA-a3-AAA discussed below.

### What does the PLL motif do?

The PLL motif is a quantitative determinant: its disruption shifts the balance towards the TGN/EE without abolishing tonoplast localization, and introducing the proline into VHA-a1 (S174P) does not move VHA-a1 to the tonoplast. Three models could explain this.

The PLL motif could be a positive sorting signal recognized by machinery that promotes tonoplast delivery or prevents entry into the TGN/EE, as dileucine-type signals do for other Arabidopsis membrane proteins(Gasber *et al*., 2011; Pedrazzini *et al*., 2013; Li *et al*., 2016). However, it does not match the canonical [DE] xxxL [LI] consensus, and wild type VHA-a3 was unaffected in all adaptor and retromer mutants tested, so its reader remains unidentified.

Alternatively, the alanine substitutions could create rather than remove a signal, and the genetic data fit such a kinetic-trap model at least as well. In plants, AP-4 is best characterized as an adaptor for TGN/EE-to-vacuole transport and associates with a vacuolar subdomain of the TGN/EE (Fuji *et al*., 2016; Shimizu *et al*., 2021). If the mutated loop were recognized by AP-4 but exported inefficiently, VHA-a3-AAA would accumulate at the TGN/EE in an AP-4-dependent manner and, without AP-4, follow its default route to the tonoplast. This explains the *ap4m* phenotype without assigning AP-4 to the retrieval route, in which it has not been implicated (Feng *et al*., 2025).

The TGN/EE pool of VHA-a3-AAA thus depends on AP-4, but our data do not reveal the mechanism. Retrieval from the tonoplast has been demonstrated without implicating AP-4 (Feng *et al*., 2025), which in plants is otherwise known to mediate TGN/EE-to-vacuole transport (Fuji *et al*., 2016). AP-4 may therefore either contribute to retrieval or retain VHA-a3-AAA in an AP-4-defined subdomain; only the former predicts that retrieval of established tonoplast-to-TGN/EE cargo depends on AP-4.

Finally, the PLL motif could act structurally or via lipids. It lies in a disordered loop of the N-terminal domain, the region that binds compartment-specific phosphoinositides in Stv1p and mammalian a-isoforms (Banerjee and Kane, 2017; Mitra *et al*., 2023). Changing it could alter phosphoinositide preference or conformation, and thereby residence time at the TGN/EE, without a dedicated sorting receptor.

In ap1m2, VHA-a3-AAA was partially mislocalized to the plasma membrane. Because loss of AP-1 severely disrupts Golgi and TGN/EE organization (Park *et al*., 2013), this mislocalization could reflect a general trafficking defect. However, the established AP-1 cargo INT1 (Wang *et al*., 2014) showed a similar redistribution to the plasma membrane (Supplemental Figure 23), whereas VHA-a1 retained its characteristic TGN/EE localization. These observations suggest that VHA-a3-AAA behaves as an AP-1-dependent vacuolar cargo that follows a default route to the plasma membrane when AP-1-mediated sorting is impaired. Although the unchanged localization of VHA-a1 argues against a general trafficking defect, retromer-mediated retrieval may maintain its TGN/EE localization in the absence of AP-1, potentially masking a requirement for AP-1 in VHA-a1 sorting.

SNX1 likewise promotes delivery of VHA-a3-AAA to the tonoplast and does not affect VHA-a1. Still, SNX1 contributes to both recycling and vacuolar sorting (Zhang *et al*., 2022), so its effect may reflect altered endosomal maturation rather than direct recognition.

Although the export of wild type VHA-a3 from the TGN/EE requires CORVET, its localization was unaffected in *ap1m2* and all other adaptor, retromer and *SNX* mutants tested. Dependence on AP-1 and SNX1 became apparent only upon disruption of the PLL motif and the resulting accumulation of VHA-a3 at the TGN/EE. Whether AP-1 and SNX1 also contribute to the trafficking of the minor TGN/EE pool of wild type VHA-a3 therefore remains unclear.

The partial mislocalization of VHA-a1 upon coexpression with VHA-a3-AAA (Supplemental Figure 15) suggests that both isoforms may compete for a common TGN/EE retention or retrieval factor of limited availability. Saturation of a similar mechanism could also explain the redistribution of Stv1p to the vacuole in yeast lacking Vph1p (Perzov *et al*., 2002).

### Why does compensation fail in the male gametophyte?

To explain why VHA-a2 and VHA-a3 fail to fully compensate for the loss of VHA-a1 during male gametophyte development, and why the resulting defects manifest at distinct developmental stages, we considered four explanations that are not mutually exclusive.

A capacity model proposes that the small TGN/EE pool of VHA-a3 suffices for vegetative cells but not for phases of exceptional secretory demand, namely primexine formation and tube growth through the style. Partial rescue by the wild type VHA-a3 transgene and by growth at 17 °C, which slows development, fits a dosage threshold and predicts that rescue depends on the amount of VHA-a3 rather than on its targeting.

A location model proposes that what matters is not the amount of V-ATPase at the TGN/EE but its position within it, as the compartment comprises AP-1-associated secretory and AP-4-associated vacuolar subdomains (Shimizu *et al*., 2021). If wild type VHA-a3 enters mainly through the vacuolar subdomain, it may leave the secretory subdomain under-acidified, which would matter most when secretion dominates. This model is supported by the dissociation between bulk colocalization and rescue, as MpVHA-a-ΔP166 rescues *vha-a1* without measurably increasing colocalization with VHA-a1 in pollen, and predicts a subdomain-selective deficit that bulk pH measurements may underestimate.

A sporophytic model holds that the tapetum contributes to the defect. Tapetum-specific VHA-a1 expression failed to rescue and callose deposition was normal, but electron-dense deposits at the tapetum-middle layer interface (Figure 3Q) suggest misdirected tapetal secretion. That failure shows tapetal VHA-a1 is not sufficient, not that it is dispensable, so a combined requirement in the tapetum and microspores remains possible.

Finally, the early and late phenotypes could represent one defect with two readouts rather than two independent roles. In *vha-a1/+* plants, premeiotic VHA-a1 may mask the early defect only partially, so that mutant pollen completes development with subtle deficits in wall, coat or intine composition that become limiting in the style. Two observations are relevant: *vha-a1* pollen adheres more efficiently than complemented pollen, indicating an altered surface, and homozygous *vha-a1* plants grown at 17 °C set seed after self-pollination (Supplemental Figure 1), showing that mutant tubes reach the ovules without competition. The absence of male transmission from heterozygotes may therefore reflect a competitive disadvantage rather than an inability to traverse the style.

### ER exit: separate pathways or isoform-specific assembly?

Catalytically inactive VHA-a1 and VHA-a3 are retained in the ER only in the presence of their own wild type isoform, which we interpreted as evidence against competition for a shared export route. An alternative rests on V_O_ assembly: V_O_ is assembled in the ER and only assembled complexes exit (Per Malkus *et al*., 2004). If each subunit a isoform preferentially assembles with particular c, d or e subunit isoforms, or with isoform-specific assembly factors, it would outcompete its own inactive variant but not the other. Separate export pathways predict that ER-exit requirements map to the cytosolic N-terminal domain, whereas assembly competition predicts preferential association with particular V_O_ subunits.

The tonoplast localization of VHA-a1R730N in *vha-a1* is likewise open to more than one interpretation: retrieval to the TGN/EE may require an active pump, or the substitution may alter the conformation of subunit a. A requirement for an acidic TGN/EE is less likely, because TGN/EE pH is only mildly elevated; a requirement for activity would act at the pump itself, for example through an activity-dependent conformation recognized by the retrieval machinery.

### Subfunctionalization, escape from adaptive conflict, or regulatory divergence?

The rescue of *vha-a1* by MpVHA-a-ΔP166 argues that VHA-a1 did not acquire a new biochemical activity required for pollen development: a single-residue change allows a protein from a lineage that lacks pollen to perform a seed-plant-specific reproductive function. This conclusion is limited to what our assays measure and does not exclude subtler differences in coupling or regulation (Vasanthakumar *et al*., 2019).

The data also fit models other than classical subfunctionalization. VHA-a1 acquired new targeting determinants, including the a1-TD and additional features that persist in VHA-a1-S174P. This is consistent with the escape from adaptive conflict model (Des Marais and Rausher, 2008), in which the ancestral isoform represented a compromise between targeting to the two compartments, and gene duplication allowed each copy to optimize targeting to one compartment. Alternatively, under regulatory subfunctionalization, the decisive change would lie in expression rather than protein properties.

Marchantia provides a useful contrast: MpVHA-a-ΔP166 complements loss of the essential endogenous isoform although it accumulates at the TGN/EE in thallus cells. A single isoform with a shifted balance can therefore still support vacuolar acidification, presumably through the same low-level exchange we propose for Arabidopsis.

## Conclusion

We identify, to our knowledge, the first sequence determinant that biases a plant V-ATPase isoform towards the tonoplast. Redirecting a tonoplast isoform or the single isoform of a bryophyte towards the TGN/EE suffices to perform the essential reproductive functions of the seed-plant TGN/EE isoform. Isoform specialization in plants therefore rests on differential targeting rather than on a new biochemical activity. Functional redundancy is likely mediated by small pools of V-ATPase isoforms outside their predominant compartments, whose limits are exposed by the secretory demand of the male gametophyte. Whether these pools arrive by retrograde transport or biosynthetic transit, whether all or only a fraction of VHA-a3 passes through the CORVET-dependent exit from the TGN/EE, and whether AP-4 acts in retrieval or as an anterograde kinetic trap remain open questions that make distinct predictions.

## Supplemental Materials and Methods

### Plant material and growth conditions

The *Arabidopsis thaliana* Columbia-0 (Col-0) ecotype was used throughout this study. The *vha-a1* mutant and the *UBQ10: VHA-a3-pmScarlet-I*, *UBQ10: VHA-a3-a1-TD-GFP* and *UBQ10: MpVHA-a-mVenus* lines were previously described by (Lupanga *et al*., 2020). The *VHA-a1: VHA-a1-GFP*, *VHA-a3: VHA-a3-GFP* and *VHA-a3: VHA-a3-mRFP* lines were described by Dettmer *et al*. (2006), *UBQ10: VHA-a1-mNeonGreen* by (McKay *et al*., 2025) and *VHP1-GFP* by (Segami *et al*., 2014) . The *fer-2 rbohd* double mutant was generated by crossing *fer-2* (Deslauriers and Larsen, 2010) with *rbohd* (Torres *et al*., 2002). Retromer-associated mutants included *vps35b-1 vps35c-1* (Yamazaki *et al*., 2008), *snx1-2* (Jaillais *et al*., 2006) and *snx2a-1 snx2b-1* (Pourcher *et al*., 2010). Adaptor protein complex mutants included *pat2-2* (Feraru *et al*., 2010) , *hap13* and *ap1m2-1* (Johnson *et al*., 2004; Park *et al*., 2013). Artificial microRNA (amiRNA) lines targeting CORVET and HOPS subunits; *VPS8* and *VPS39* respectively were previously described by (Takemoto *et al*., 2018).

For confocal microscopy, seeds were surface sterilized with ethanol and sown on ½ Murashige and Skoog (MS) medium containing 0.5% sucrose, 0.5% phytoagar and 10 mM MES (pH 5.8, adjusted with KOH). MS basal salts and phytoagar were obtained from Duchefa. Seeds were stratified at 4 °C for 48 h and grown under long-day conditions (LD; 16 h light/8 h dark) for 6 days. For low-temperature experiments, plants were initially grown at 22 °C and transferred to 17 °C at 22 days after germination (DAG).

*Marchantia polymorpha* accessions Takaragaike-1 (Tak-1, male) and Takaragaike-2 (Tak-2, female) were used as wild type (Ishizaki *et al*., 2008) . Thalli were maintained on ½ Gamborg’s B5 medium containing 1% (w/v) agar at 22 °C under continuous white light. Reproductive development was induced by supplementation with far-red light, and spores were obtained by crossing male and female lines (Ishizaki *et al*., 2008; Kubota *et al*., 2013; Kanazawa *et al*., 2020)

### Molecular cloning and plant transformation

#### GreenGate constructs for *Arabidopsis*

GreenGate modules used for construct assembly are listed in Supplemental Table 1, primers used for module generation in Supplemental Table 2, and primers used for site-directed mutagenesis in Supplemental Table 5. PCR-derived entry modules were verified by sequencing prior to assembly of the final destination vectors.

#### Fluorescent protein entry modules

The *mScarlet3* and *mNeonGreen* coding sequences were synthesized, amplified by PCR and blunt-end cloned into pJET1.2. The fragments were excised by *Eco*31I digestion and cloned into pGGB00 to generate pGGB-mScarlet3-GSL and pGGB-mNeonGreen-GSL.

#### Fluorescently tagged membrane proteins

The coding sequences of SRβ2 (At2g18770), INT1, SUC4 and ERDL6 were amplified from cDNA and cloned into pGGC000 via *Eco31*I restriction sites. The resulting entry modules were used to generate *UBQ10:SRβ-mTurquoise*, *UBQ10: mNG-INT1*, *UBQ10: mNG-SUC4*, *UBQ10:mScarlet3-SUC4* and *UBQ10:ERDL6-GFP*. The previously described entry modules pGGC-VHA-a3 and pGGC-VHA-a1-intron10 (Lupanga *et al*., 2020) were used to generate *UBQ10: VHA-a3-mNG* and *UBQ10: VHA-a1-mCherry*, respectively.

### Site-directed mutagenesis

PCR-mediated site-directed mutagenesis of MpVHA-a, VHA-a1 and VHA-a3 was performed according to Wang and Malcolm (1999), with five cycles of single-primer extension prior to the standard QuikChange Site-Directed Mutagenesis protocol (Stratagene). For mutagenesis of putative targeting motifs in the N-terminal regions and introduction of the R730N mutation, pJET1.2-MpVHA-a-NT, pGGC-VHA-a1-intron10 and pGGC-VHA-a3 were used as templates, respectively. Multiple mutations were introduced through consecutive rounds of mutagenesis, with one codon substituted, inserted or deleted per round. All mutations were confirmed by sequencing (Eurofins) after each round of mutagenesis. The mutated N-terminal fragment of MpVHA-a was excised from pJET1.2-MpVHA-a-NT by *Bgl*II digestion and assembled with the sequence encoding the C-terminal region of MpVHA-a, *Arabidopsis* VHA-a1 intron 10 and the corresponding GreenGate modules (Supplemental Table 5) to generate the final destination vectors for *Arabidopsis* transformation.

### Chimeric VHA-a constructs

The first 658 bp of the *Chara braunii VHA-a* sequence (GBG69770) and a 708 bp fragment starting at nucleotide 199 of the *Klebsormidium nitens VHA-a* sequence (kfl00005_0660_v1.1) were synthesized (Eurofins) with flanking *Eco*31I restriction sites. The fragments were amplified by PCR, blunt-end cloned into pJET1.2 and excised from sequence verified clones by *Bgl*II digestion. The resulting *CharaNT* and *KlebsNT* fragments were individually assembled with *VHA-a1-dodo, VHA-a1-intron10, VHA-a1-CT* (Lupanga *et al*., 2020) to generate *UBQ10: CharaNT-VHA-a1-GFP* and *UBQ10: KlebsNT-VHA-a1-GFP*.

### *Selaginella* VHA-a construct

The full-length *Selaginella moellendorffii VHA-a* coding sequence (sequence ID: 182335) was amplified from cDNA in two fragments and blunt-end cloned into pJET1.2. The fragments were excised from sequence verified clones by *Not*I and *Nco*I digestion and assembled with the corresponding entry modules to generate *UBQ10: Selaginella-VHA-aii-GFP*.

### CRISPR/iCas9 vector construction

The *KS-iCas9* vector backbone was generated to incorporate an intronized Cas9 (iCas9) while retaining GreenGate overhangs compatible with those of *pHEE401E* (Wang *et al*., 2015). A fragment comprising the *U6-26* promoter, spectinomycin resistance cassette, sgRNA scaffold and *U6-26* terminator was amplified from *pHEE401E* using primers introducing flanking *Bpi*I restriction sites (Supplemental Table 2). The PCR product and the iCas9 containing vector *pAGM51559* (Grützner *et al*., 2020) were digested with *Bpi*I and ligated to generate *KS-iCas9*.

Two CRISPR target sites per gene were selected using CHOPCHOP (https://chopchop.cbu.uib.no; Labun *et al*., 2019) to generate deletions spanning the region between the target sites. Guide sequences with at least four nucleotide mismatches to other potential target sites in the *Arabidopsis* genome were selected to minimize the risk of off-target mutations. For simultaneous expression of two sgRNAs, the sgRNA scaffold–tRNA fragment was amplified from *pHEE2E-TRI* (Wang *et al*., 2015) using primers incorporating the respective guide sequences (Supplemental Table 3). The PCR products and *KS-iCas9* were digested with *Eco*31I and ligated to generate the final CRISPR/iCas9 constructs.

### *Arabidopsis* transformation and mutant genotyping

Destination vectors were introduced into *Agrobacterium tumefaciens* GV3101:pMP90 (pGGZ004) or ASE1(pSOUP+) (pGGZ001/3). GV3101:pMP90 transformants were selected on 5 mg/ml rifampicin, 10 mg/ml gentamycin, and 100 mg/ml spectinomycin., whereas ASE1(pSOUP+) transformants were selected using 100 µg/mL spectinomycin, 5 µg/mL tetracycline, 25 µg/mL chloramphenicol and 50 µg/mL kanamycin. *Arabidopsis* plants were transformed using standard procedures, and transgenic plants were selected on MS medium containing the appropriate antibiotics.

Mutations were identified by PCR amplification of genomic DNA extracted from rosette leaves using primers flanking the CRISPR target sites (Supplemental Table 4), followed by agarose gel electrophoresis and sequencing (Eurofins). The presence or absence of CRISPR T-DNA was determined by PCR using *Cas9*-specific primers (Supplemental Table 4) followed by agarose gel electrophoresis.

Gene structure diagrams were generated using exon-intron coordinates obtained from the Araport11 genome annotation (Cheng *et al*., 2017).

### Construct generation and transformation of *Marchantia*

Oligonucleotides for DNA construction used in this study are listed in Supplemental Table 2 and 3. The genomic sequence of Mp*VHA-a* was amplified by PCR from genomic DNA prepared from *M*. *polymorpha* accession Tak-1 for entry vector construction. The amplified products were subcloned into pENTR/D-TOPO (Thermo Fisher) according to the manufacturer’s instructions. *mCherry* cDNA with a linker sequence was inserted into the Asc*I* site of the pENTR vector containing the cDNA for Mp*VHA-a* using the In-Fusion HD cloning kit (Clontech), according to the manufacturer’s instructions. Target sequences for genome editing were selected from the CRISPRdirect website (Naito *et al*., 2015) Double-stranded DNA fragments of the target sequences were subcloned into pMpGE_En04 to construct dual-gRNA vectors to generate mutants with a large genomic sequence deletion (Sugano *et al*., 2018; Koide *et al*., 2020). The entry clones described above were transferred to destination vectors, pMpGWB101 *_pro_*Mp*SYP2:GW* (Ishizaki *et al*., 2015; Kanazawa *et al*., 2022) for expression of fluorescent protein fusions and pMpGE011 for genome editing (Sugano *et al*., 2018) using Gateway LR Clonase II Enzyme Mix (Thermo Fisher) according to the manufacturer’s instructions.

### Pharmacological treatments and staining

*Arabidopsis* seedlings were incubated at room temperature in liquid ½ MS medium containing 0.5% sucrose (pH 5.8, adjusted with KOH) supplemented with 50 µM brefeldin A (BFA), 1 µM FM4-64, 30 µM dexamethasone (DEX), 60 µM estradiol or concanamycin A (ConcA), as indicated. Stock solutions were prepared in DMSO and control samples received equivalent amounts of DMSO.

### Vegetative growth assays

#### Rosette growth

Seedlings were transferred to individual pots at 7 DAG and grown under long day conditions for 21 days. Rosettes were photographed using a Nikon D3300 digital camera, and rosette area and diameter were quantified using Rosette Tracker in Fiji (De Vylder *et al*., 2012; Schindelin *et al*., 2012).

#### Hypocotyl and root length assays

Seeds were surface sterilized with ethanol and were sown on horizontal (hypocotyl assay) or vertical (root assay) agar plates supplemented with ConcA at final concentrations of 0, 7.5, 12.5, 25, 50, 75, 125, 250 and 500 nM. Following stratification at 4 °C for 48 h, germination for hypocotyl assays was induced by a 4-hour light pulse, followed by incubation in darkness at 22 °C for 4 days. Etiolated seedlings were arranged on transparent film and scanned at 600 dpi using a Ricoh IM C300 scanner. For root length assays, seedlings were grown under long day conditions for 7 days and photographed using a Nikon D3300. Hypocotyl and root lengths were quantified using Fiji.

### Microscopy and image analysis

#### Confocal microscopy and image processing

Root cells of 6-day-old *Arabidopsis* seedlings were imaged above the division zone using a Leica STELLARIS 8 confocal laser scanning microscope equipped with an HC PL APO CS2 63×/1.20 water-immersion objective. mTurquoise was excited at 458 nm, mNeonGreen and GFP at 488 nm, and mVenus at 514 nm, whereas mRFP, mCherry, mScarlet3, pmScarlet-I and FM4-64 were excited at 561 nm using the white light laser (WLL). Images were acquired using Leica Application Suite X (LAS X). Image processing, including Gaussian blur (σ = 0.6–0.7 pixels) and whole image brightness and contrast adjustments, was performed in Fiji (Schindelin *et al*., 2012).

Five-day old *Marchantia* thalli were mounted in liquid ½ Gamborg’s B5 medium and imaged using a Zeiss LSM780 confocal microscope equipped with a 63×/1.4 oil-immersion objective and lambda and Airyscan detectors. For spectral imaging, excitation was at 488 and 561 nm, and emission was collected between 482 and 659 nm. Spectral unmixing and Airyscan processing were performed using ZEN 2.3 SP1 software (Carl Zeiss).

### Colocalization analysis

Colocalization was quantified using the JACoP plugin in ImageJ (Bolte, 2006). For root cells, nine to ten images per condition were processed using a mean filter with a radius of 2 pixels and background subtraction with a rolling-ball radius of 20 pixels. Pearson’s correlation coefficients were determined (Dunn *et al*., 2011). For pollen grains, the autofluorescent exine was excluded from the analysis by selecting only the interior of each grain. The resulting images were processed using a mean filter with a radius of 1.5 pixels, followed by background subtraction with a rolling-ball radius of 20 pixels. Uniform thresholds were applied across images to exclude background fluorescence.

### Cryosectioning and immunogold labelling

Six-day-old *Arabidopsis* seedlings and stage 12–13 anthers were fixed in 4% paraformaldehyde (PFA) in microtubule-stabilizing buffer (MTSB) for 1 h, followed by 8% PFA in MTSB for 90 min at room temperature. Samples were washed three times in MTSB and embedded in 10–12% gelatin. After solidification on ice, gelatin blocks were infiltrated with a cryoprotectant containing polyvinylpyrrolidone (PVP) and 2.3 M sucrose, diluted 1:1 (v/v) with distilled water, for 4 h at 4 °C, followed by incubation in undiluted cryoprotectant for at least 2 days at 4 °C. Blocks were mounted on specimen stubs and frozen in liquid nitrogen.

Cryosections were prepared using a Leica Ultracut UC7 ultramicrotome equipped with a cryochamber. Sections of 400 nm for confocal microscopy and 100 nm for transmission electron microscopy (TEM) were cut at −70 °C and −115 °C, respectively.

For confocal microscopy, sections were stained with DAPI, mounted in Mowiol and imaged using a Zeiss LSM 880 microscope equipped with an Airyscan detector operated in SR or R-S mode.

For TEM, sections were collected on nickel grids and immunogold-labeled with an anti-V-PPase antibody (Agrisera; 1:20) and 6-nm gold-conjugated goat anti-rabbit IgG (Dianova; 1:15). Gold particles were enhanced using R-Gent SE-EM Silver Enhancement Reagents (Aurion) according to the manufacturer’s instructions. Sections were embedded in a mixture of 3% uranyl acetate and 2% methylcellulose (1:5, v/v), incubated for 10 min on ice, air-dried for 30 min and imaged using a JEOL JEM-1400Plus transmission electron microscope operated at 120 kV and equipped with a Tietz TemCam F-416 CMOS camera.

### High-pressure freezing, freeze substitution and transmission electron microscopy

Dissected anthers were subjected to high-pressure freezing as described by Scheuring *et al*. (2011), followed by freeze substitution using a Leica EM AFS2 device (Hillmer *et al*., 2012). Samples were embedded in resin, and ultrathin sections were prepared using a Leica Ultracut S microtome. Sections were examined using a JEM1400 transmission electron microscope equipped with a TVIPS TemCam F416 digital camera.

### pH measurements

#### TGN/EE pH

TGN/EE luminal pH was determined using the SYP61-pHusion sensor (Luo *et al*., 2015) as previously described by (McKay *et al*., 2022). Seedlings expressing SYP61-pHusion were grown vertically for 10 days at 22 °C under long day conditions (16 h light/8 h dark) on ½ MS medium (Duchefa Biochemie) containing 0.5% sucrose, 0.5 g/L MES and 0.8% agar (pH 5.6–5.8, adjusted with KOH). Prior to imaging, seedlings were incubated for 2 h in liquid ½ MS medium containing either 1 µM concanamycin A (ConcA) or an equivalent volume of DMSO as a solvent control. Root epidermal cells in the elongation zone were imaged using a Leica STELLARIS 8 confocal laser scanning microscope equipped with an HC PL APO 63× water-immersion objective (RFP excitation: 555 nm, emission: 560–734 nm; GFP excitation: 473 nm, emission: 478–550 nm). A calibration curve was generated using 50 mM MES-BTP solutions containing 50 mM ammonium acetate as previously described (McKay *et al*., 2022).

#### Cell sap pH

Cell sap pH was measured as previously described (Krebs *et al*., 2010).

### Reproductive development and pollen morphology

#### Flower and silique imaging

Flowers and siliques were imaged using a Zeiss Stemi 2000-CS stereomicroscope. Opened siliques were imaged using a Zeiss SteREO Discovery.V20.

### Alexander staining for pollen viability

Anthers from stage 12 or 13 flowers were incubated in 20 µL Alexander staining solution (Alexander, 1969) for 3–4 h at room temperature. The staining solution (10 mL) contained 1 mL of 95% ethanol, 100 µL of 1% malachite green in 95% ethanol, 5 mL distilled water, 2.5 mL glycerol, 467 µL phenol, 0.5 g chloral hydrate, 0.5 mL of 1% acid fuchsin, 50 µL Orange G and 400 µL of 4% acetic acid. Samples were covered with a coverslip, sealed with Fixogum (Marabu) and imaged using a Zeiss Axio Imager M1.

### Confocal microscopy of anthers and exine morphology

Flower buds at the desired developmental stages (Sanders *et al*., 1999) were dissected using a Zeiss Stemi 2000-CS stereomicroscope at 50× magnification, leaving the anthers attached to the pedicel.

For ClearSee clearing (Kurihara *et al*., 2015), anthers were fixed in 4% (w/v) PFA in phosphate-buffered saline (PBS) for 1 h at room temperature, washed twice in PBS for 1 min each and cleared in ClearSee solution (10% (w/v) xylitol, 25% (w/v) urea and 15% (w/v) sodium deoxycholate) for 6–9 days at room temperature in the dark. The clearing solution was renewed after 3 days. Anthers were stained with 10 µg/mL DAPI in ClearSee for approximately 20 h in the dark, washed in ClearSee for 30 min and mounted in 50 µL ClearSee solution.

Combined aniline blue and DAPI staining was adapted from (Tsuchimatsu *et al*., 2020). Anthers were fixed in ethanol: acetic acid (3:1, v/v) for 16 h at room temperature, rehydrated through a graded ethanol series (99%, 70% and 50%; 30 min each) and incubated in 1 N NaOH for 3 h at room temperature in the dark. Samples were incubated in 10 µg/mL DAPI in 100 mM K₂HPO₄ for 1 h, mounted in the same solution supplemented with 0.1% aniline blue and incubated for approximately 3 h at room temperature in the dark. Anthers were imaged using Leica TCS SP5 II and Leica STELLARIS 8 confocal microscopes.

Exine morphology was analyzed using its intrinsic autofluorescence. Pollen grains were mounted in liquid ½ MS medium (pH 5.8, adjusted with KOH) and imaged using an HCX PL APO lambda blue 63×/1.20 water-immersion objective (excitation: 488 nm; emission: 505–550 nm).

### Pollen germination and pollen–pistil interaction assays

#### Pollen growth medium

Freshly prepared pollen growth medium contained 0.01% H₃BO₃, 5 mM CaCl₂, 5 mM KCl, 1 mM MgSO₄ and 10% sucrose (pH 7.5, adjusted with NaOH) and was solidified with 1.5% ultra-low gelling temperature agarose (Sigma-Aldrich). Epibrassinolide (10 µM) was added after cooling.

#### In vitro pollen germination

The protocol was adapted from (Boavida and McCormick, 2007; Rodriguez-Enriquez *et al*., 2013; Vogler *et al*., 2014; Muro *et al*., 2018). Stage 13– 15 flowers from wild type and *vha-a1 VHA-a1-GFP* +/- were incubated in a moist chamber for 30 min at room temperature followed by 30 min at 28 °C. Pollen from 5–10 flowers per sample was deposited onto cellophane placed over 160 µL pollen growth medium in MatTek dishes and incubated for 4 h at 22 °C in the dark. Pollen was imaged using a Leica STELLARIS 8 microscope equipped with an HC PL FLUOTAR 10× air objective (excitation: 488 nm; GFP emission: 505–550 nm; autofluorescence: 580–660 nm). Pollen tube lengths were measured using the segmented line tool in Fiji, and all pollen grains showing signs of germination were scored as germinated.

#### Preparation of pistils

For pollen adhesion, hydration and semi-in vivo germination assays, stage 12 flower buds were emasculated by removing the anthers, sepals and petals, covered with plastic bags to prevent desiccation and pollinated the following morning.

#### Pollen adhesion

The protocol was adapted from (Lee *et al*., 2020). Wild type pistils were pollinated using a single anther from *vha-a1* plants heterozygous for VHA-a1-GFP, harvested after 30-40 min and transferred to 1 mL water. Samples were vortexed twice for 10 s with a 5-min interval and centrifuged at 300 × g for 30 s. Pistils were fixed in 4% PFA in PBS (pH 7.4) under vacuum for 90 min, washed twice in PBS and cleared in ClearSeeAlpha (ClearSee supplemented with 50 mM sodium sulfite; (Kurihara *et al*., 2015, 2021) for 5–7 days in the dark with gentle agitation. Samples were mounted in ClearSeeAlpha, sealed with Fixogum and imaged using a Leica STELLARIS 8 microscope equipped with an HC PL APO CS2 20× water-immersion objective (excitation: 488 nm; GFP emission: 495–530 nm; autofluorescence: 590–660 nm). Before pollen quantification, the autofluorescence channel was subtracted from the GFP channel using Fiji.

#### Pollen hydration

The protocol was adapted from (Lee *et al*., 2020) ). Wild type pistils were placed horizontally on solid ½ MS medium containing 0.5% sucrose and 0.55% phytoagar (pH 5.8, adjusted with KOH) and pollinated with a monolayer of pollen from *vha-a1* plants heterozygous for VHA-a1-GFP. Z-stacks were acquired at 2, 5, 10 and 15 min after pollination (MAP) using a Leica THUNDER M205 FCA imager equipped with an ET GFP filter cube and a 2× objective. Images were processed using Large Volume Computational Clearing. The minimum diameter of individual pollen grains was measured in Fiji, and relative changes in diameter were calculated using the diameter at 2 MAP as the reference.

#### Semi-in vivo pollen germination

The protocol was adapted from (Zhong *et al*., 2020). Wild type pistils from plants grown at 22 or 17 °C and *fer-2 rbohd* pistils from plants grown at 22 °C were pollinated with pollen from *vha-a1* plants heterozygous for VHA-a1-GFP grown at 22 or 17 °C. Ovaries were removed, and stigma–style segments were placed on 80–160 µL pollen growth medium in MatTek dishes and incubated for 5–7 h at 22 °C in a moist chamber. Samples were imaged using a Leica STELLARIS 8 microscope equipped with an HC PL FLUOTAR 10× air objective (excitation: 488 nm; GFP emission: 505–540 nm; autofluorescence: 590–650 nm). Pollen tubes emerging from the cut style were counted, and their lengths were measured from the cut surface to the tube tip. Pollen tube lengths of *vha-a1* pollen were normalized to those of wild type pollen within each sample.

### Quantitative real-time PCR (qRT-PCR)

Quantitative real-time PCR was performed using Luna Universal qPCR Master Mix (New England Biolabs) on a qTOWER³ real-time PCR system (Biometra) with the primers listed in Supplemental Table 4. After averaging technical replicates, target gene Ct values were normalized to *Tubulin2*. Relative transcript abundance was calculated using the 2⁻ΔΔCt method (Livak and Schmittgen, 2001), with Col-0 from the corresponding biological replicate serving as the calibrator. Statistical tests were performed on ΔCt values.

### Multiple sequence alignments

Multiple sequence alignments were generated using Clustal Omega (Sievers *et al*., 2011; Madeira *et al*., 2022) and analyzed using Geneious v10.1.3 (Kearse *et al*., 2012).

### Data visualization and statistical analysis

Unless otherwise stated, data visualization and statistical analyses were performed in R using RStudio (version 2025.05.0), with a significance threshold of α = 0.05. In boxplots, the box represents the interquartile range (IQR), with the horizontal line indicating the median and whiskers extending to the most extreme data points within 1.5 times the IQR. Statistical tests are specified in the corresponding figure legends.

### Accession numbers

Sequence data from this article can be found in The Arabidopsis Information Resource (TAIR) under the following accession numbers: VHA-a1, At2g28520; VHA-a3, At4g39080; SNX1, At5g06140; SNX2a, At5g58440; SNX2b, At5g07120; VPS35A, At2g17790; VPS35B, At1g75850; VPS35C, At3g51310; A9, At5g07230.AP1M2, At1g60780; AP3β, At3g55480; AP4M, At4g24550; AP5M, At2g20790; AP5Z, At3g15160; SPG11, At4g39420; SPG15, At2g25730; INT1, At2g43330; SUC4, At1g09960; SRβ2, At2g18770; ERDL6, At1g75220; FERONIA, At3g51550; RBOHD, At5g47910; VPS8, At4g00800; VPS39, At4g36630; ARA7, At4g19640.

The *Marchantia polymorpha VHA-a* sequence is available in the Marchantia genome database under the identifier Mp3g15140.1. The *Selaginella moellendorffii VHA-a* sequence is available on the Phytozome platform (Goodstein *et al*., 2012) under the identifier 182335. The *Klebsormidium nitens* and *Chara braunii VHA-a* sequences are available under the identifiers kfl00005_0660_v1.1 (Hori *et al*., 2014) and GBG69770 (Nishiyama *et al*., 2018), respectively.

## Author contributions

**Conceptualization:** K.S.

### Investigation and methodology

U.L. (subcellular localization and colocalization fluorescence microscopy, multiple sequence alignments, Alexander staining); K.B. (*vha-a1* phenotyping: vegetative growth, seed yield, pollen adhesion and hydration); K.B. and M.K. (Alexander staining, semi-in vivo and in vitro pollen germination assays, BFA fluorescence microscopy); J.A. (Fluorescence microscopy); R.R. (fluorescence microscopy, DAPI, aniline blue and Alexander staining, cryo-EM sample preparation); T.K. (Marchantia fluorescence microscopy); L.O. (ConcA dose-response assays, qRT-PCR); D.W.M. (TGN/EE pH measurements); S.R. (cryo-EM, immunofluorescence microscopy); S.H. (cryo-EM).

### Resources

U.L. (CRISPR mutants, T-DNA mutant characterization, construct cloning, transgenic Arabidopsis lines, marker-line crosses); R.R. (reciprocal and marker-line crosses, *vha-a1 VHA-a1-GFP* complementation line); T.K. (Marchantia construct cloning, CRISPR mutants and transgenic lines); J.A. (Artificial microRNA cloning and transgenic Arabidopsis lines, marker-line crosses); M.H. (PLL mutant construct cloning and transgenic Arabidopsis lines); F.F. (*vha-a2-2 vha-a3-2* CRISPR alleles).

**Formal analysis:** U.L., K.B., R.R., T.K., L.O., D.W.M., M.K.

**Writing - original draft:** U.L., K.S.

**Writing - review and editing:** All authors.

**Supervision:** U.L., M.K., T.U., K.S.

**Funding acquisition:** K.S., D.W.M., T.K., T.U.

## Acknowledgements

We thank Dr Nana Keinath for creating the *fer-2 rbohoD* double mutant. We also thank Beate Schöfer and Barbara Jesenofsky (COS, Heidelberg University) for technical assistance and Rebecca Stahl and Lorenz Henneberg for sample preparation and cryosectioning (University of Tübingen). This research was supported by the International Research Exchange Support Program of the National Institutes of Natural Sciences.

## Supplemental Figures

**Supplemental Figure 1.**
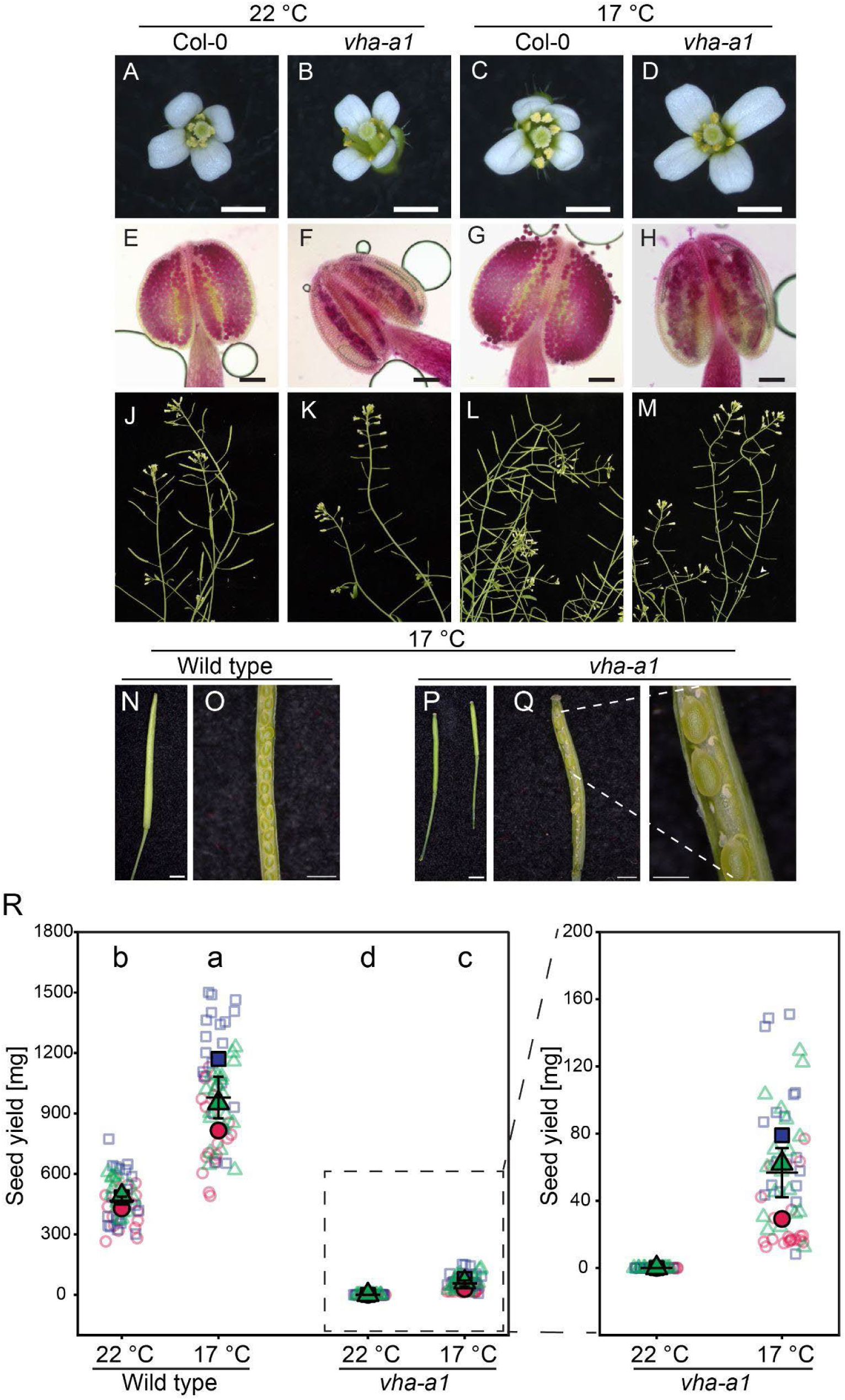
*vha-a1* fertility is enhanced by lowering the growth temperature. **(A, B, E, and F)**: Wild type and *vha-a1* flowers and anthers from plants grown at 22°C. *vha-a1* flowers lack pollen; Alexander staining confirms the absence of viable pollen in their anthers. (**C, D, G, and H**): Wild type and *vha-a1* flowers and anthers from plants grown at 17°C. Alexander staining reveals that *vha-a1* anthers now contain viable pollen, although in lower quantities compared to wild type anthers. (**J, K, L and M**) Wt and *vha-a1* plants grown at 22 °C (35 days after germination (DAG)) and 17 °C (50 DAG) under long day conditions. Scale bar represents 2 cm. (**N,O, P and Q**) Wild type and *vha-a1* siliques grown at 17 °C. Scale bar for closed siliques represents 2 mm; scale bar for opened siliques represents 1 mm. (**R**) Seed yield of Wild type and *vha-a1* plants grown at 22 and 17 °C under long day conditions. Data of 3 independent experiments are shown with n = 42-60 plants. Data points from different experiments are indicated with different shapes. Significant differences are indicated by different letters (Kruskal-Wallis followed by Dunn’s post-hoc test with Bonferroni correction, p < 0.05). For the 17 °C treatment, plants were initially grown at 22 °C for 21 days before being transferred to 17 °C. Boxplots: Box shows 25^th^-75^th^ percentile (IQR), line = median, whiskers = data within 1.5x IQR.

**Supplemental Figure 2.**
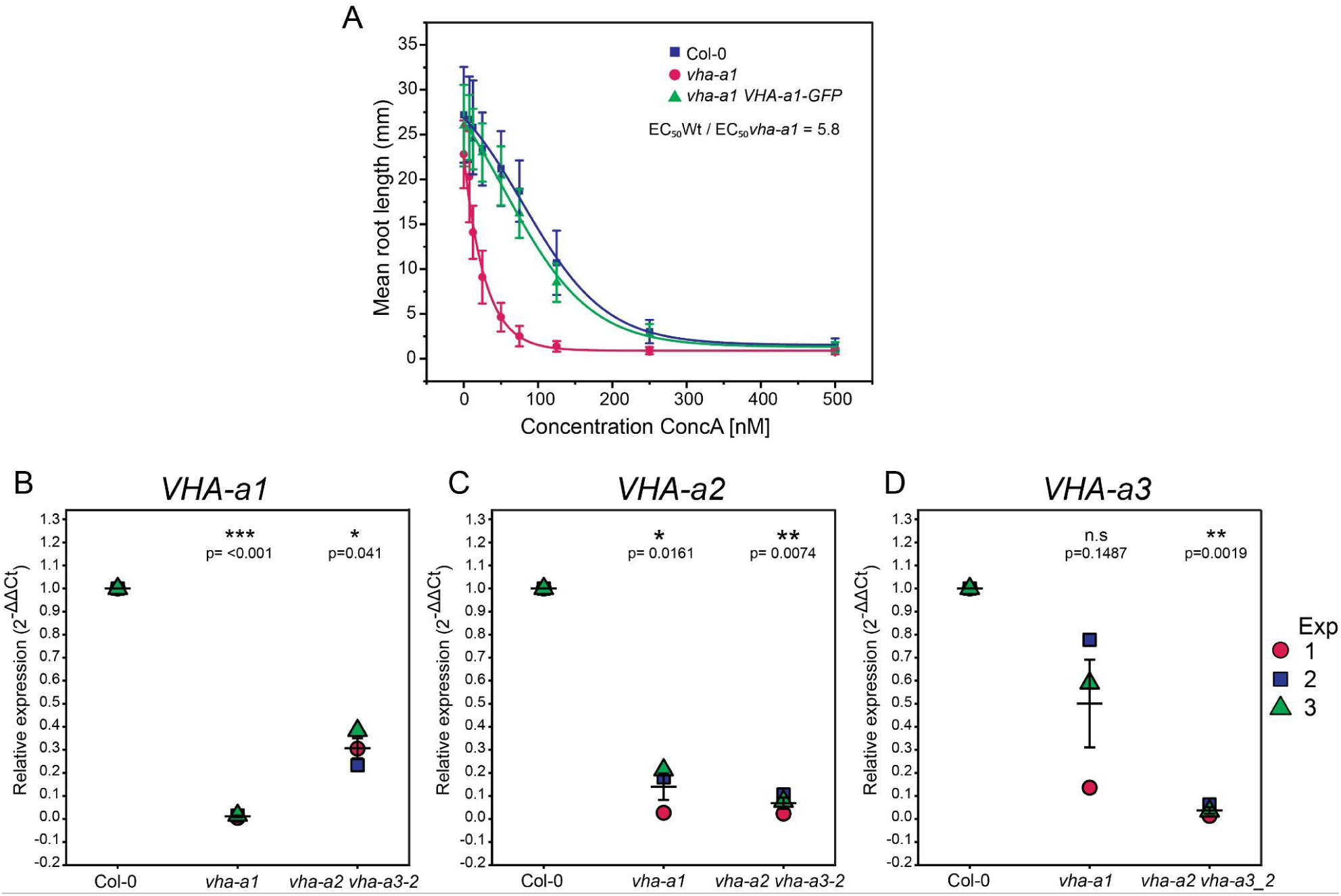
Loss of VHA-a1 increases root sensitivity to Concanamycin A without transcriptional upregulation of VHA-a2 or VHA-a3. **(A)** Dose-dependent inhibition of root growth by Concanamycin A (ConcA) in wild type (Col-0), *vha-a1*, and *vha-a1* complemented with *UBQ10:VHA-a1-GFP*. Points show mean root length, and error bars indicate SD at each concentration. One of three independent experiments is shown. Boltzmann sigmoidal curves were fitted using the R packages dr4pl and drc. The ratio of the wild type to *vha-a1* EC_50_ value was 5.8. **(B-D)** Relative transcript abundance of *VHA-a1* **(B)**, *VHA-a2* **(C)**, and *VHA-a3* **(D)**, determined by qRT-PCR in rosette leaves of Col-0, *vha-a1*, and *vha-a2 vha-a3* plants grown at 22 °C. Target gene Ct values were normalised to *TUBULIN2* after averaging technical replicates. Relative transcript abundance was calculated using the double-delta-Ct method (2^-ΔΔCt^), with Col-0 from the corresponding biological replicate as the calibrator. Colored symbols represent three independent biological replicates, with colors and shapes distinguishing experiments. Black horizontal lines and error bars indicate means ± SEM across n = 3 biological replicates. Statistical analyses were performed separately for each gene on ΔCt values using one-way repeated-measures ANOVA, with biological replicate as the blocking factor, followed by Dunnett’s multiple-comparisons test against Col-0. Adjusted P values are shown above the comparisons. Asterisks indicate significance: *, P < 0.05; **, P < 0.01; ***, P < 0.001; n.s., not significant.

**Supplemental Figure 3.**
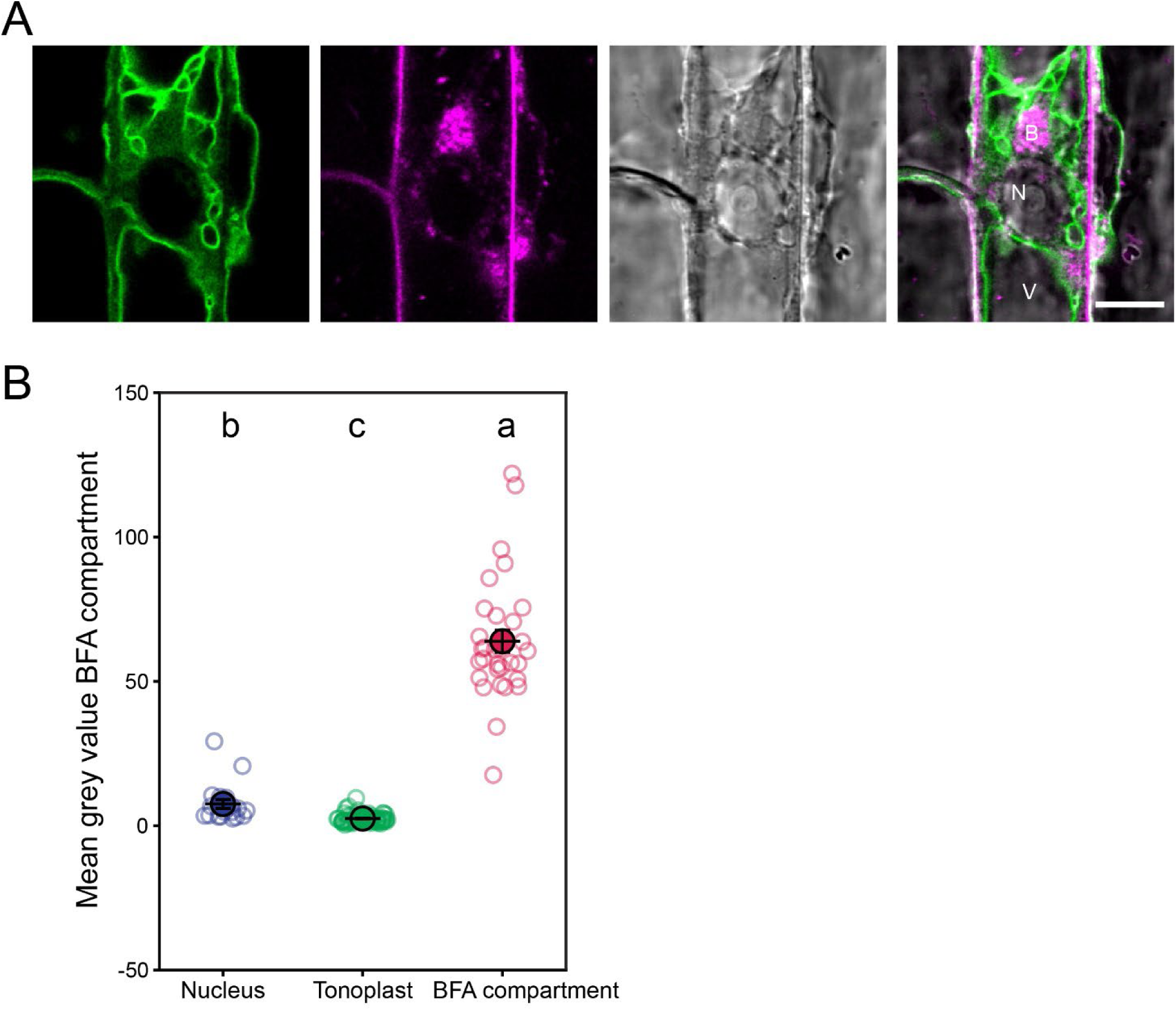
VHA-a3-GFP signal accumulation in BFA compartments can be discriminated from background fluorescence. (**A**)CLSM analyses of 6-days-old seedlings treated with 50 µm BFA for 3 h. Seedlings were stained with 1 µM FM4-64 for 15-20 min. Scale bar indicates 10 µm. V = Vacuole, N = Nucleus, B = BFA body. (**B**) Quantification of the mean fluorescence intensity of VHA-a3-mNG within BFA compartments, background signal in nuclei and vacuoles in differentiated root cells. Each point represents an individual BFA compartment, and horizontal lines indicate medians. Statistical significance was assessed using a two-sided Mann-Whitney U test (*P* < 0.001). Data were obtained from n=31 BFA compartments, n=19 nuclei, n= 60 vacuoles and from n=12 roots.

**Supplemental Figure 4.**
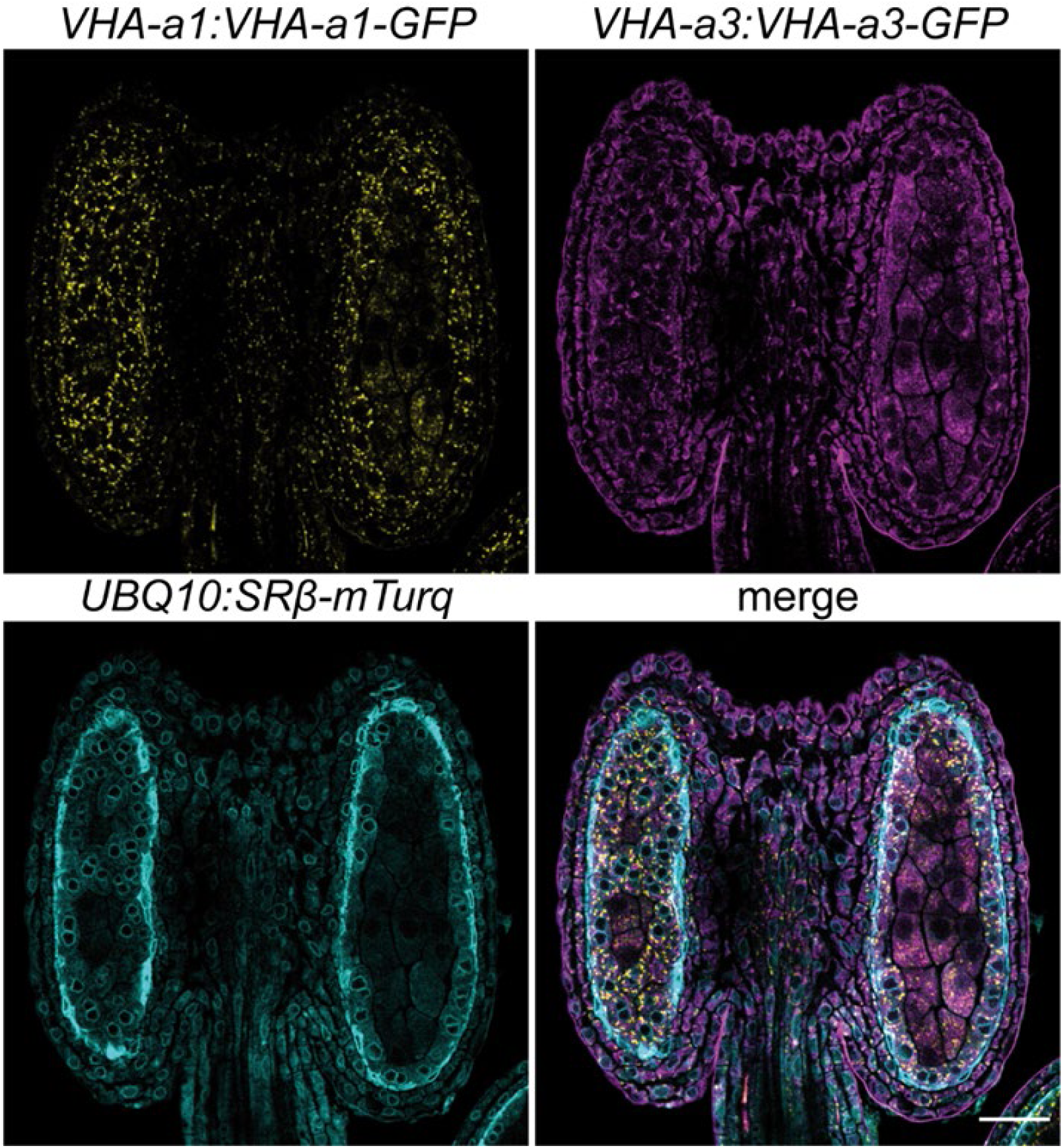
VHA-a1-GFP is highly expressed in the tapetum. Whole anthers at the stage of meiosis expressing VHA-a1-GFP, VHA-a3-RFP and SRβ-mTurquoise. An anther expressing *VHA-a1:VHA-a1-GFP*, *VHA-a3:VHA-a3-RFP* and *UBQ10:SRβ-mTurquoise* is shown. VHA-a1-GFP signal was found in the meiocytes as well as in the sporophytic tapetal cells of the anther wall. CLSM images of cleared anthers were taken. Scale bar = 25 μm.

**Supplemental Figure 5.**
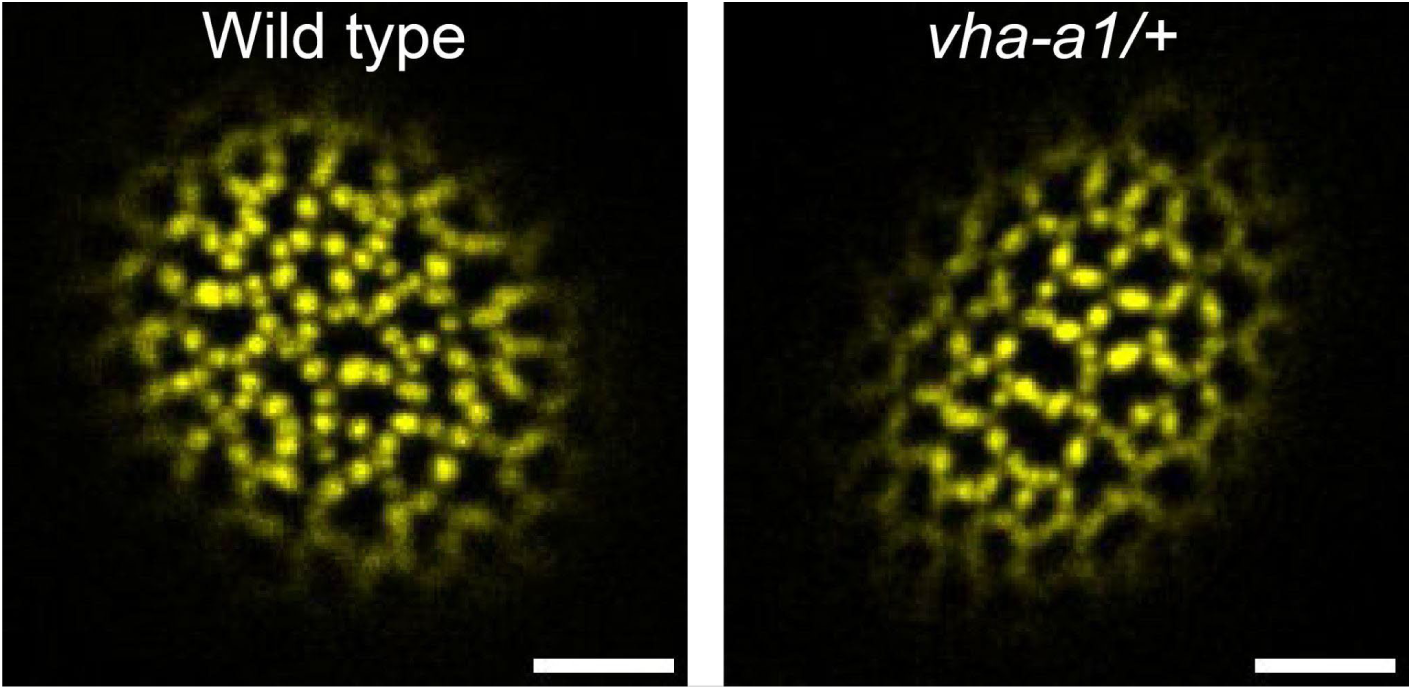
Pollen from *vha-a1/+* plants shows normal exine patterning. Representative CLSM images of pollen from wild type and *vha-a1/+* plants, visualised using exine autofluorescence. No obvious differences in exine patterning were observed between the two genotypes. More than 40 pollen grains were examined per genotype. Scale bars, 2 μm.

**Supplemental Figure 6.**
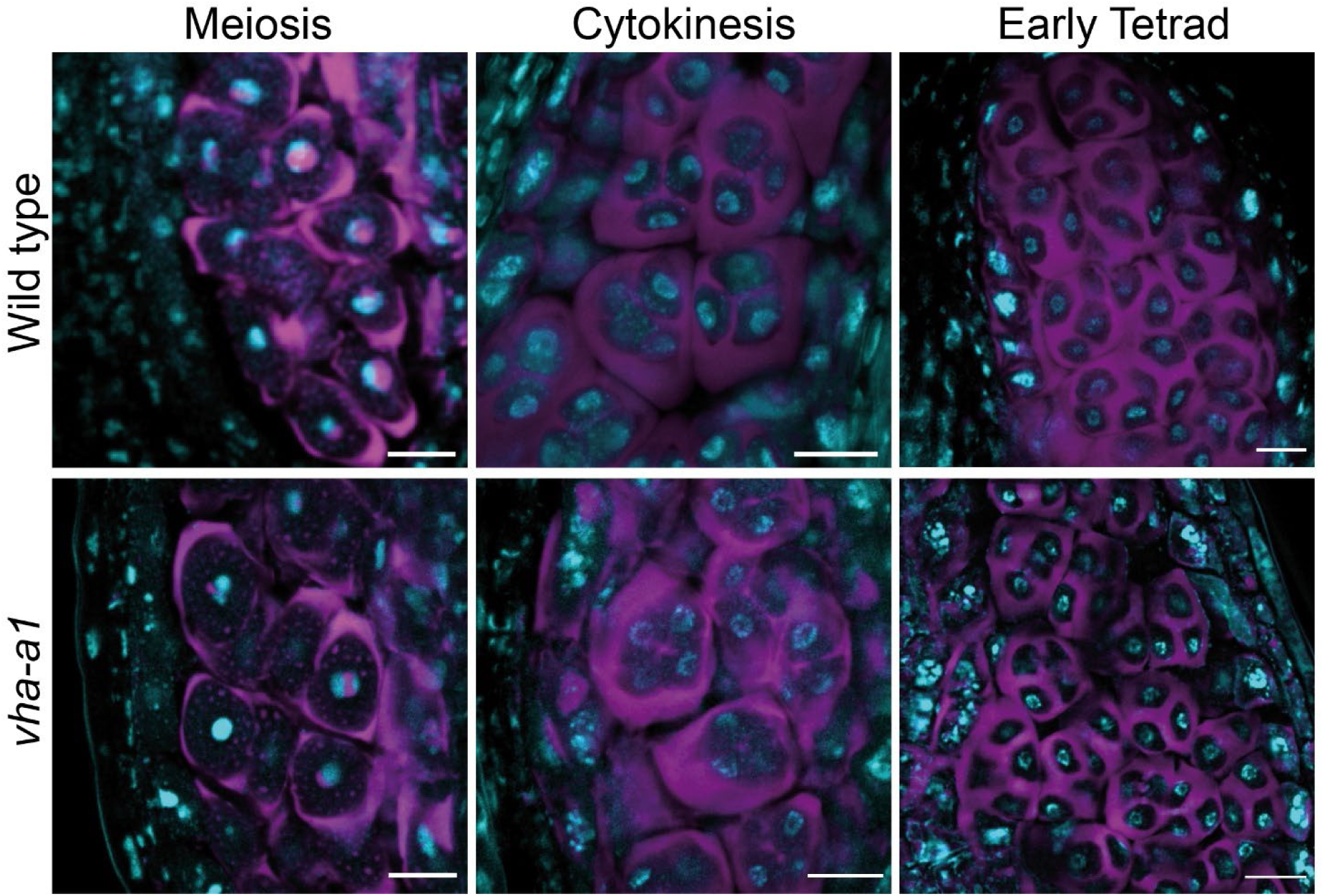
Callose deposition appears normal in *vha-a1* from meiosis through early tetrad. Representative CLSM images of wild type and homozygous *vha-a1* anthers stained with DAPI (cyan) and aniline blue (magenta) at the indicated developmental stages. Aniline blue labels callose surrounding meiocytes and tetrads. No obvious differences in callose-wall appearance or distribution were observed between genotypes at the stages examined. Scale bars, 10 μm.

**Supplemental Figure 7.**
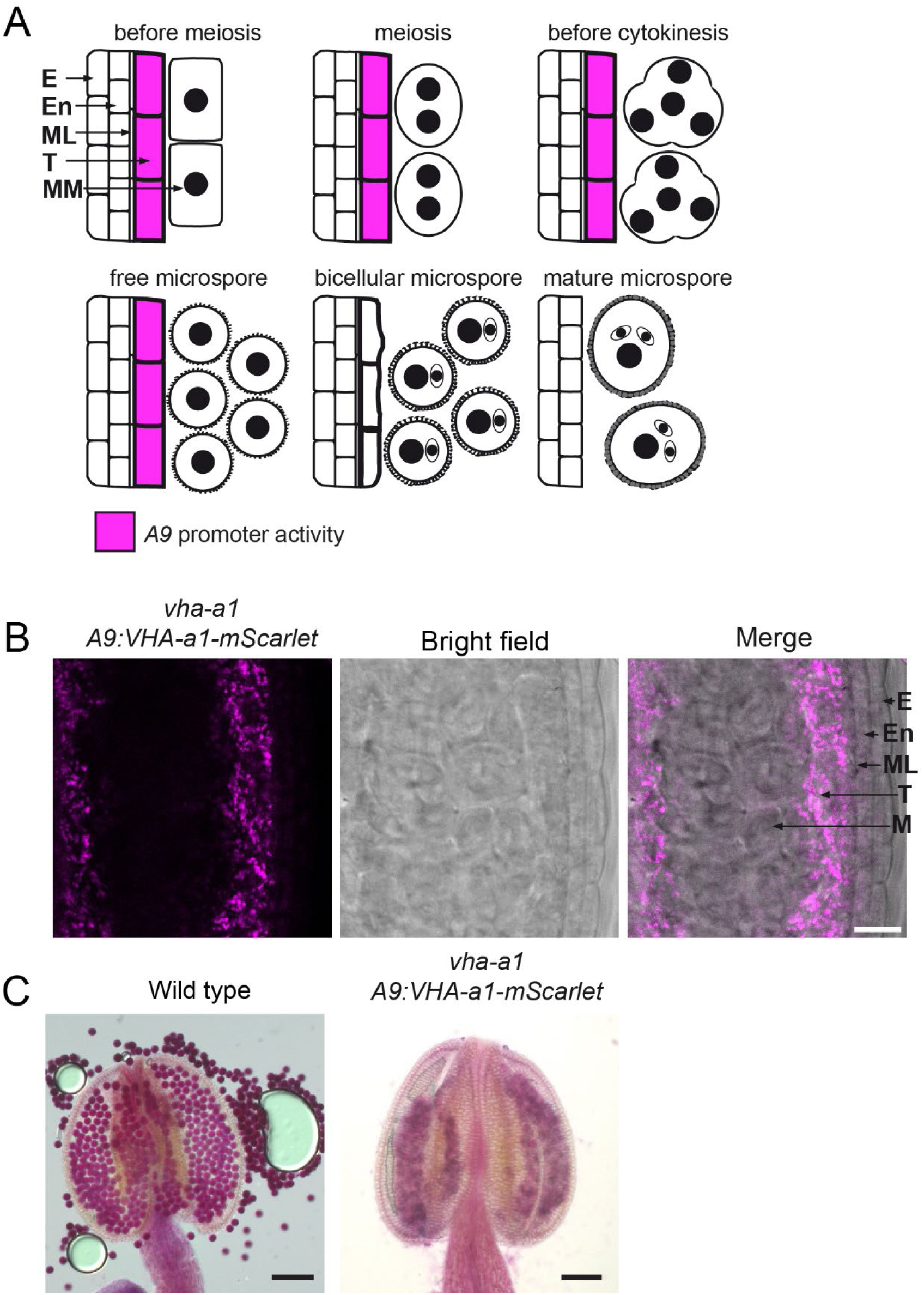
Tapetum-specific expression of *VHA-a1* does not rescue pollen development of *vha-a1*. **(A)** Schematic representation of the spatial and temporal activity of the *A9* promoter during anther development, based on Paul et al. (1992). Magenta indicates promoter activity. E, epidermis; En, endothecium; ML, middle layer; T, tapetum; MM, microspore mother cell; M, microspore. **(B)** Representative fluorescence, bright-field, and merged images of a homozygous *vha-a1* anther expressing VHA-a1-pmScarlet-I under the *A9* promoter. Magenta fluorescence shows expression in the tapetum. Scale bar, 10 μm. **(C)** Alexander-stained anthers from wild type and homozygous *vha-a1* plants expressing *A9:VHA-a1-pmScarlet-I*. Tapetum-specific expression did not restore viable pollen production. Scale bars, 100 μm.

**Supplemental Figure 8.**
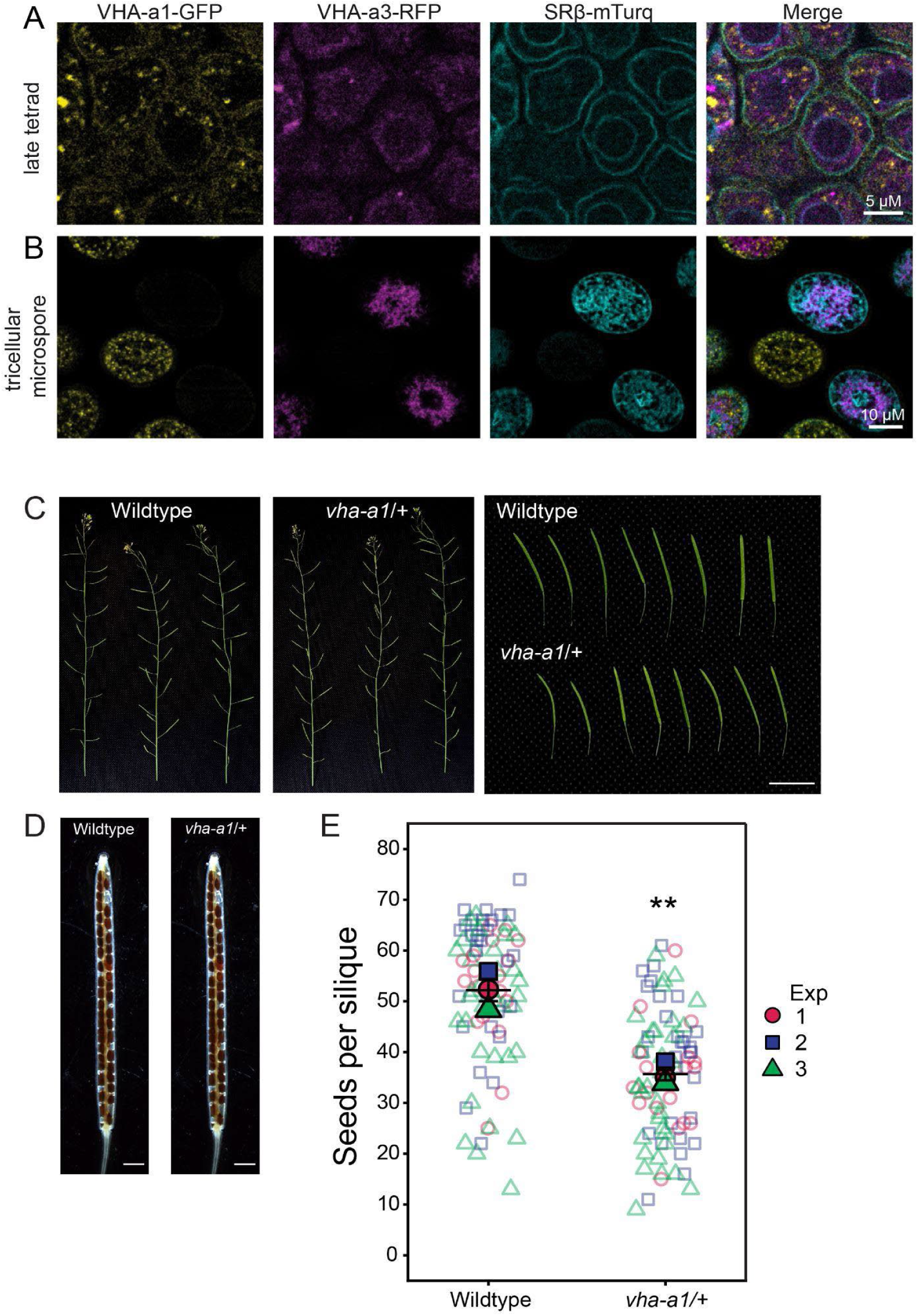
VHA-a1-GFP distribution in segregating pollen and seed set in *vha-a1/+* plants. **(A, B)** Representative CLSM images of cleared anthers from plants segregating for VHA-a1:VHA-a1-GFP, VHA-a3:VHA-a3-RFP, and UBQ10:SRβ-mTurquoise. VHA-a1-GFP (yellow) was detected in all microspores at the late tetrad stage **(A)**, but only in a subset of pollen grains at the tricellular stage **(B)**. VHA-a3-RFP and the endoplasmic reticulum marker SRβ-mTurquoise are shown in magenta and cyan, respectively. Scale bars, 5 μm (A) and 10 μm (B). **(C)** Representative primary inflorescences of mature wild type and heterozygous *vha-a1/+* plants (left and middle panels) and isolated siliques from the corresponding genotypes (right panel). **(D)** Representative cleared siliques from wild type and *vha-a1/+* plants. The fifth, sixth, and seventh siliques from 4-week-old plants were collected, fixed in 4 % paraformaldehyde, and cleared in ClearSeeAlpha for 3 weeks. Scale bars, 100 μm. **(E)** Quantification of seed number per silique. Small, open symbols represent individual siliques, and large, filled symbols indicate the means of three independent experiments. Colors and shapes distinguish experiments. Black horizontal lines indicate the overall mean, and error bars represent ± SEM calculated from the three experiment means. Statistical significance was assessed using a two-tailed paired Student’s t-test on experiment means (n = 3 independent experiments; **, P < 0.01).

**Supplemental Figure 9.**
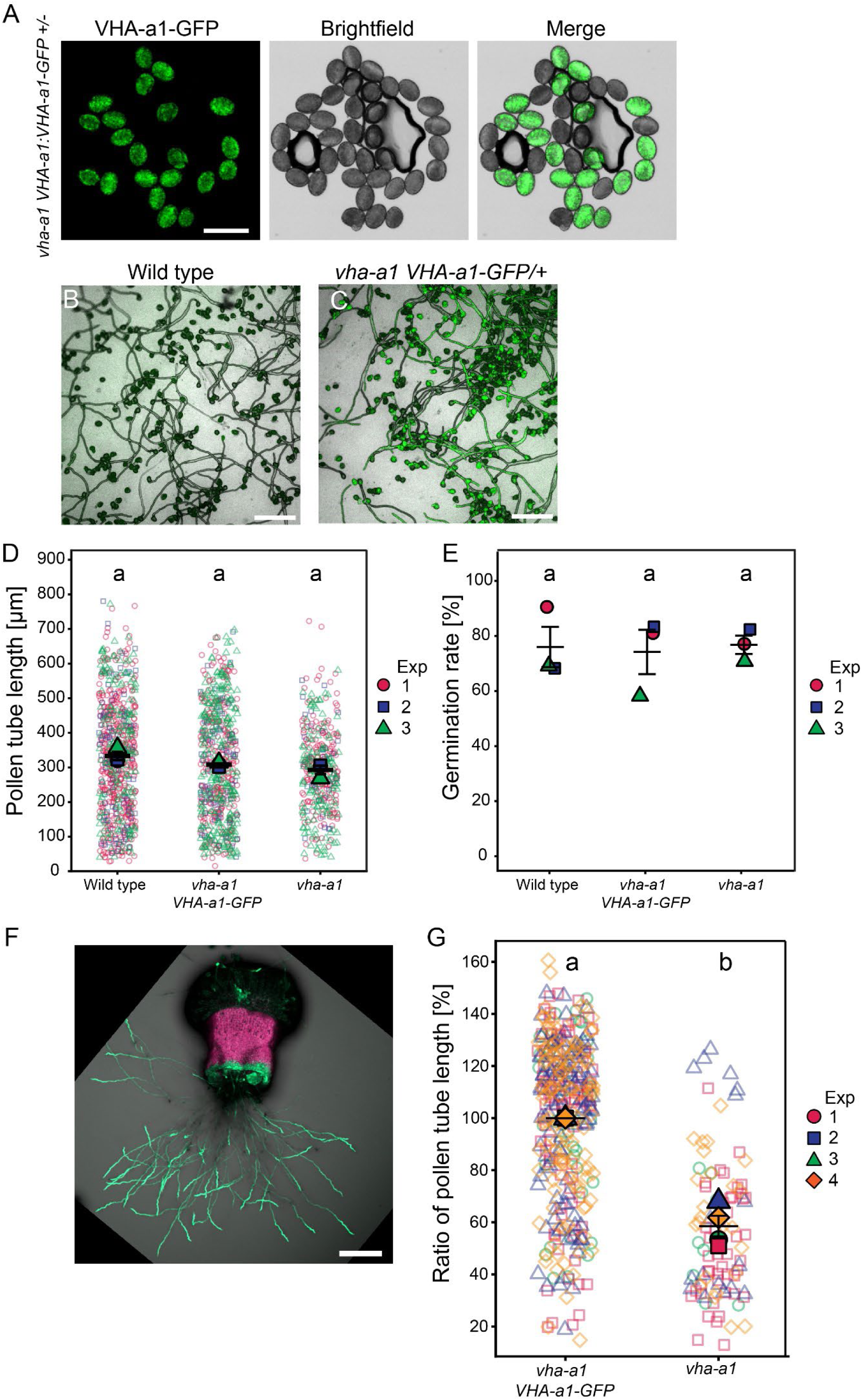
v*h*a*-a1* pollen tubes grow normally in vitro but show impaired growth in a semi-in vivo assay. **(A)** Representative fluorescence, bright-field, and merged images of pollen from homozygous *vha-a1* plants segregating for the complementing *VHA-a1:VHA-a1-GFP* transgene. Plants produce equal proportions of GFP-positive, complemented pollen and GFP-negative, non-complemented *vha-a1* pollen. Scale bar, 50 μm. **(B, C)** Representative merged fluorescence and bright-field images of wild type pollen **(B)** and pollen from the segregating complementation line, following 4 h of *in vitro* germination in the dark. Scale bars, 200 μm. **(D)** *In vitro* pollen-tube lengths of wild type, *vha-a1 VHA-a1-GFP* and *vha-a1* pollen measured in three independent experiments (n > 370 pollen tubes per genotype). No significant genotype effect was detected (randomized-block ANOVA, F (2, 4) = 2.735, p = 0.178). **(E)** *In vitro* pollen germination rates of the indicated genotypes across three independent experiments. No significant differences were detected (randomized-block ANOVA, F (2, 4) = 0.0648, p = 0.9383). (**F**) Representative image of the *semi-in* vivo pollen-tube growth assay, showing bright-field (grayscale), autofluorescence (magenta), and GFP fluorescence (green). Scale bar, 200 μm. **(G)** Lengths of complemented and non-complemented *vha-a1* pollen tubes in the semi-in vivo assay. Tube lengths were measured from the cut end of the style to the tube tip and normalized to the mean length of complemented tubes within each experiment, which was set to 100%. Data are from four independent experiments. Different letters indicate a significant difference between genotypes (two-tailed paired Student’s t-test on experiment means, P = 0.00183). **(D, E, G)** Colors and shapes distinguish independent experiments. Small, open symbols represent individual pollen-tube measurements in (D) and (G); large, filled symbols represent experiment means in all three panels. Black horizontal lines indicate the overall mean, and error bars represent ± SEM calculated from experiment means (n = 3 for D and E; n = 4 for G). Different letters indicate a significant difference (P < 0.05).

**Supplemental Figure 10.**
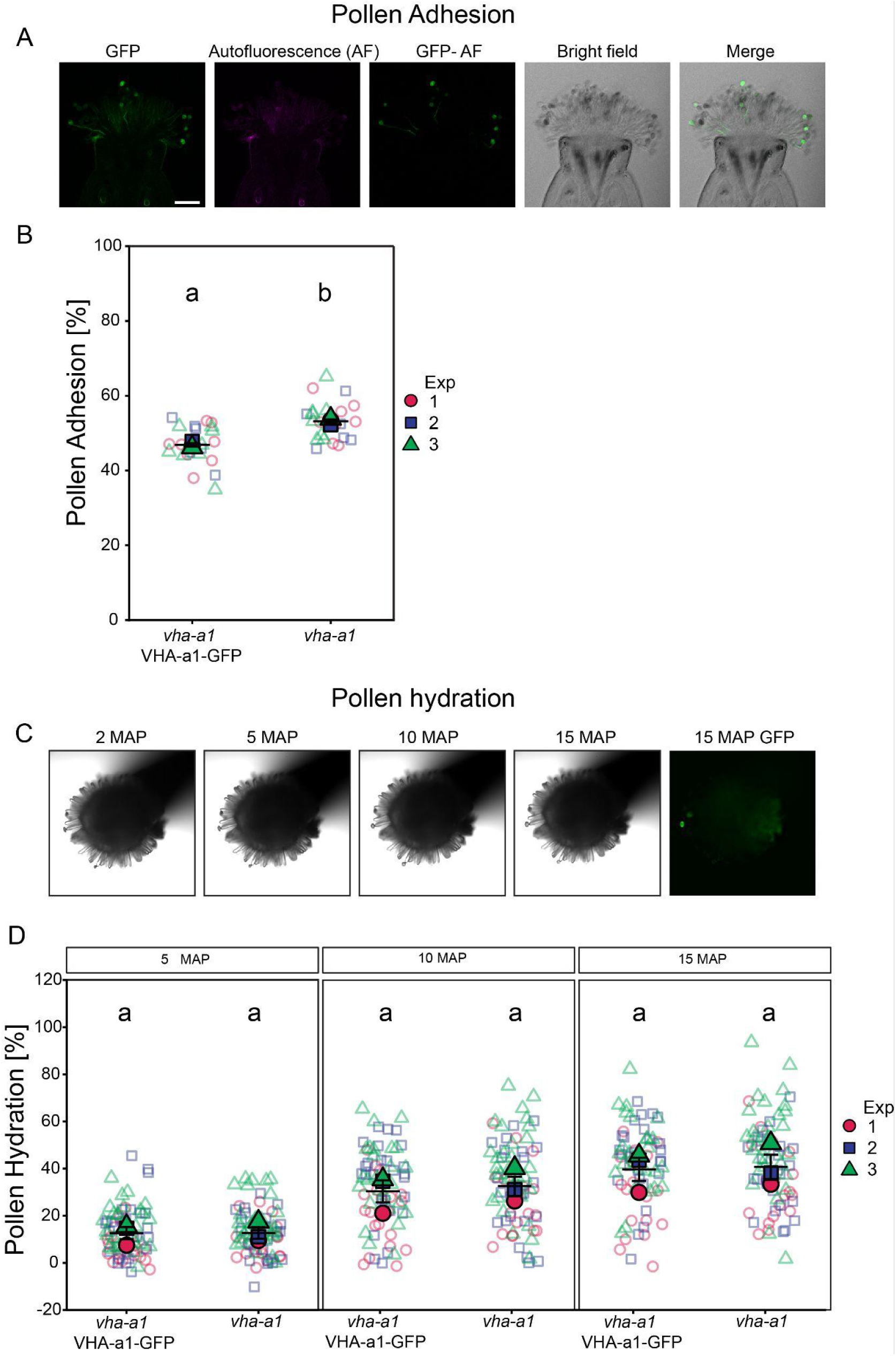
Pollen adhesion and hydration are not affected in vha-a1. (**A**) Pollen Adhesion Assay of *vha-a1* VHA-a1-GFP (+/-) pollen on emasculated Wild type pistils. Pistils were pollinated, harvested after 30-40 min and placed in H2O containing tubes. After vigorous shaking, pistils were fixed and cleared using ClearSeeAlpha for 5-7 days. Confocal laser scanning microscopy (CLSM) was then performed to visualise and distinguish between complemented mutant pollen and mutant pollen. Scale bar = 100 μm. (**B**) Data of 3 independent experiments are shown with n = 23 pistils. Statistical significance was determined using a two-tailed paired Student’s t-test on experiment means (n = 3, p = 0.0221). Different letters indicate a significant difference (p < 0.05). (**C**) Pollen hydration assay of vha-a1 VHA-a1-GFP (+/-) pollen on emasculated Wild type pistils. Scale bar represents 200 μm. GFP = Green Fluorescent Protein, MAP = Minutes After Pollination. (**D**) Percentage change in pollen diameter of VHA-a1-GFP vha-a1 and vha-a1 pollen at 5, 10 and 15 MAP. Pollen diameter was measured at 2, 5, 10 and 15 MAP (Minutes after Pollination) and the increase in diameter was quantified in reference to 2 MAP. Data of 3 independent experiments are shown with n = 16 pistils. Statistical comparisons between genotypes were performed separately at each timepoint using two-tailed paired Student’s t-tests, with Holm correction for multiple comparisons. Different letters indicate statistically significant differences between genotypes within each timepoint (p < 0.05). **SuperPlot representation (B and D):**Small open symbols represent individual measurements, and large filled symbols indicate the means of three independent experiments. Black horizontal lines and whiskers indicate the overall mean ± SEM calculated from experiment means.

**Supplemental Figure 11.**
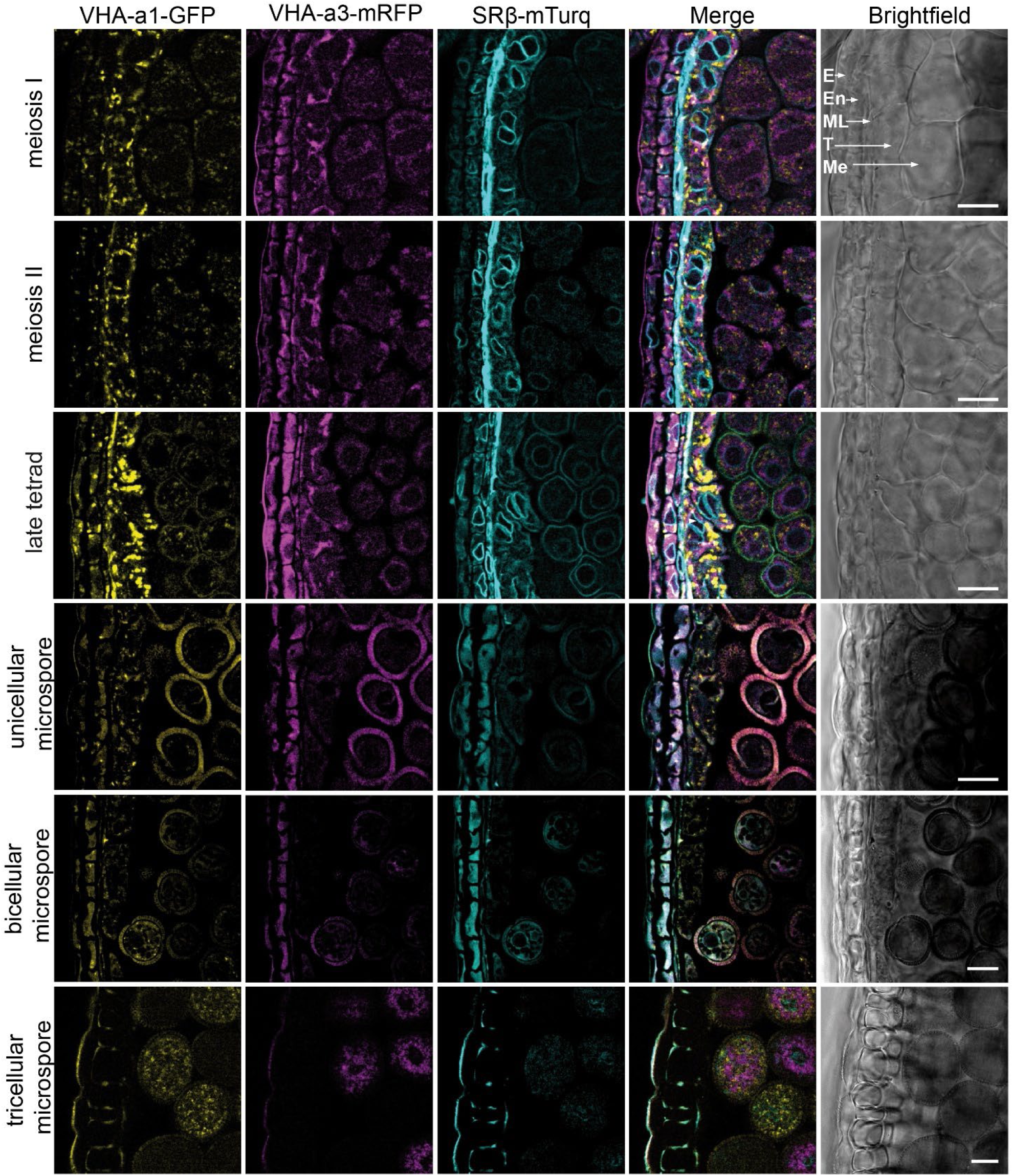
VHA-a1-GFP and VHA-a3-RFP are both present at all stages of pollen development. Anthers were harvested from F1 plants segregating for VHA-a1:VHA-a1-GFP, VHA-a3:VHA-a3-RFP and UBQ10:SRβ-mTurquoise. CLSM analysis was performed using cleared anthers of developmental stages from meiosis to the tricellular microspore stage. E, epidermis; En, endothecium; ML, middle layer; T, tapetum; Me, meiocyte; M, microspore; scale bars = 10 μm.

**Supplemental Figure 12.**
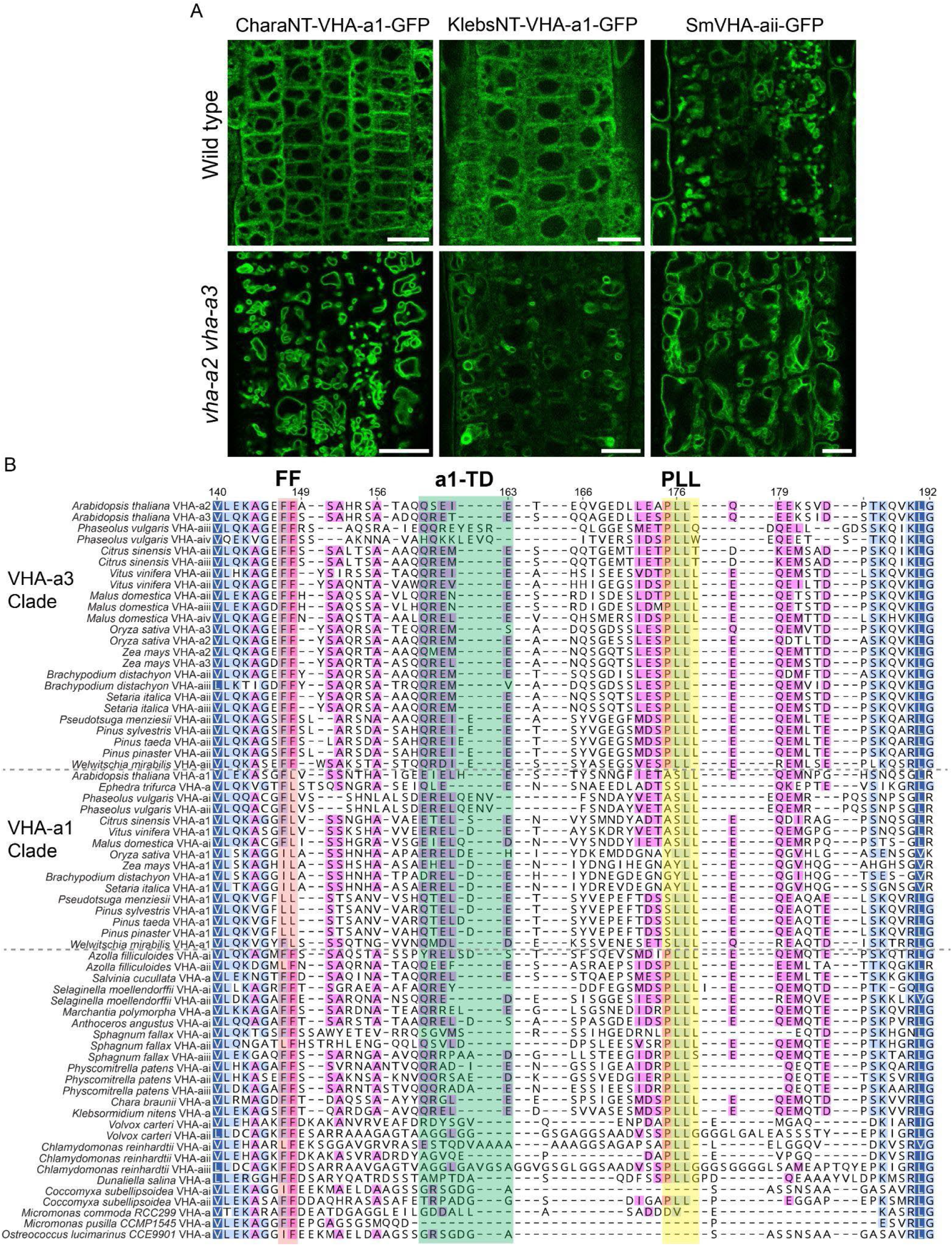
PLL and FF motifs are conserved in the VHA-a3 clade and basal plants. (**A**) Basal plant VHA-a isoform Chimeras only contain the PLL motif and predominately localize to the tonoplast especially in the *vha-a2 vha-a3* double mutant where there is reduced competition to leave the ER. *Chara braunii* (219 aa) and *Klebsormidium nitens* (236 aa) N-terminal sequences were used to replace the N-terminus of VHA-a1. *Selaginella moellendorffii VHA-aii* full sequence localizes the V-ATPase to the tonoplast in wild type and *vha-a2 vha-a3*. Root tips of 6-day-old Arabidopsis seedlings were analyzed by CLSM. Scale bars = 15µm. (**B**) Multiple sequence alignment of N-terminal sequences of representative VHA-a proteins from the VHA-a1 and VHA-a3 clades, basal plants and algae. The sequence numbers are in reference to the A. thaliana VHA-a3 sequence. Residues highlighted in dark blue, light blue and pink are 100%, 80-100% and 60-80% similar respectively. Un-highlighted residues are less than 60% similar. The alignment is restricted to the area containing the FF and PLL domain in the VHA-a3 clade. The a1-TD is also located in the same region in the VHA-a1 clade.

**Supplemental Figure 13.**
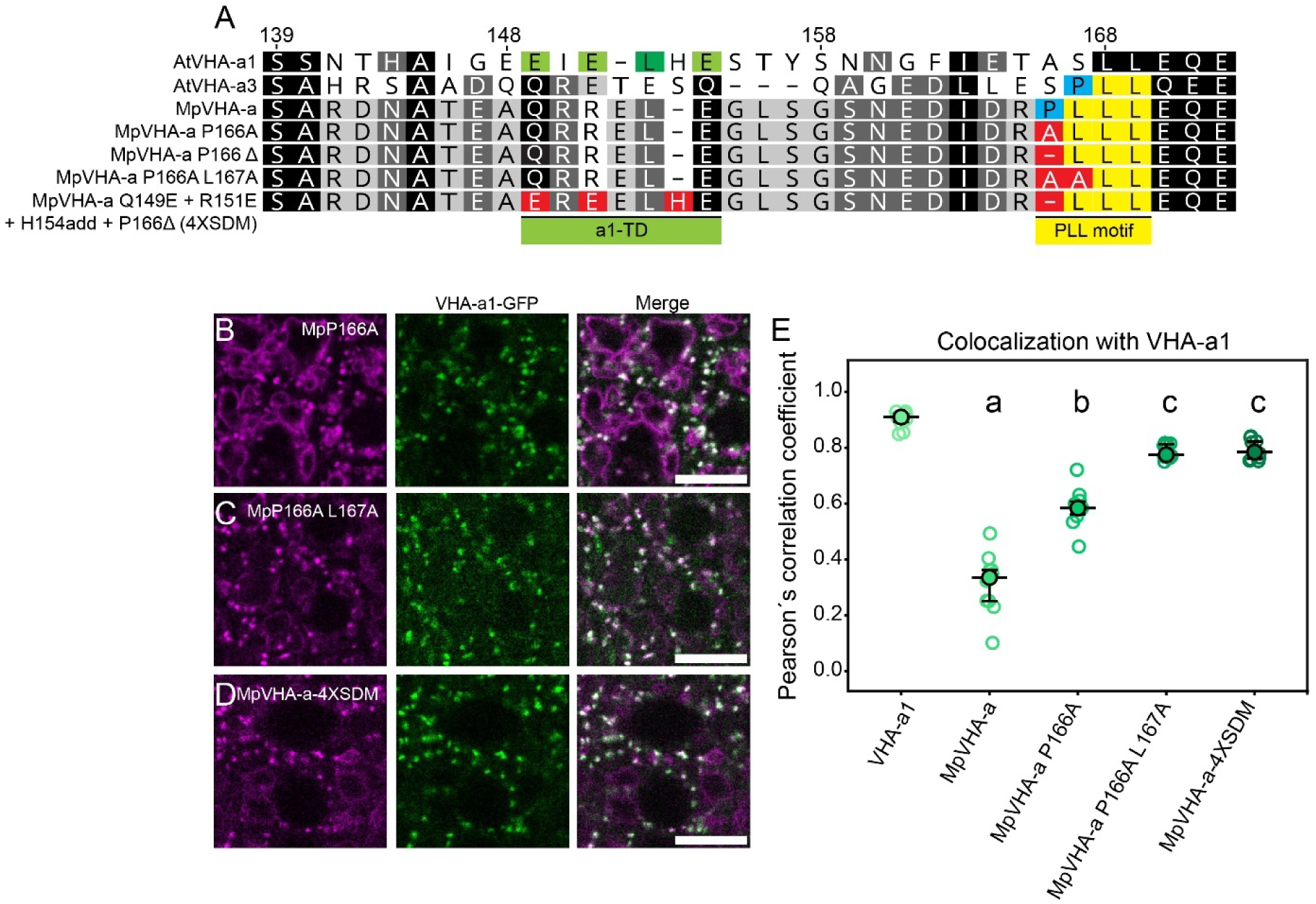
Mutation of the PLL motif in MpVHA-a causes mislocalization to the TGN/EE. (**A**) An alignment of VHA-a1, VHA-a3, MpVHA-a and mutated MpVHA-a sequences. The PLL motif is present in VHA-a3 and MpVHA-a sequences. MpVHA-a has an extra Leucine. Site-directed mutagenesis was used to exchange or introduce codons to MpVHA-a. Conserved residues of the a1-TD are highlighted in green, the PLL motif is marked in blue and yellow and mutated residues in MpVHA-a are colored red. Multiple sequence alignment was carried out using Clustal Omega (Madeira et al., 2022). The sequence numbers are in reference to the VHA-a1 sequence. Root tips of 6 day old A. thaliana wild type seedlings were analyzed by CLSM. (**B**) Mutation of a single proline residue leads to partial colocalization of MpVHA-a P166A-PmScarlet-I with VHA-a1-GFP at the TGN/EE. This marks a clear shift in localization compared to wild type MpVHA-a which is predominantly found at the tonoplast. (**C and D**) The TGN/EE retention effect was not enhanced in MpVHA-a P166A L167A-PmScarlet-I and MpVHA-a Q149E R151E H154add P166Δ-mCherry. Scale bars = 15 µm. (**E**) MpVHA-a P166Δ-mCherry expressed under proMpSYP2 localizes to the TGN only in Marchantia thallus cells. Colocalization was done with the TGN marker MpSYP4. Scale bars = 15. (**F**) Colocalization analysis with VHA-a1-GFP was performed. Pearson’s coefficients were calculated. Individual data points are shown, with horizontal lines indicating the median. Statistical comparisons among the four MpVHA-a constructs were performed using Welch’s one-way ANOVA followed by Games–Howell multiple-comparisons tests. Different letters indicate significant differences (p < 0.05), whereas groups sharing a letter are not significantly different.

**Supplemental Figure 14.**
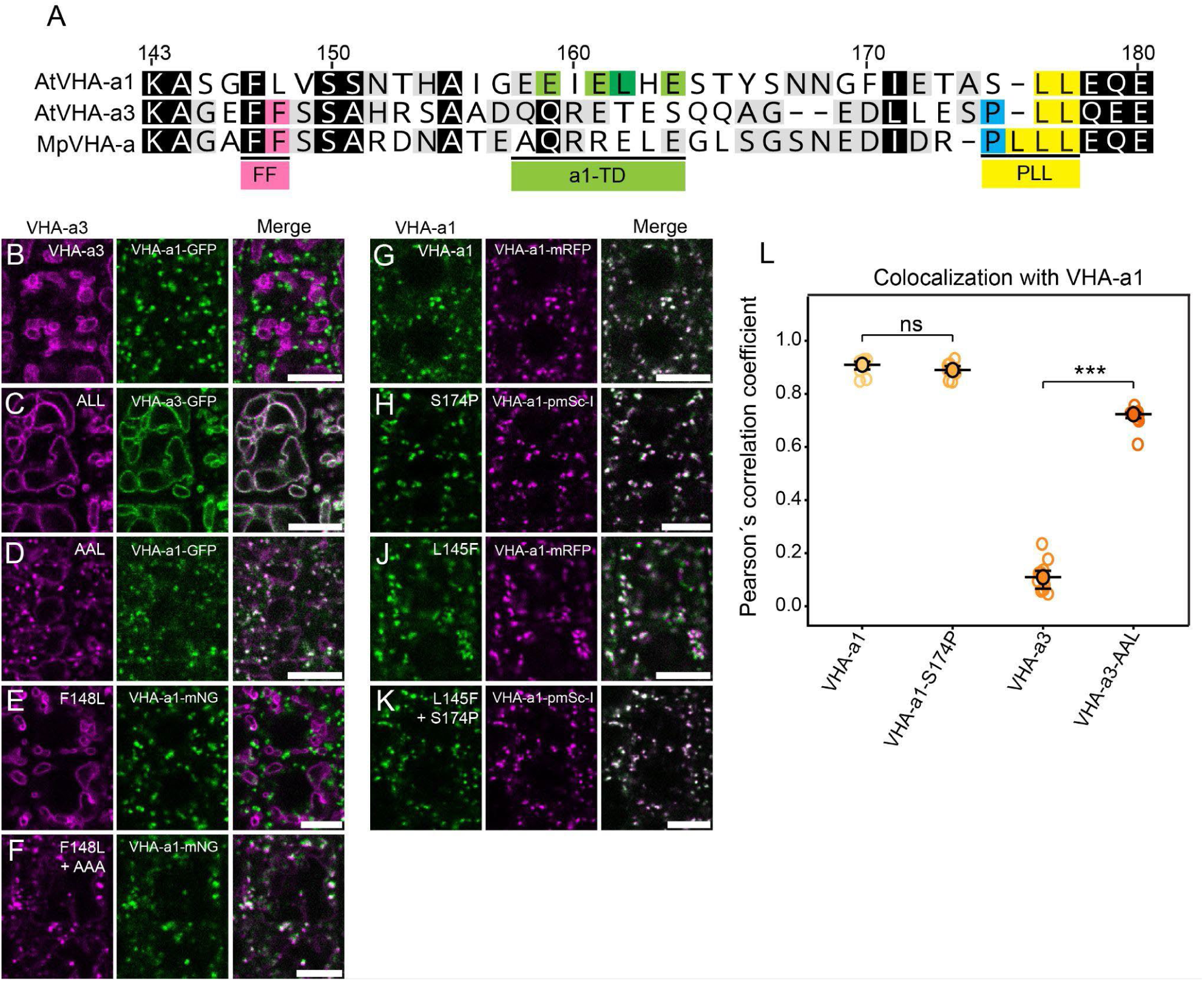
Removing the FF motif from VHA-a3 or introducing it into VHA-a1 does not alter localization. **(A)** An alignment of VHA-a1, VHA-a3 and MpVHA-a. The PLL motif is present in VHA-a3 and MpVHA-a sequences. MpVHA-a has an extra Leucine. Site-directed mutagenesis was used to exchange or introduce codons. Conserved residues of the a1-TD are highlighted in green, the PLL motif is marked in blue and yellow and the FF motif in pink. Multiple sequence alignment was carried out using Clustal Omega (Madeira et al., 2022). The sequence numbers are in reference to the VHA-a3 sequence. Root tips of 6 days old A. thaliana wild type seedlings were analyzed by CLSM. (**B**) VHA-a3 is not visible at the TGN/EE. (**C**) Mutation of a single proline residue in VHA-a3 does not lead to mislocalization to the TGN/EE. (**D**) Mutation of the proline and adjacent leucine leads to partial colocalization with VHA-a1-GFP at the TGN/EE. (**E**) Mutation of a F148 in VHA-a3 does not lead to mislocalization to the TGN/EE. (**F**) The TGN/EE retention effect was not enhanced in VHA-a3-F148L + AAA-PmScarlet-I. Scale bars = 15 µm. (**G**) VHA-a1-GFP colocalizes with VHA-a1-mRFP. (**H,J**) Introduction of the PLL and FF motif separately into VHA-a1 through S174P and L145 mutations, respectively does not alter the localization of VHA-a1 (**K**) Reinstating both motifs into VHA-a1 also does not alter the localization of VHA-a1. (**L**) Colocalization analysis of VHA-a isoforms and trafficking variants. Colocalization was quantified using Pearson’s correlation coefficients. Individual measurements are shown as hollow circles, filled circles and horizontal black lines indicate the median, and vertical whiskers represent the interquartile range (25th–75th percentiles). Statistical comparisons were performed using two-sided Mann–Whitney U tests with Holm correction for the two predefined comparisons: VHA-a1 versus VHA-a1-S174P and VHA-a3 versus VHA-a3-AAL. Significant differences are indicated by asterisks (ns = not significant, α = 0.05, * p < 0.05, ** p < 0.01, *** p < 0.001). *n* = 10 independent observations per construct.

**Supplemental Figure 15.**
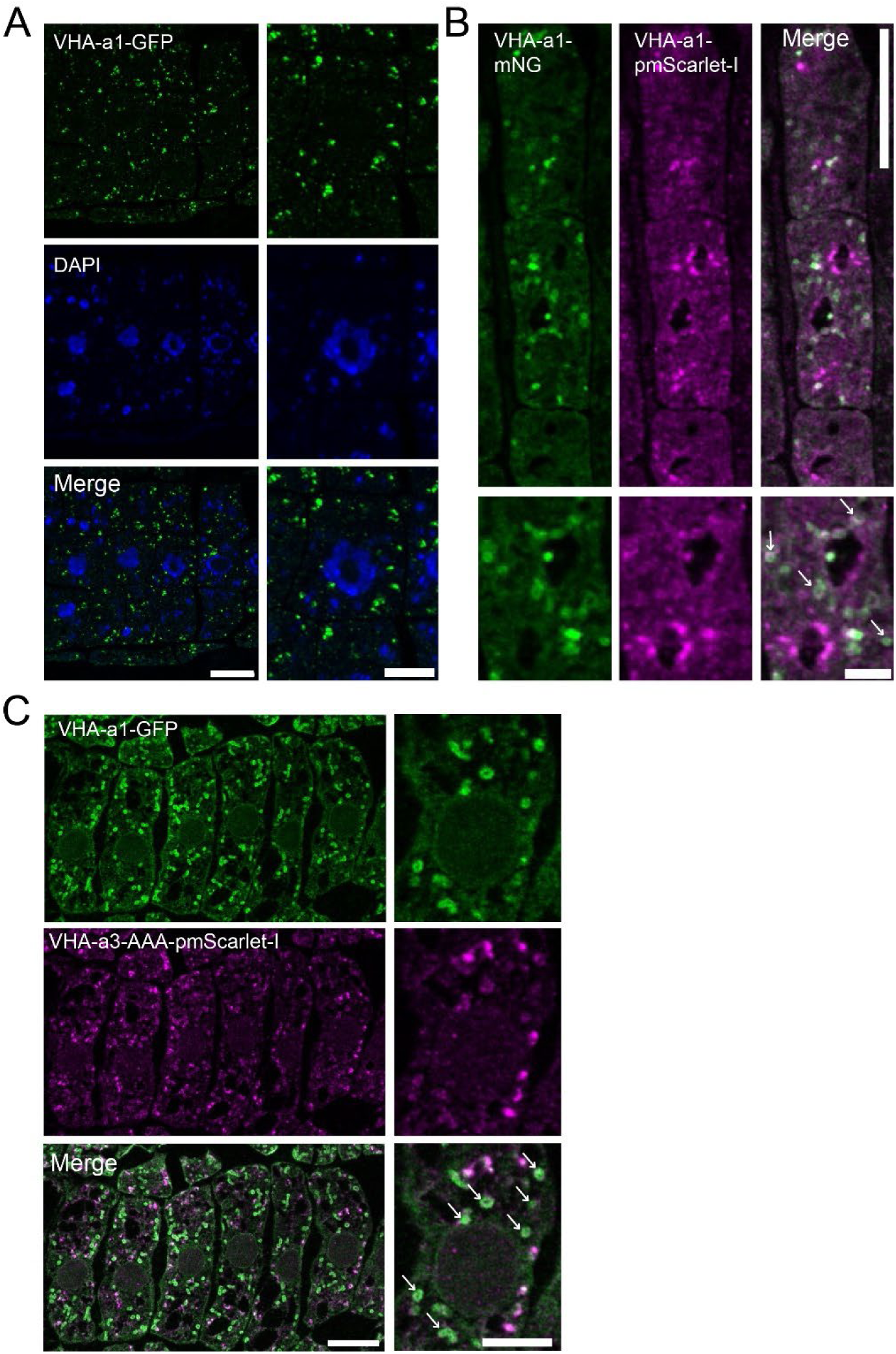
Coexpression of TGN/EE localized proteins can alter their subcellular localization. (**A**) Confocal microscopy of VHA-a1-GFP (green) in fixed *Arabidopsis* root cells. Nuclei were counterstained with DAPI (blue). Scale bars, 10 µm. Images on the right show magnified views of the corresponding regions. Scale bars, 5 µm. (**B**) Confocal microscopy of *Arabidopsis* root cells coexpressing VHA-a1-mNG (green) and VHA-a1-pmScarlet-I (magenta). Merged images show overlapping fluorescence signals. Scale bars, 10 µm. Lower panels show magnified views. Arrows indicate ring structures characteristic of Golgi. Scale bars, 2 µm. (**C**) Confocal microscopy of root cells coexpressing VHA-a1-GFP (green) and VHA-a3-AAA-pmScarlet-I (magenta). Scale bars, 10 µm. Images on the right show magnified views. Arrows indicate ring structures characteristic of Golgi. Scale bars, 2 µm.

**Supplemental Figure 16.**
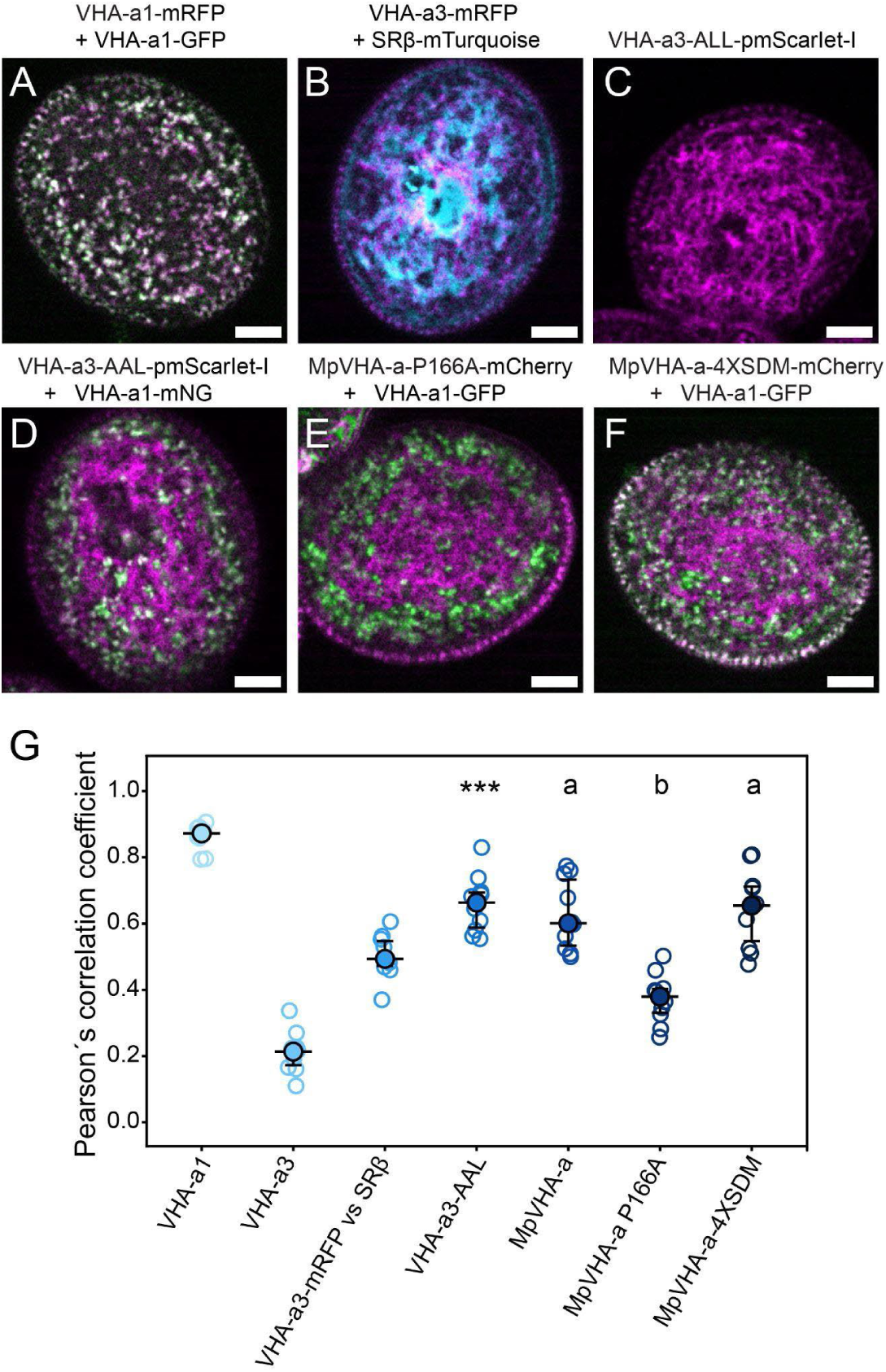
Disruption of the PLL motif in MpVHA-a does not increase colocalization with VHA-a1 in pollen. Pollen grains from stage13-14 (Smyth et al 1990) flowers were harvested and analyzed by CLSM. **(A,B)** VHA-a3-mRFP has a low degree of colocalization with VHA-a1-GFP and SRß-mTurquoise. **(C)** VHA-a3-ALL-pmScarlet-I localizes to the tonoplast only. (**D**) Mutation of the proline and one leucine in VHA-a3 causes a partial mislocalization to the TGN/EE and increased colocalization with VHA-a1-GFP. (**E, F**) Mutation of the proline residue within the PLL motif (MpVHA-a P166A-mCherry) or reintroduction of the a1-TD (MpVHA-a 4XSDM-mCherry) does not enhance colocalization with VHA-a1-GFP at the TGN/EE. Scale bars = 5 µm. **(G)** Colocalization was quantified using Pearson’s correlation coefficients. Individual measurements are shown as hollow circles, filled circles and horizontal black lines indicate the median, and vertical whiskers represent the interquartile range (25th–75th percentiles). Statistical comparisons were performed between VHA-a3 and VHA-a3-AAL using a two-sided Mann–Whitney U test, and separately among the three MpVHA-a constructs using Welch’s one-way ANOVA followed by Games–Howell multiple-comparisons tests. Asterisks indicate significance for the VHA-a3 comparison (*p* < 0.05, \**p* < 0.01, \*\**p* < 0.001, \*\*\**p* < 0.0001; ns, not significant). Different letters indicate significant differences among the MpVHA-a constructs (*p* < 0.05); groups sharing a letter are not significantly different. VHA-a1 and VHA-a3-mRFP versus SRβ were excluded from statistical comparisons. *n* = 10 independent observations per construct.

**Supplemental Figure 17.**
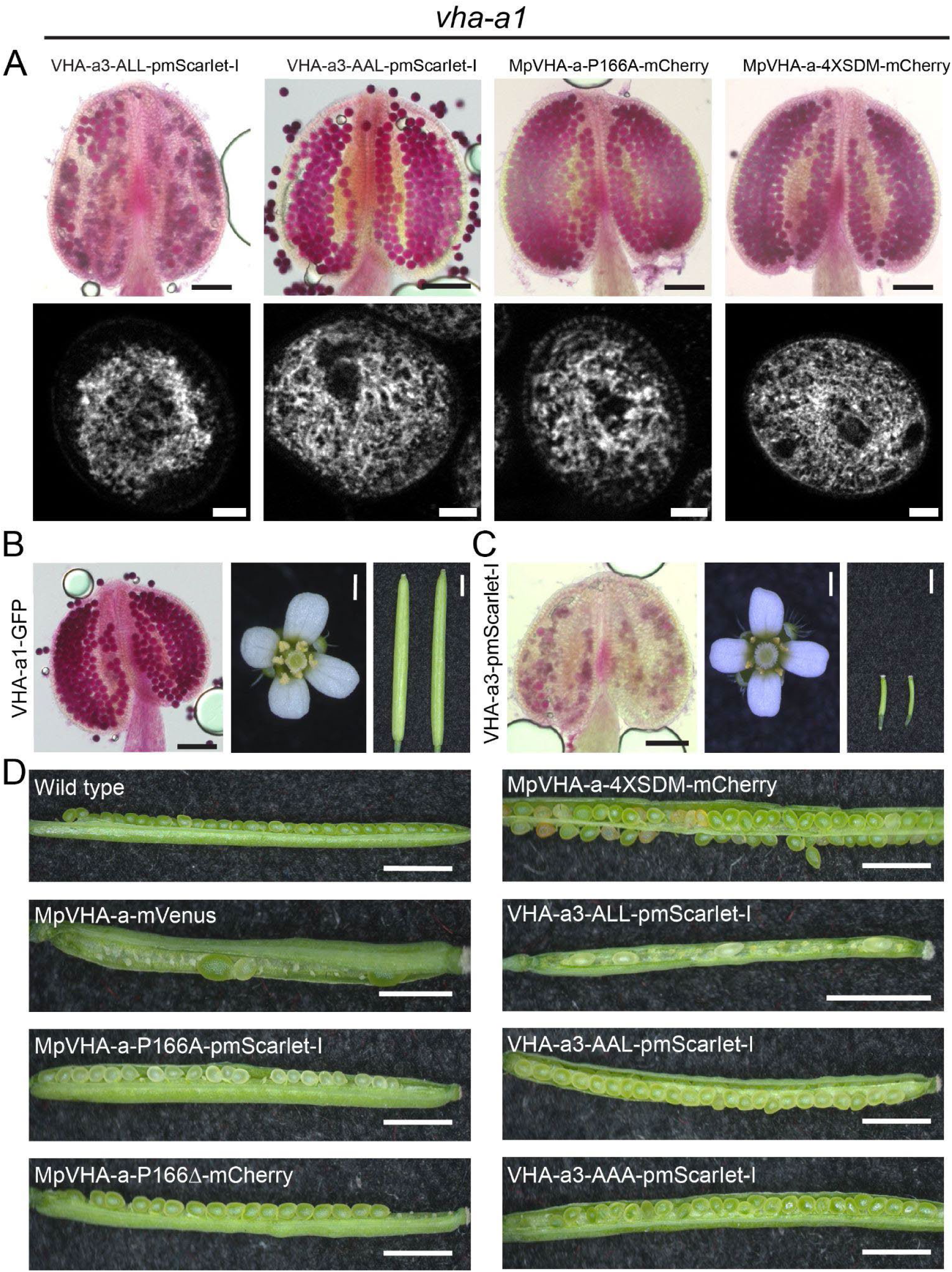
Partial redirection of MpVHA-a and VHA-a3 to the TGN/EE complements *vha-a1* pollen and fertility defects. **(A)** Upper panels show Alexander staining of representative anthers and pollen grains from *vha-a1* plants expressing VHA-a3-ALL-pmScarlet-I, VHA-a3-AAL-pmScarlet-I, MpVHA-a-P166A-mCherry and MpVHA-a-4XSDM-mCherry. Lower panels show fluorescence of the corresponding fusion proteins in mature pollen grains. **(B)** VHA-a1-GFP expression in vha-a1 restores pollen viability and siliques to wild type levels. **(C)** Alexander staining shows that VHA-a3-pmScarlet-I expression in vha-a1 results in very few viable pollen grains. However, no extended siliques were found. **(D)** Opened siliques from wild type and *vha-a1* plants expressing the indicated MpVHA-a-mVenus, MpVHA-a-P166A-pmScarlet-I, MpVHA-a-P166Δ-mCherry, MpVHA-a-4XSDM-mCherry, VHA-a3-ALL-pmScarlet-I, VHA-a3-AAL-pmScarlet-I and VHA-a3-AAA-pmScarlet-I show varying degrees of restoration of silique development and seed set. Scale bars = 2mm.

**Supplemental Figure 18.**
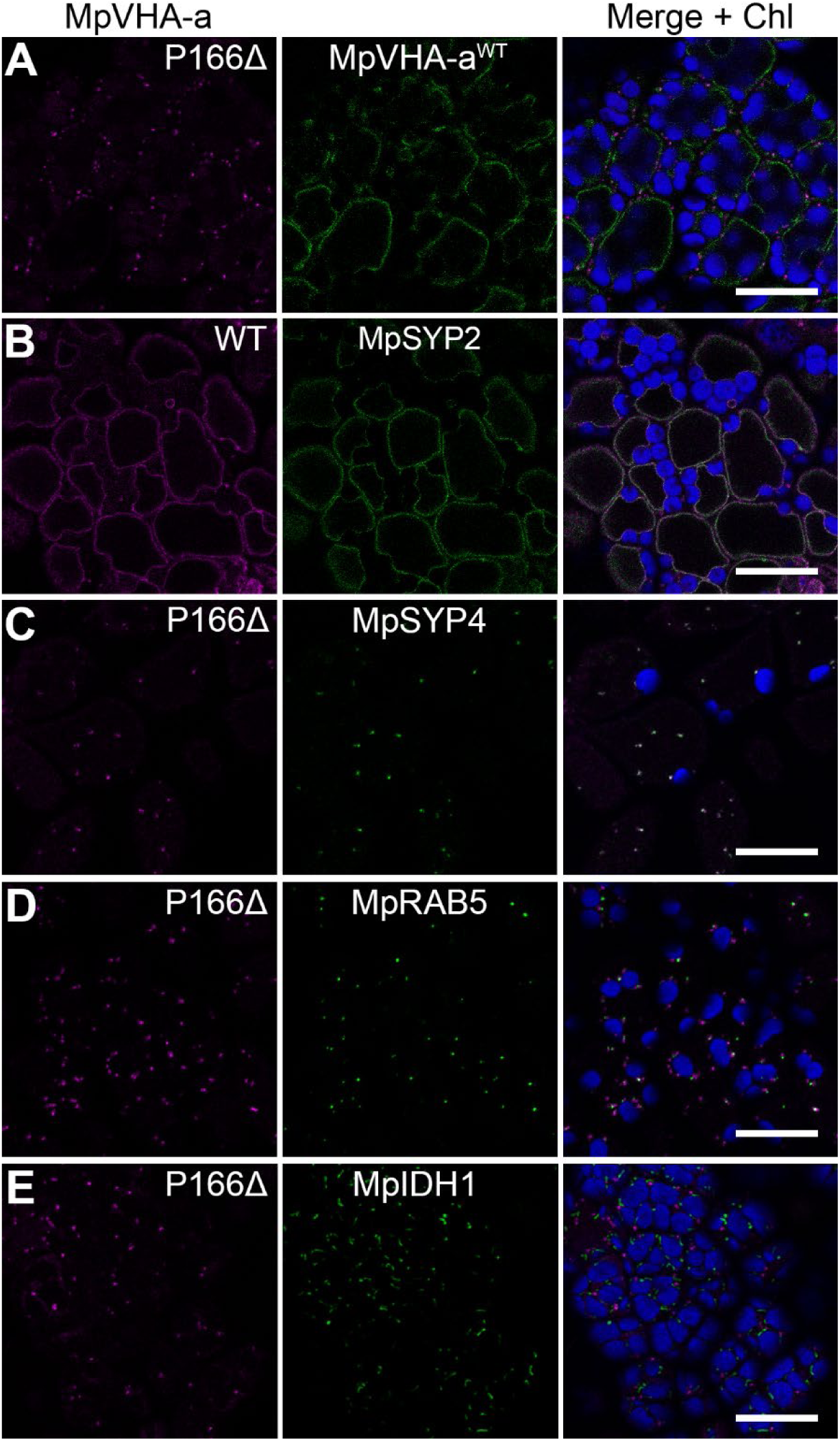
MpVHA-a-mCherry localization in *M*. *polymorpha*. Single confocal images of *M*. *polymorpha* thallus cells expressing MpVHA-aP166Δ-mCherry and MpVHA-aWT-mCitrine (**A**), MpVHA-aWT-mCherry and mCitrine-MpSYP2 (tonoplast, **B**), MpVHA-aP166Δ-mCherry and mCitrine-MpSYP4 (TGN, **C**), MpVHA-aP166Δ-mCherry and mCitrine-MpRAB5 (MVB, **D**), or MpVHA-aP166Δ-mCherry and MpIDH1-mCitrine (mitochondrion, **E**). Magenta, green, and blue pseudo-colors indicate fluorescence from mCherry, mCitrine, and chlorophyll, respectively. Scale bars = 20 μm.

**Supplemental Figure 19:**
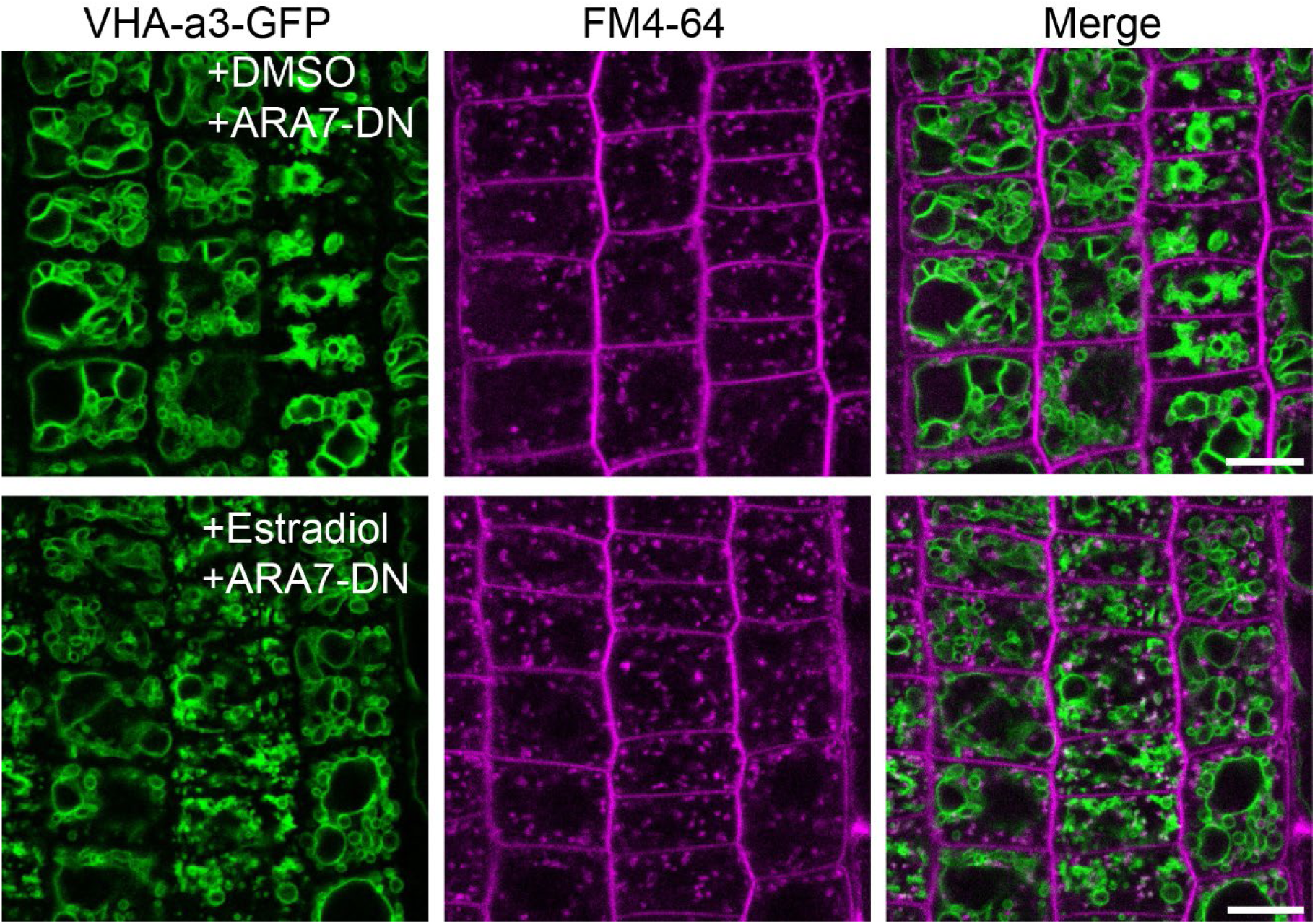
VHA-a3-GFP accumulates at the TGN/EE in the presence of the dominant-negative form of ARA7 (ARA7S24N) VHA-a3-GFP localizes to the tonoplast in the DMSO control. After treatment with 60 μM estradiol for 6 hr and 20 min labelling with FM4-64, VHA-a3-GFP is found at the tonoplast and in punctae that colocalize with FM4-64. Scale bars= 10 μm

**Supplemental Figure 20.**
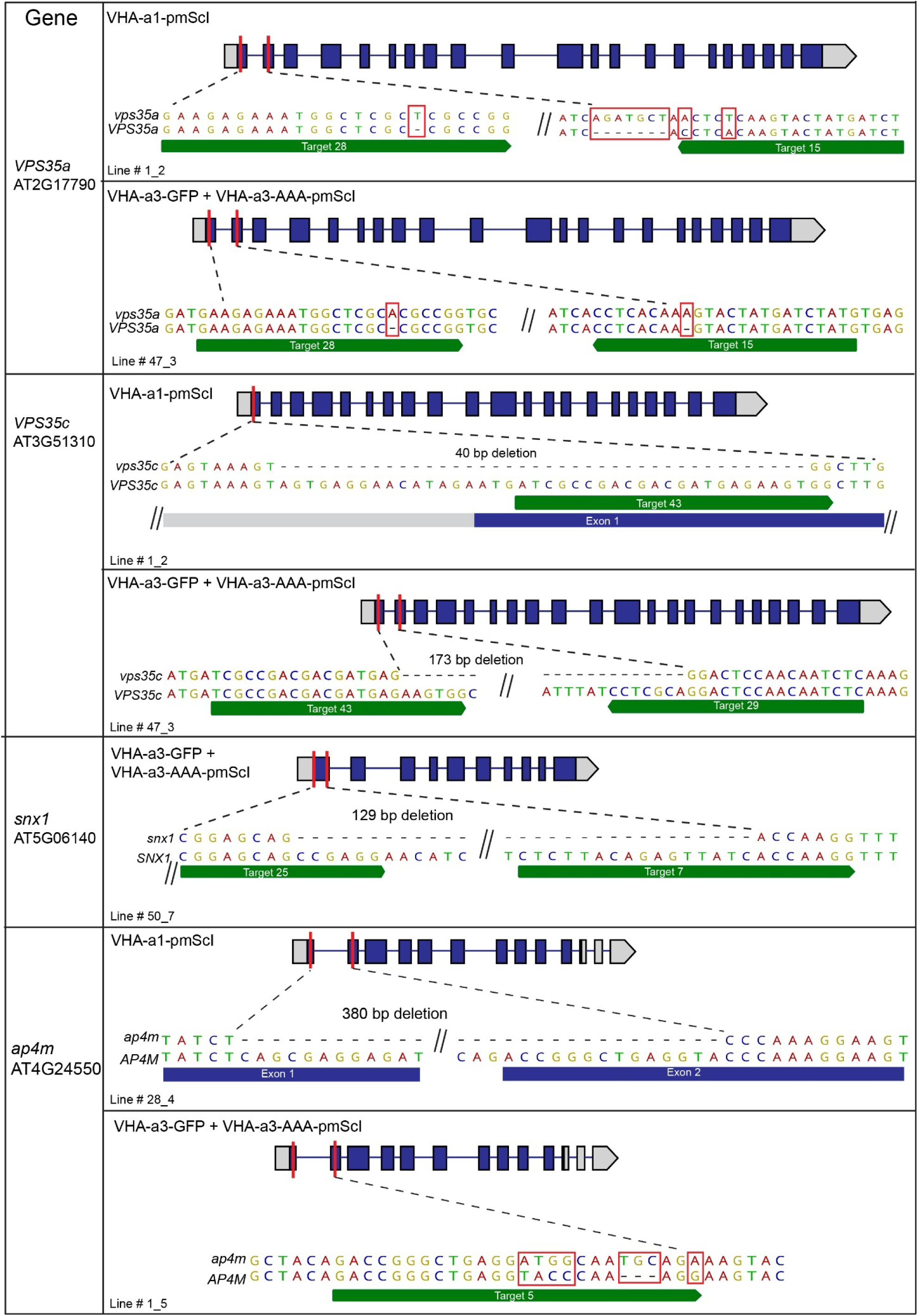
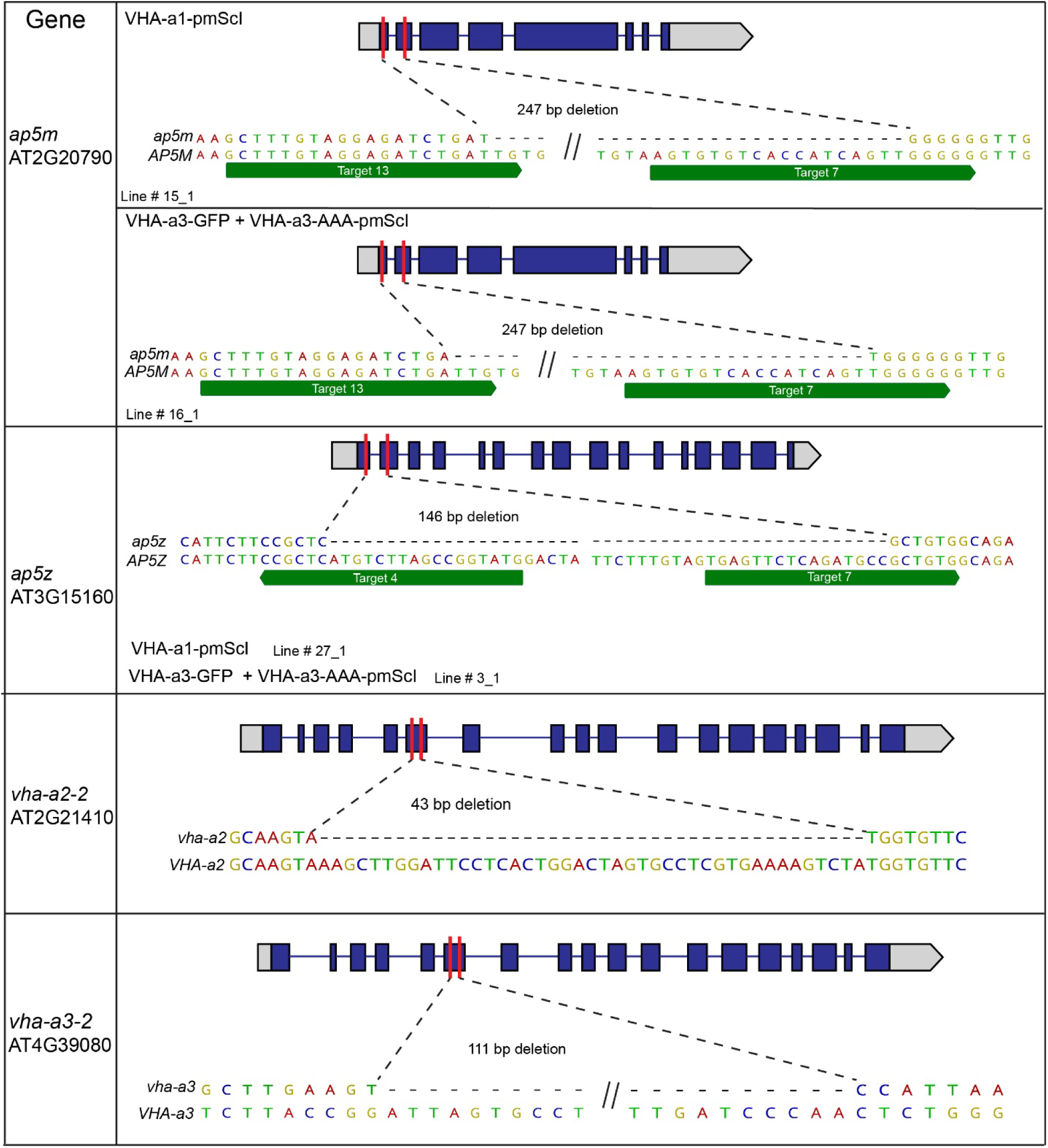
Schematic representation of CRISPR/iCas9-induced mutations. Schematic representations of the gene structures and the corresponding CRISPR/Cas9-induced mutations in lines expressing VHA-a1-pmScarlet-l or coexpressing VHA-a3-GFP and VHA-a3-AAA-pmScarlet-l. Coding regions are shown as blue boxes, untranslated regions as gray boxes and introns as connecting lines. Red vertical lines indicate the positions of the sgRNA target sites, and green arrows indicate the target sequences and their orientation. Alignments of mutant and wild type genomic sequences show the positions of insertions, deletions and nucleotide substitutions. Small sequence alterations are highlighted by red boxes, whereas deleted nucleotides are indicated by dashes. The sizes of larger deletions are indicated in base pairs (bp). Double slashes indicate omitted sequence regions.

**Supplemental Figure 21.**
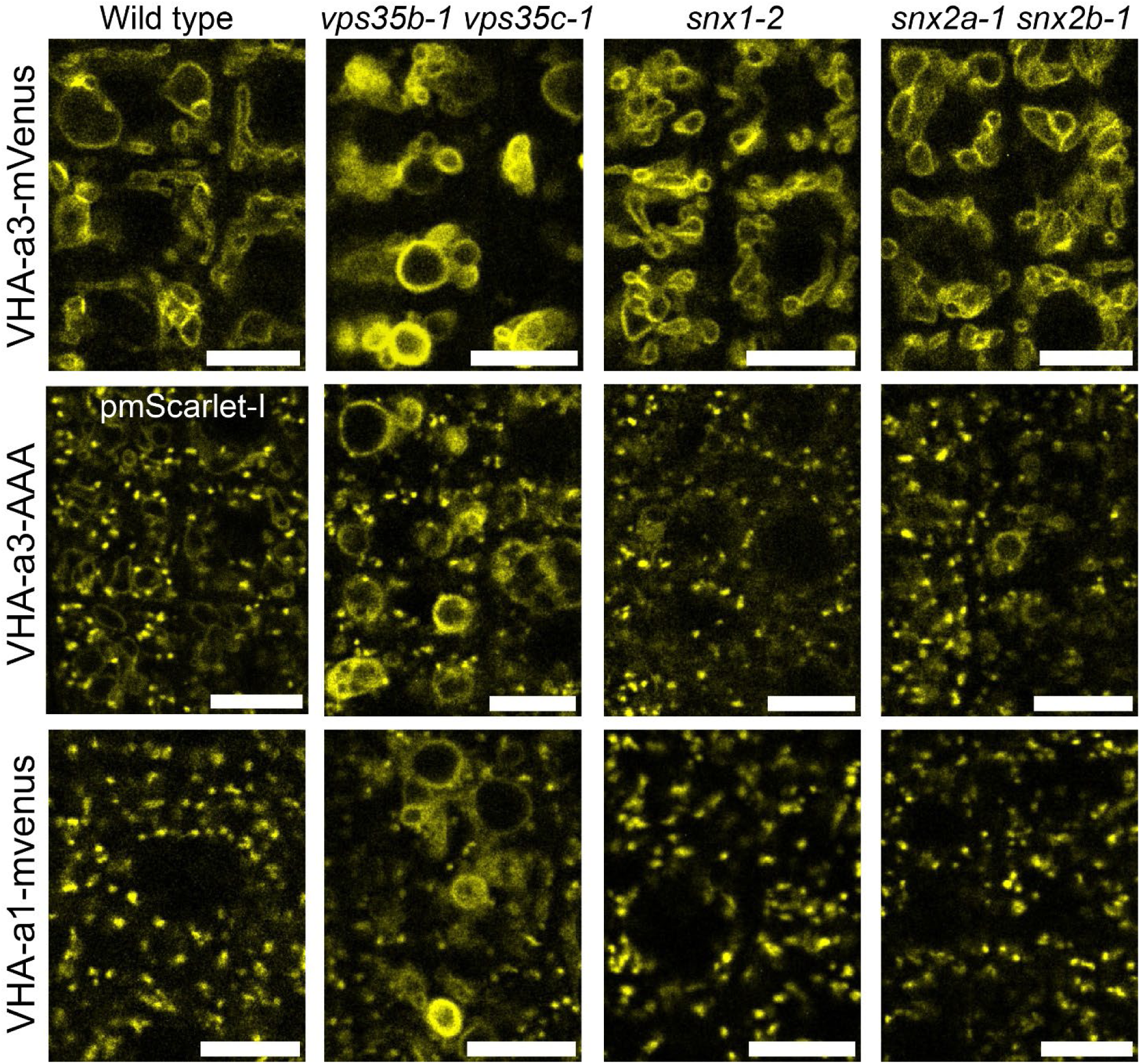
Localisation of VHA-a3, VHA-a3AAA and VHA-a1 in retromer T-DNA mutants. Confocal microscopy images showing the localization of VHA-a3-mVenus, VHA-a3-AAA-mVenus/pmScarlet-I, and VHA-a1-mVenus in roots of *vps35b-1 vps35c-1(Yamazaki et al., 2008) snx1-2* (Jaillais *et al*., 2006), and *snx2a-1 snx2b-1* (Pourcher *et al*., 2010) mutants. VHA-a3-mVenus localization remains unaffected in all three mutant backgrounds. In contrast, tonoplast localization of VHA-a3-AAA-mVenus is reduced in *snx1-2* and *snx2a-1 snx2b-1*, but remains unaffected in *vps35b-1 vps35c-1*. VHA-a1-mVenus is partially redistributed to the tonoplast in *vps35b-1 vps35c-1*. Scale bars, 10 µm.

**Supplemental Figure 22.**
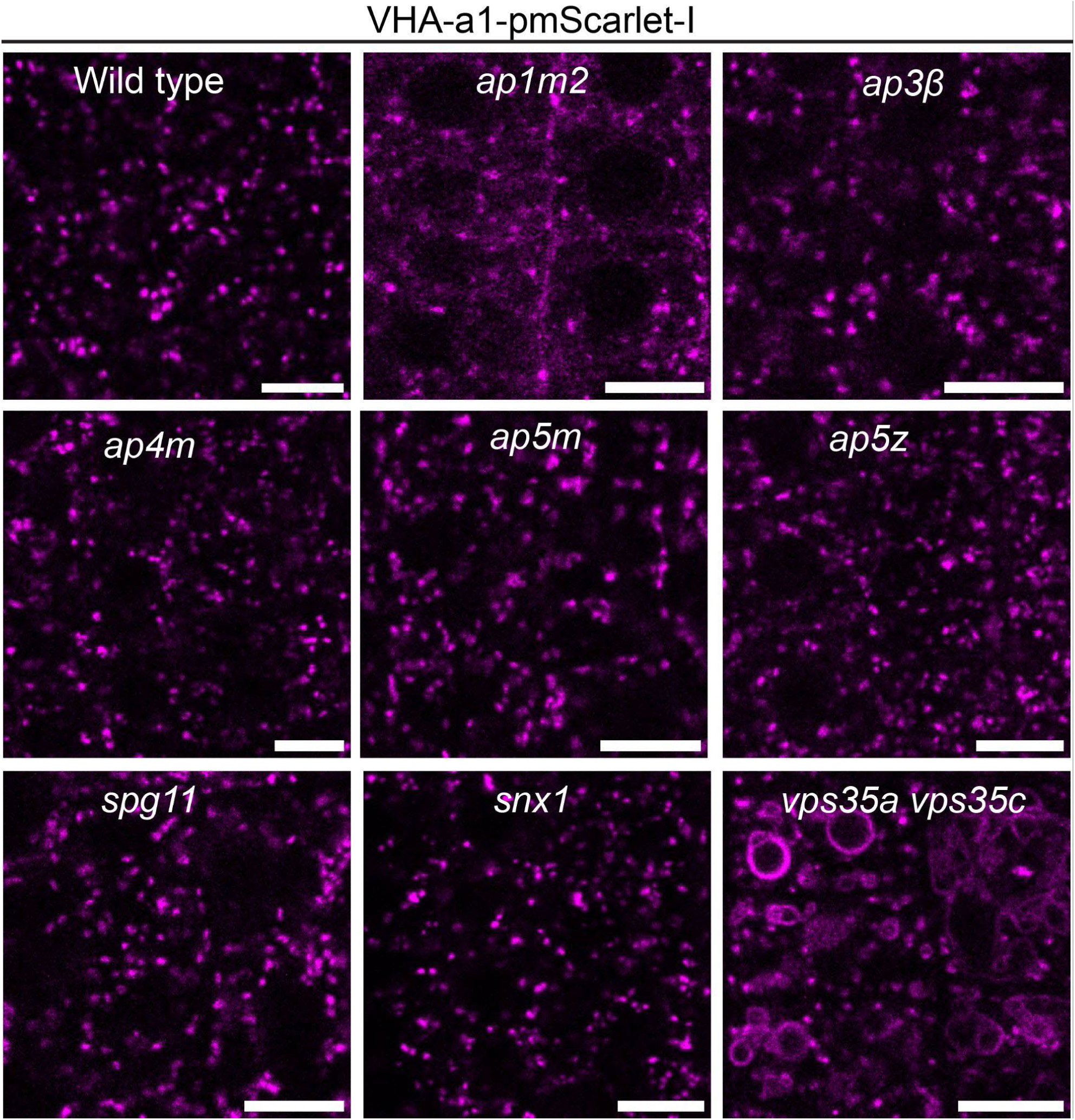
VHA-a1 localization in adaptor protein complex and retromer mutants. Confocal microscopy images showing the subcellular localization of VHA-a1-pmScarlet-I in wild type, *ap1m2*, *ap3β (T-DNA)*, *ap4m*, *ap5m*, *ap5z*, *spg11*, *snx1*, and *vps35a vps35c* mutant backgrounds. VHA-a1-pmScarlet-I localization at the TGN/EE is unchanged in all the analysed mutants except for *vps35a vps35c*. VHA-a1-pmScarlet-I is partially redistributed to the tonoplast in the *vps35a vps35c* double mutant. Scale bars, 10 µm.

**Supplemental Figure 23.**
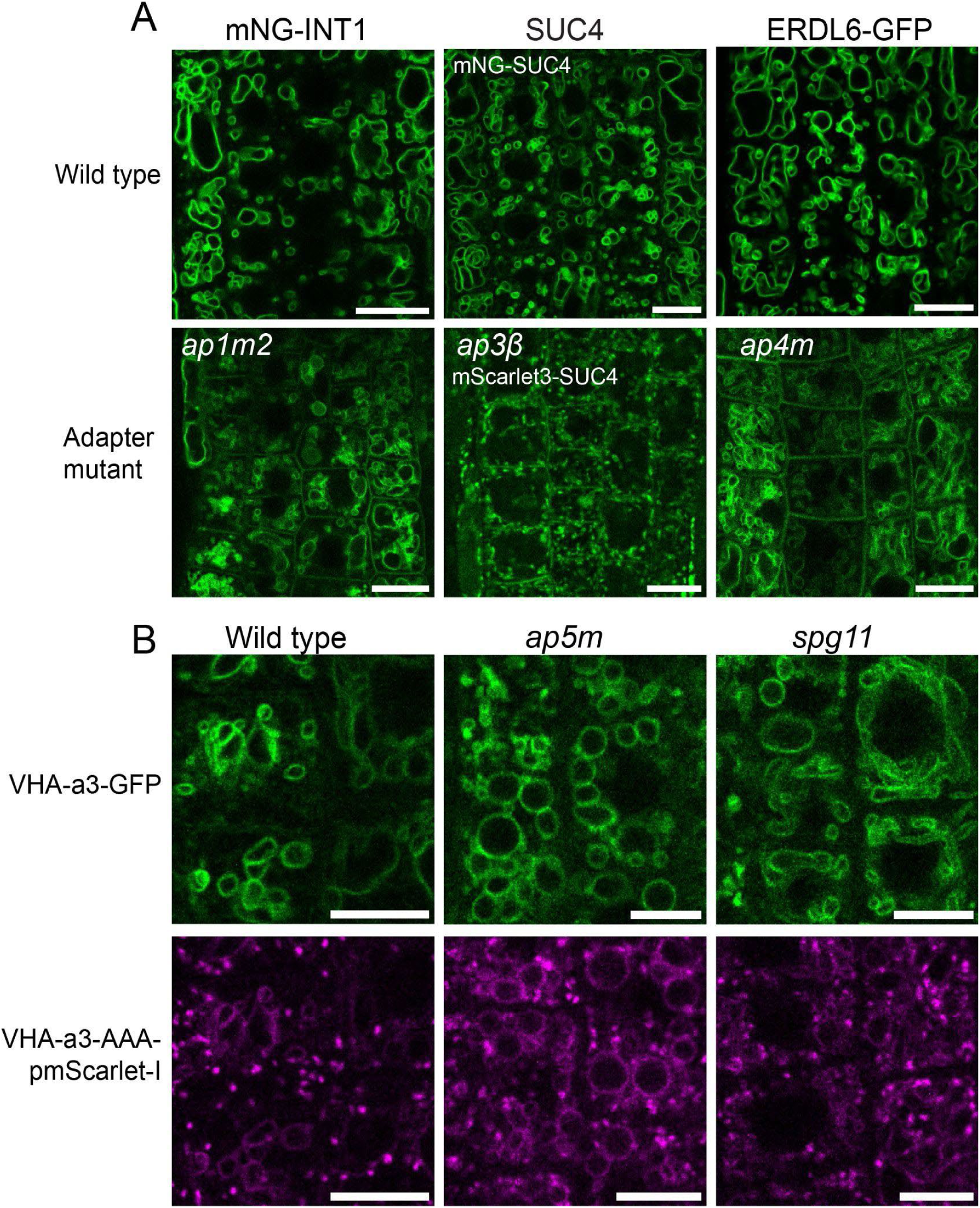
Differential effects of adaptor protein complex mutations on tonoplast protein localization. (**A**) Subcellular localization of the tonoplast proteins mNeonGreen-INT1 (mNG-INT1), mNeonGreen-SUC4 (mNG-SUC4), and ERDL6-GFP in wild type *Arabidopsis thaliana* and the adaptor protein complex mutants *ap1m2*, *ap3β*, and *ap4m*, respectively. (**B**) The localization of VHA-a3-GFP and VHA-a3-AAA-pmScarlet-I in *ap5m* and *spg11* Crispr mutant backgrounds is not different from wild type. Scale bars, 10 µm.

**Supplemental Figure 24.**
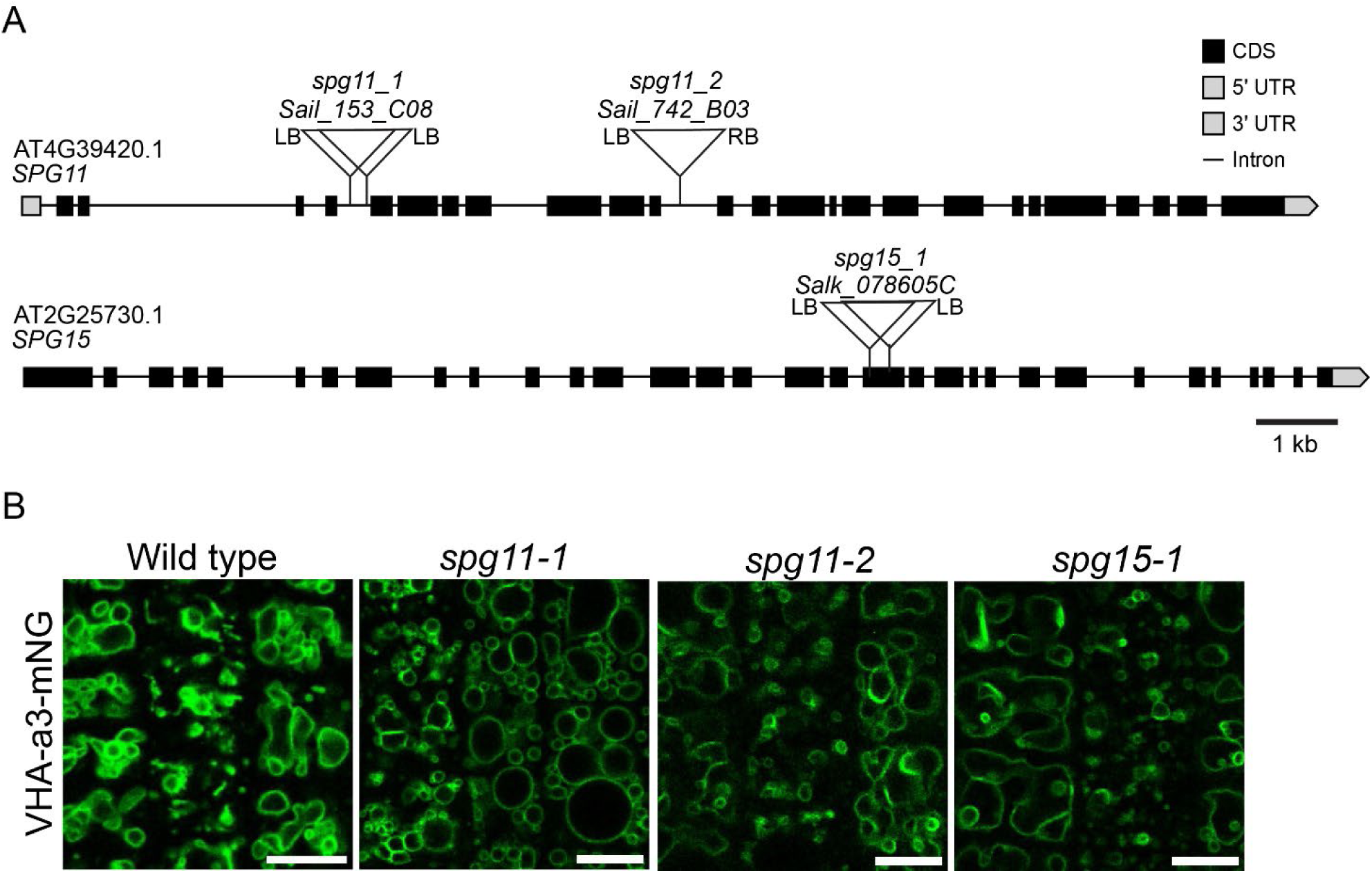
VHA-a3 localization in *spg11* and *spg15* T-DNA mutants. (**A**) Schematic representation of the *SPG11* (AT4G39420) and *SPG15* (AT2G25730) gene structures showing the positions of T-DNA insertions in *spg11-1* (SAIL_153_C08), *spg11-2* (SAIL_742_B03), and *spg15-1* (SALK_078605C). Black boxes indicate coding sequences (CDS), grey boxes indicate untranslated regions (UTRs), and lines represent introns. The estimated positions and orientations of T-DNA left (LB) and right (RB) borders are indicated. Scale bar, 1 kb. (**B**) Confocal microscopy images showing the subcellular localization of VHA-a3-mNeonGreen (VHA-a3-mNG) in wild type, *spg11-1*, *spg11-2*, and *spg15-1* backgrounds. Scale bars, 10 µm.

